# Intracellular *Yersinia* relocate Psa fimbriae to the vacuolar membrane, promoting vacuole enlargement and T3SS activity

**DOI:** 10.64898/2026.12.08.772142

**Authors:** Josue Barquero-Chavarria, Julien Madej, Nassim Mahtal, Orane Pion-Piola, Cyril Savin, Minh-Son Phan, Gaël Moneron, Alexandre Giraud-Gatineau, Sara Abbaci, Keith Egger, Pierre Lê-Bury, Phuong-Y Mai, Mohamad Harastani, Julien Gaillard, Marc Lecuit, Allon Weiner, Jean-Yves Tinevez, Jost Enninga, Nathalie Aulner, Anne Derbise, Javier Pizarro-Cerda

**Affiliations:** Institut Pasteur, Université Paris Cité, Yersinia Research Unit, Paris, France; Institut Pasteur, Université Paris Cité, Photonic BioImaging Unit (UtechS PBI), Paris, France; Institut Pasteur, Université Paris Cité, Yersinia National Reference Laboratory, Paris, France; Institut Pasteur, Université Paris Cité, WHO Collaborating Research and Reference Centre for Plague FRA-146, Paris, France; Institut Pasteur, Université Paris Cité, Image Analysis Hub, Paris, France; Institut Pasteur, Université Paris Cité, CNRS UMR3571, Signaling and Dynamics of Receptors Unit, Paris, France; Institut Pasteur, Université Paris Cité, CNRS UMR3691, Dynamics of Host-Pathogen Interactions Unit, Paris, France; Université Paris-Saclay, INSERM, CEA, Immune Diseases, Microbiology and Innovative Therapies (IDMIT/UMRS1184), Fontenay-aux-Roses & Le Kremlin-Bicêtre, France; Institut Pasteur, Université Paris Cité, INSERM U1306, CNRS UMR6047, Biology and Genetics of Bacterial Cell Wall, Paris, France; Institut Pasteur, Université Paris Cité, INSERM U1117, Biology of Infection Unit, Paris, France; Sorbonne Université, CNRS, Inserm, Centre d’immunologie et des maladies infectieuses, Paris, France

**Keywords:** *Yersinia*, bacteria-containing vacuole, pH 6 antigen (Psa), fimbria, endosomal trafficking, type III secretion system

## Abstract

Pathogenic *Yersinia* species establish an intracellular stage in epithelial and phagocytic cells, persisting within enlarged compartments known as *Yersinia*-containing vacuoles (YCVs). Although the surface molecule invasin is known to mediate bacterial entry, no bacterial factor has been linked to YCV biogenesis. Combining advanced microscopy and image analysis, we screened a *Y. pseudotuberculosis* mutant library for YCV-defective phenotypes in U2OS cells and identified the fimbria known as the pH 6 antigen (Psa) as the bacterial factor driving vacuole enlargement. Psa accumulates at the YCV membrane and promotes endosomal fusion with the YCV. Importantly, our results further support that Psa contributes to host cell death and bacterial release by creating a YCV compartment optimal for T3SS activity. Psa and its homolog Myf are conserved across five *Yersinia* species, which all produce the fimbriae in their YCVs. Our results link, for the first time, a bacterial fimbria to vacuole biogenesis and propose a potentially conserved mechanism across the genus.

## INTRODUCTION

The *Yersinia* genus (Enterobacterales order, *Yersiniaceae* family) comprises a total of 28 species, with three of them acting as human pathogens of public health concern [1]. *Y. pestis* stands out as the causative agent of the vector-borne disease plague responsible for three pandemics in human history [2], while *Y. pseudotuberculosis* and *Y. enterocolitica* are the cause of enteric yersiniosis, the fourth most common food-borne zoonosis in Europe in 2023 [3]. Convergent evolution and acquisition of homologous pathogenic determinants (including the *Yersinia* virulence plasmid or pYV) have characterized the evolution between the distantly related *Y. pseudotuberculosis* and *Y. enterocolitica*; on the other hand, both gene acquisition and gene loss played a major role in the recent emergence of *Y. pestis* from its ancestor *Y. pseudotuberculosis* [4].

Infection by pathogenic *Yersinia* relies on an arsenal of virulence factors both chromosome- and plasmid-encoded, including a type III secretion system (T3SS) [5], a variety of adhesins (such as the invasin, Psa, Ail, YadA, Caf, and Pla) [6], and a high-pathogenicity island mediating iron uptake [7]. The Ysc T3SS is conserved in the three pathogens and is encoded in the pYV (also known as pCD1 in *Y. pestis*); it is considered the main virulence factor since it delivers effectors to host cells to block phagocytosis, evade immune responses, and induce cell death [8]. Upon infection, *Yersinia* have been found to replicate as aggregates of extracellular bacteria within necrotic lesions or abscesses [9]; hence, they have been traditionally considered mainly extracellular pathogens.

Nevertheless, it has been shown *in vitro* that pathogenic *Yersinia* can survive in macrophages upon phagocytosis [10] and that the two enteropathogens can also trigger their internalization into epithelial cells through a zipper mechanism mediated by the invasin (encoded by the gene *inv*) and host β1-integrins [11,12]. Once internalized, *Yersinia* spp. replicate and persist in large compartments known as *Yersinia*-containing vacuoles (YCVs), putatively through the subversion of autophagy [13]. Prior studies have focused on the structure and host proteins recruited to the YCVs of *Y. pestis* [10,14–19], *Y. pseudotuberculosis* [20–23], and *Y. enterocolitica* [24,25] in epithelial and phagocytic cells. Some of the identifyed YCV host markers include the lysosomal associated membrane protein 1 (LAMP-1), the microtubule-associated protein light chain 3 system (LC3), several Rab GTPases, and vesicle associated membrane proteins (VAMPs), as previously reviewed [13]. However, nothing is known about the bacterial factors controlling YCV biogenesis, and it is also uknown whether these structures play a role *in vivo*.

In general, obligate or facultative intracellular bacteria have been evolving efficient strategies to establish an intracellular niche suitable for replication and survival. Once in a vacuole, bacteria can induce vacuolar maturation arrest, cytoskeleton remodeling, destruction of the vacuolar membrane to access the cytoplasm, or even membrane remodeling of the bacteria-containing vacuole [26]. Secretion systems are commonly used to trigger the bacterial internalization step (type III for *Shigella* and *Salmonella*) [27] and/or to modify the nature of the vacuolar compartment (type III for *Salmonella*, *Chlamydia*, *Simkania*; type IV for *Legionella*, *Brucella*, *Anaplasma*, *Coxiella*, and *Ehrlichia*; and type VII for *Mycobacteria*) [28]. In the case of *Yersinia*, the intracellular stage appears to be T3SS-independent for both entry and vacuole establishment [13]. The vacuolar niche has been proposed to be crucial at the early infection stages, to promote immune evasion and host colonization before the establishment of the extracellular stage [9], but the basis for this hypothesis remains to be proven.

Here, we characterized molecular mechanisms involved in the intracellular stage of *Yersinia* by using *Y. pseudotuberculosis* IP32953 clinical strain as a model [29]. We focused our work on *Y. pseudotuberculosis* since this species causes a clinical disease similar to *Y. enterocolitica* while being genetically close to *Y. pestis* (75% of the genes encoded in *Y. pseudotuberculosis* share ≥97% identity to their homologues in *Y. pestis*) [29]. We therefore implemented an integrative microscopy approach to study the dynamics and structure of the YCV and performed a high-throughput mutant library screen to identify bacterial factors involved in YCV biogenesis and maintenance. We identified the Psa fimbria (also known as the pH 6 antigen) as the bacterial factor responsible for vacuole enlargement. Psa fimbriae accumulate at the YCV membrane and modify its properties, impacting T3SS activity at the intracellular level, promoting host cell death followed by bacterial egress. Psa is also conserved among four *Yersinia* species (*Y. pseudotuberculosis, Y. pestis, Y. similis*, and *Y. wautersii*), and its homolog Myf can be found in *Y. enterocolitica*. All these species invade cells and establish a YCV where their fimbriae are detected, suggesting a potential role of the intracellular stage during *Yersinia* evolution. In conclusion, we report for the first time a bacterial fimbria mediating the intracellular niche of a pathogen.

## RESULTS

### YCVs are dynamic enlarged compartments that can be detected *in vitro* and *in vivo*

Previous studies have shown that *Y. pseudotuberculosis* establishes a vacuolar niche in HeLa cells and macrophages [20,21]. To gain further insight into YCV formation, we selected U2OS cells (human osteosarcoma) as our model system given their large cytosol facilitating dynamic and high-throughput imaging. Cell infection is usually coupled with the addition of aminoglycosides (gentamicin or streptomycin) to the cell culture medium to selectively eliminate extracellular bacteria, based on the assumption that their low membrane permeability prevents them from reaching intracellular compartments [30], yet this assumption is rarely tested directly and could change between cell types. We therefore exposed U2OS cells to gentamicin-containing medium (25 µg/mL) and measured intracellular gentamicin concentrations by mass spectrometry over a 24 h time course. Intracellular gentamicin remained low throughout the tested time points (0.027, 0.037, 0.019, and 0.030 µg/mL after 1, 3, 7, and 24 h of incubation respectively, with a limit of detection of 0.0026 µg/mL) and two logs below the minimal inhibitory concentration for our *Y. pseudotuberculosis* strain (2–3 µg/mL determined based on E-test and 4 µg/mL based on broth dilution test). We also assessed the concentration of intracellular gentamicin in murine bone marrow-derived macrophages (BMDM) exposed to 10 μg/mL of gentamicin (lower concentration given their phagocytic capacity), and the quantified intracellular concentrations (0.024 and 0.038 µg/mL after 3 and 24 h of incubation, respectively) were also two logs below the minimal inhibitory concentration of our strain. Thus, subsequent experiments were performed using 25 µg/mL of gentamicin for U2OS and 10 µg/mL for BMDM.

We captured the dynamics of YCV formation in U2OS cells using label-free Nanolive holotomography. Internalized bacteria were visible as early as image acquisition started (1.5 h post-infection, p.i.), as well as the enlargement of the YCV over time (Figure 1.A). To quantify the properties of these compartments over time, we manually annotated a subset of movies and used them to train a vacuole segmentation model based on StarDist (Figure S1.A). The model achieved an F1 score of 0.93, allowing us to employ it for YCV detection in independent experiments. We determined that the YCV area increased over time, starting from 3.59 ± 1.44 µm² at 1.5 h and reaching 34.85 ± 17.41 µm² by 21.5 h p.i. (Figure 1.B). The proportion of small YCVs (<4 µm²) decreased over time, consistent with the observed enlargement (Figure S1.B). Only a small fraction remained non-enlarged at the end of the movie (1.69% at 21.5 h p.i.) while still harboring fluorescent bacteria, suggesting that a subpopulation of bacteria remains viable without triggering enlargement (Figure S1.C). Bacterial counts per YCV increased over time, from 1.63 ± 0.59 (1.5 h p.i.) to 7.76 ± 3.42 (21.5 h p.i.) (Figure 1.C). An exponential fit of the bacterial counts indicated a growth rate of 0.08 h^-1^, corresponding to a doubling time of 8.48 h.

**Figure 1.**
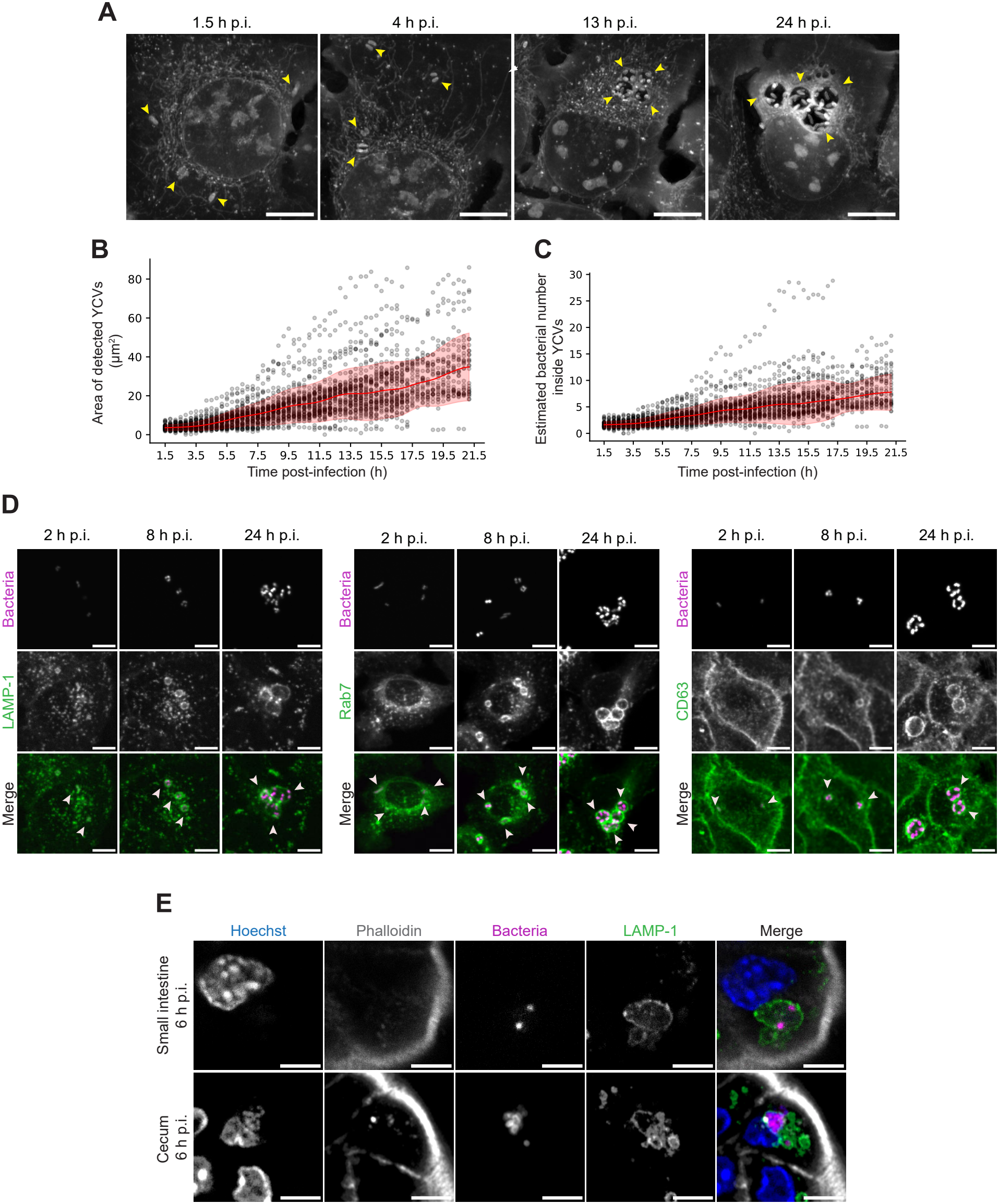
YCVs are dynamic compartments that enlarge and support bacterial replication. (A) Representative Nanolive time-lapse images of *Y. pseudotuberculosis* WT infecting U2OS cells. Internalized bacteria are indicated by an arrow. Scale bar: 10 µm. (B) Area of YCV over time. Values were calculated for all the YCVs detected by the trained segmentation model on 38 cell tracks from two independent experiments. Individual YCVs are represented as gray dots. The red line indicates the median ± standard deviation (SD). (C) Estimation of bacterial number inside YCVs over time. Values were calculated for all the YCVs detected by the trained segmentation model on 38 cell tracks from two independent experiments. Individual YCVs are represented as gray dots. The red line indicates the median ± SD. (D) Representative images of WT-infected HeLa cells expressing LAMP-1, Rab7, and CD63-GFP for marker recruitment to the YCV at different time points. Brightness and contrast were adjusted independently for each marker for visualization. Scale bar: 10 µm. (E) Representative images of immunostained histology sections of small intestine and cecum from C57BL/6J mice at 6 h p.i. showing the occurrence of YCVs *in vivo*. Scale bar: 5 µm.

Although YCVs in the same cell were observed near each other, no fusion events between YCVs or fission events of individual YVCs were detected under these experimental conditions. To further explore YCVs biogenesis, we coinfected U2OS with *Y. pseudotuberculosis* engineered to express different fluorescent proteins and found that most vacuoles contained either RFP or GFP bacteria (49.08% and 47.42%, respectively), while only 3.5% of the YCVs contained both fluorescent bacteria (Figure S1.D and S1.E), indicating that fusion, if it occurs, is negligible. Furthermore, this mixed YCV phenotype could alternatively result from co-internalization of both RFP and GFP bacteria.

Previous studies have shown that the early endosomal marker Rab5 is required for *Yersinia* internalization and prevacuole membrane fission, and that it is detectable on YCVs in the first 20 min of infection, but it declines after 1 h p.i. [22]. We therefore asked whether YCVs subsequently acquire late-endosomal identity, as LAMP-1 has previously been shown to decorate the YCV [21,23]. Infection of HeLa cells expressing GFP-tagged LAMP-1, Rab7, or CD63 showed that, at the earliest timepoint analyzed (1 h p.i.), the majority of YCVs were already positive for LAMP-1, Rab7, and CD63 (92.4%, 87.3%, and 89.5%, respectively) (Figure 1.D). All three markers persisted at YCVs for the remainder of the infection, indicating that YCVs rapidly acquire and retain a late endosomal identity.

We next asked whether YCVs could be detected *in vivo* by infecting C57BL/6J mice with *Y. pseudotuberculosis* using a bread-feeding model and performing histological analysis of the small intestine and cecum [31,32], where bacteria were shown to localize. We successfully detected all bacteria within LAMP-1-positive compartments in cells from both analyzed tissues 6 h p.i. (Figure 1.E). These compartments are morphologically similar to the YCVs observed *in vitro*, supporting that YCVs naturally occur during *Yersinia* infection, prompting us to investigate the molecular mechanisms underlying YCV formation.

### A transposon mutant library screen identifies the Psa fimbria as a factor required for YCV enlargement

To identify bacterial factors required for YCV formation, we generated a Himar*1* transposon mutant library in *Y. pseudotuberculosis* and screened it for its ability to infect U2OS cells and induce LAMP-1-positive YCVs 24 h p.i. (Figure S2.A). We used a custom CellPose-based image analysis model (Figure S2.B) and the robust strictly standardized mean difference (rSSMD) for statistics. After filtering based on quality control and cell density, 3163 mutants were further analyzed. Transposon insertion sites could be confidently mapped for 2968 of these mutants, with 765 harboring the transposon in intergenic regions, 2 in RNA-coding regions, and the remaining 2201 mutated in coding sequences (CDS), covering a total of 33.89% of CDS in the bacterial genome (1343 CDS in the chromosome, 40 CDS in the pYV, and 12 CDS in the pYptb32953) (Figure S2.C). To identify mutants impaired for vacuole biogenesis, hits were defined based on two parameters: a percentage of infection similar to that of the WT strain (±4.71 rSSMD) and a number of YCVs per cell similar to those of non-infected cells (≤ 3 rSSMD) (Figure 2.A). Twelve candidates were identified and tested for confirmatory analysis by calibrating multiplicity of infection (MOI) in at least three independent experiments (Figure 2.B). Among the twelve mutants, seven had a phenotype distinct from the WT, with intracellular bacteria enclosed in LAMP-1-positive compartments, but without the enlarged YCV morphology (Figure S2.D), suggesting their mutation was linked to YCV biogenesis. For five mutants, the transposon insertion site corresponded to the *psa* operon, within the *psaA* gene (13B8, chromosomal location 1589197) and its upstream region (31H5, 1588816), the upstream region of *psaE* (21D4, 1587143), and the *psaC* gene (36F7, 1590828, and 25G11, 1591286) (Figure 2.C). For the remaining two, the transposon was located within the *dsbA* gene (34C3, 22361) and the *ptsI* gene (38C8, 3210218).

**Figure 2.**
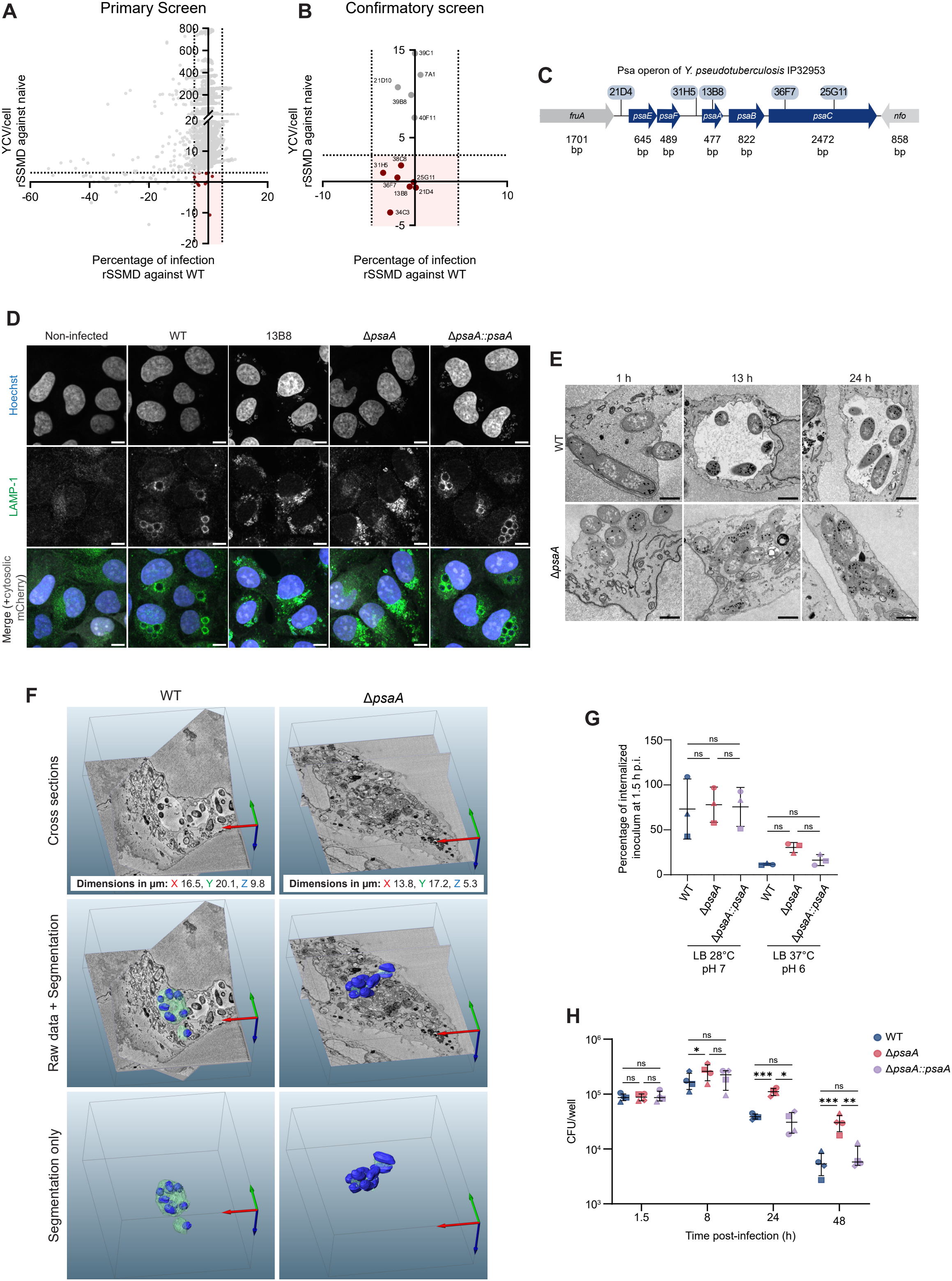
A mutant library screen identifies Psa as a crucial protein mediating YCV enlargement independent of bacterial entry or survival. (A) Primary mutant library screen of 3163 mutants to identify mutants impaired in vacuole formation based on having a similar percentage of infection to the WT (rSSMD ≤ |4.71|, dotted lines on the x-axis) and a similar number of YCV/cell to naïve cells (rSSMD ≤ 3, dotted line on the y-axis). A total of 12 candidates were identified within these thresholds (red square). The y-axis was separated into two segments, from −20 to 20 and from 20 to 800 for better visualization. (B) Confirmatory screen of the 12 mutant candidates identified during the primary screen. Plotted values correspond to the median rSSMD obtained for at least three biological replicates. Out of the 12 candidates, 7 were validated based on the defined thresholds in (A) (dotted lines, mutants highlighted as red dots and included in the red square). (C) Schematic representation of the Psa operon, indicating the transposon insertion site for 5 of the 7 validated hits. (D) Representative images of U2OS cells for non-infected cells, or infected with WT, 13B8 (one of the validated transposon-mutated candidates), Δ*psaA*, and the complemented Δ*psaA::psaA* strain at 24 h p.i. Brightness and contrast were adjusted identically across all images within the panel. Scale bar: 10 µm. (E) Representative transmission electron microscopy (TEM) images of U2OS cells infected with the WT or the Δ*psaA* at different time points, showing YCV morphology. Image data were linearly contrast-adjusted and converted to 8-bit for figure presentation. Scale bar: 1 µm. (F) SBF-SEM of the WT and Δ*psaA* mutant YCV at 13 h p.i. Cross-sections from within the volume are presented, as well as manual segmentation of bacteria (blue) and YCV lumen (mint green). The resolution of both datasets presented is 7, 7, 40 nm, corresponding to X, Y, Z. (G) Percentage of internalized inoculum at 1.5 h p.i. in U2OS cells after preculturing the bacteria under standard conditions (28°C, pH 7) or conditions inducing Psa production (37°C, pH 6). Values are shown as mean ± SD of three independent experiments. For each preculture condition, a one-way repeated-measures ANOVA was performed, matched by independent experiment, followed by Tukey’s multiple comparisons test between strains. (H) Quantification of intracellular bacteria in U2OS at 1.5, 8, 24, and 48 h p.i. after preculturing the inoculum under standard conditions (28°C, pH 7). Values represent the mean ± SD of four independent experiments. For each time point, data were log-transformed before being analyzed by two-way ANOVA matched by experiment (time point effect, p=0.0007; strain effect, p=0.0007; interaction, p=0.0040), followed by Tukey’s multiple comparisons test. For pannels with statistical comparisons: ns: p > 0.05; *: p ≤ 0.05; **: p ≤ 0.01; ***: p ≤ 0.001; ****: p ≤ 0.0001.

Given that five of the seven hits were localized in the *psa* locus, a five-gene operon encoding the pH 6 antigen (Psa) fimbria, we further explored the role of Psa in vacuole formation. This operon encodes two transcriptional regulators (PsaE and PsaF), the major fimbrial subunit PsaA, the chaperone PsaB, and the usher protein PsaC. The Psa fimbria is formed of several subunits of PsaA, and it was first identified in *Y. pestis* as a factor that is expressed when bacteria are exposed to 35-41°C and pH between 5.0-6.7 [33,34]. To exclude transposon-induced polar effects, we generated a Δ*psaA* deletion mutant and a complemented strain in which *psaA* was reintroduced into the chromosome via the mini-Tn*7*. The Δ*psaA* mutant reproduced the transposon mutant phenotype, and complementation restored WT YCV morphology (Figure 2.D and Figure S2.E). In addition, *dsbA* (periplasmic thiol: disulfide oxidoreductase) has been previously linked to fimbriae assembly in other bacteria since it catalyzes disulfide bond formation necessary for protein folding [35,36]. Out of the proteins encoded in the *psa* locus, the UniProt database [37] predicted through sequence analysis the presence of a disulfide bond in PsaB between positions 128 and 163. We confirmed that 13B8, 21D4, 31H5, and 34C3 evidenced an impairment in PsaA production when cultured in LB pH 6 at 37 °C overnight (Figure S2.F). Notably, the mutants harboring the transposon in *psaC* (25G11 and 36F7) were still capable of producing PsaA *in vitro* while evidencing the same phenotype in cells. These results suggest that the microscopy phenotype could be linked to a defect in Psa synthesis, but also in its assembly.

To confirm that the Δ*psaA* was contained in a vacuole, we performed transmission electron microscopy (TEM) analysis of infected U2OS cells at different time points (Figure 2.E). Both WT and Δ*psaA* bacteria were enclosed within a membrane-bound vacuole 1h p.i. Over time, WT YCVs expanded, whereas Δ*psaA* vacuoles remained small and in tight contact with the bacteria. Serial block-face scanning electron microscopy (SBF-SEM) allowed us to explore the three-dimensional shape of the YCV 13 h p.i., confirming that WT YCVs were spacious and spherical, whereas for the Δ*psaA* mutant, YCVs were smaller and tightly surrounded the bacteria (Figure 2.F).

To determine whether our observations could be linked to an entry defect, we performed gentamicin-protection assays. When the bacterial inoculum was pre-grown under standard conditions (LB, pH 7, 28°C, used in the screen), the WT and Δ*psaA* strains were internalized with the same efficiency at 1.5 h p.i. (Figure 2.G). However, when bacteria were pre-grown under conditions permissive to fimbria expression (LB, pH 6, 37°C), entry dropped for both strains and a slight reduction was observed in internalization of the WT compared to the Δ*psaA* mutant, but this difference was not statistically significant. We next explored bacterial intracellular survival by performing gentamicin-protection assays at later time points and using as inoculum bacteria cultured at pH 7 and 28 °C as the inoculum. Bacterial quantification surprisingly revealed that the amount of intracellular WT was significantly lower than the Δ*psaA* mutant at 8, 24, and 48 h p.i. (p=0.0215, 0.0001, and 0.0003, respectively), and the WT phenotype was restored by chromosomal complementation of *psaA* in the mutant strain (Figure 2.H). Altogether, these observations confirmed that the Δ*psaA* mutant persists in a non-enlarged compartment without having an impairment in entry or survival. This prompted us to further dissect the role of Psa at the intracellular level, especially since Psa has been shown to be a virulence factor for *Y. pestis* in a mouse model of infection [38–40].

### Psa is highly expressed upon bacterial internalization and localizes to the YCV membrane

To better understand the function of Psa, we first monitored *psaA* promoter activation in U2OS cells using the WT strain harboring the *lux* operon under the control of the *psaA* promoter as well as reference constructs (the *lux* operon without promoter as a negative control and under the constitutive *rplN* promoter as a positive control). Although bioluminescence of the *psaA* promoter reporter strain was close to background at the beginning of infection, as soon as 1.5 h p.i. the signal exceeded the positive control and continued to increase over time, reaching 7.743 ± 0.188 times the expression of the *rplN* constitutive promoter at 24 h p.i. (Figure 3.A). Enumeration of intracellular bacteria 24 h p.i. indicated no differences between the three constructs, validating that the bioluminescent signal was not influenced by the number of bacteria (Figure 3.B).

**Figure 3.**
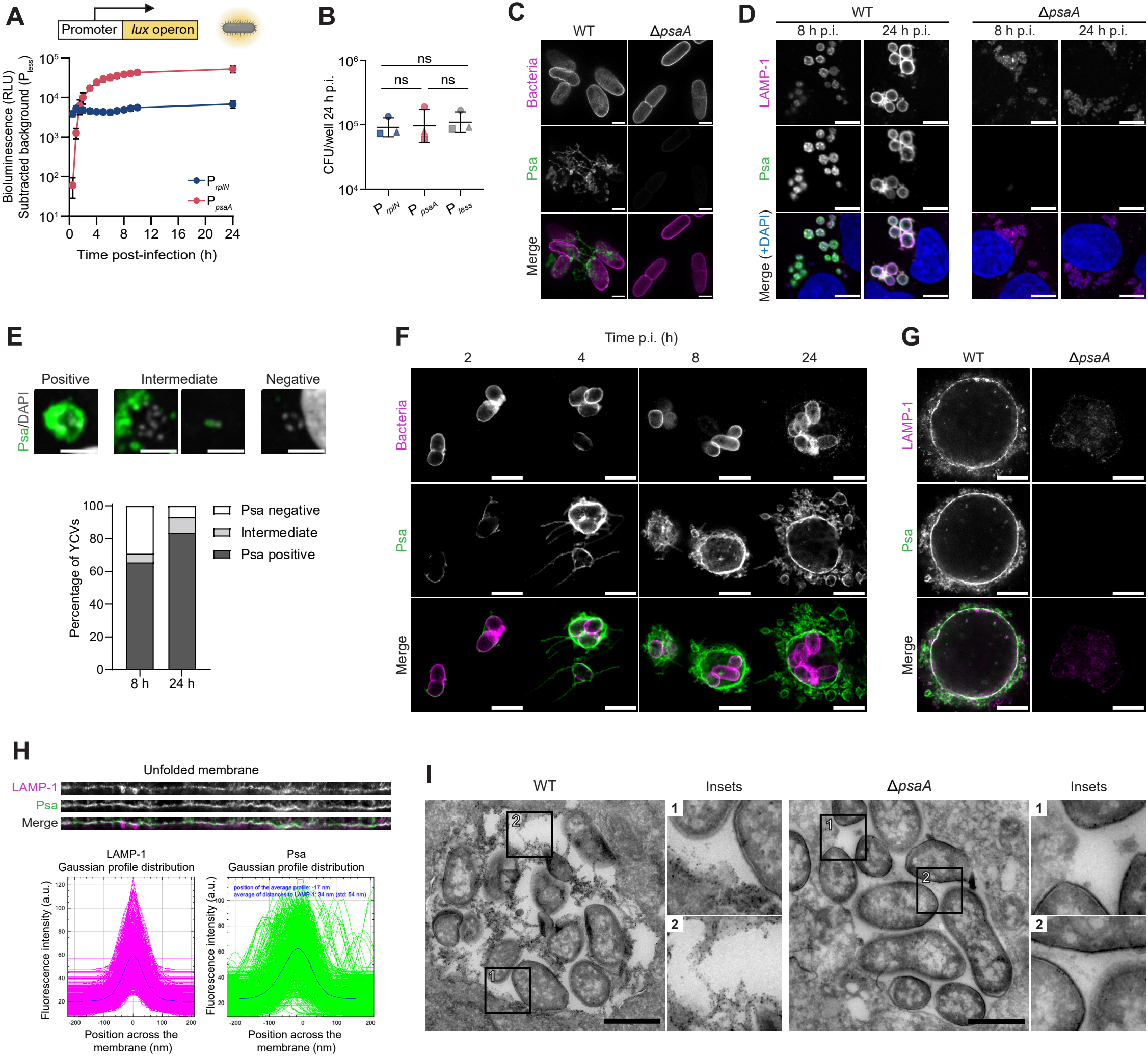
Psa is highly expressed upon bacterial internalization and localizes to the YCV membrane. (A) Bioluminescence from the *psaA* promoter compared with the constitutive *rplN* promoter during infection of U2OS cells. Background from a promoter-less construct (P*less*) was subtracted from the measurements. Values correspond to the mean ± SD of three independent experiments. (B) Intracellular bacterial load at 24 h p.i. for the three reporter strains, confirming that the bioluminescence signal was not influenced by the number of intracellular bacteria. Mean ± SD of three independent experiments. Statistical test corresponds to one-way repeated-measures ANOVA matched by independent experiment followed by Tukey’s multiple comparisons test between strains (ns: p > 0.05). (C) Representative STED images of Psa at the surface of WT and Δ*psaA* bacteria after 5 h of culture in LB pH 6 at 37 °C. Scale bar: 1 µm. (D) Representative spinning-disk confocal images of U2OS cells infected with WT or Δ*psaA* at 8 and 24 h p.i. Brightness and contrast were adjusted identically across all images within the panel. Scale bar: 10 µm. (E) Proportion of Psa-positive YCVs over time. Top: representative examples of the three scoring categories (chosen images are at 24 h p.i.). YCVs were scored as positive when Psa decorated the vacuolar membrane; as intermediate when Psa was detected but not clearly YCV-associated, either because the signal was adjacent to the vacuole without decorating it (left) or because it was of low intensity (right); and as negative when no Psa signal was detected. Scale bars: 5 µm. Bottom: Psa-positive YCVs, 65.7 ± 10.9 % at 8 h and 83.7 ± 2.7 % at 24 h; intermediate, 5.3 ± 3.0 % and 9.5 ± 2.3 %; negative, 29.0 ± 9.2 % and 6.8 ± 3.5 % (mean ± SD, n = 3 independent experiments per timepoint; unpaired t-test with Welch’s correction on positive YCVs, p = 0.095). (F) Representative STED images of infected U2OS cells at 2, 4, 8, and 24 h p.i., showing Psa and bacterial signal in the YCV. Images were normalized for excitation power and total dwell time before display. Scale bar: 2 µm. (G) Representative STED images of WT and Δ*psaA* YCVs at 24 h p.i., showing Psa and LAMP-1 signal at the YCV. Images were normalized for excitation power and total dwell time before display. Scale bar: 2 µm. (H) Distribution of Psa relative to LAMP-1 at the YCV membrane of the WT vacuole shown in (G). Top: straightened (“unfolded”) membrane segment showing the raw signal for LAMP-1, Psa and the merge. Bottom: Gaussian fits of the fluorescence intensity profiles measured across the membrane for LAMP-1 (left) and Psa (right); individual profiles in color, average profile in blue. Profiles were aligned on the LAMP-1 fits. Negative positions correspond to the cytosolic side of the membrane and positive positions to the vacuolar lumen. For this single representative vacuole, the peak of the average Psa profile is offset by 17 nm from LAMP-1 towards the cytosolic side, and the mean absolute distance between individual Psa and LAMP-1 peaks is 34 ± 54 nm. (I) Representative immunogold labelling of Psa on infected U2OS cells at 24 h p.i. Boxed regions (1, 2) are shown enlarged to the right of each panel. Scale bar: 1 µm.

We subsequently imaged Psa both in planktonic bacteria and in infected cells using fluorescence microscopy. After culturing *Y. pseudotuberculosis* in LB at pH 6 and 37 °C for 5 h, we imaged Psa at the bacterial surface using stimulated emission depletion microscopy (STED) (Figure 3.C). We observed Psa-positive filaments that extend from the surface of WT bacteria, while no signal was observed for the Δ*psaA* mutant. In infected cells, 65.7 ± 10.9 % and 83.7 ± 2.7 % of YCVs were positive for Psa at 8 and 24 h p.i., respectively, as shown by spinning-disk microscopy (Figure 3.D and 3.E). Notably, the Psa signal was detected in proximity to the YCV membrane. To further explore this observation at a higher resolution, we performed STED on cells at 2, 4, 8, and 24 h p.i. (Figure 3.F). Psa was detected in the YCV 2 h p.i., confirming that these fimbriae are expressed intracellularly. As time progressed, the Psa signal accumulated at the YCV membrane as well as in vesicles and tubule-like structures emanating from the YCV.

Psa co-localized with LAMP-1 at the YCV membrane in WT-infected cells 24 h p.i., while no signal was detected in Δ*psaA*-infected cells (Figure 3.G). To precisely define Psa localization relative to the vacuolar membrane, straightened membrane segments were analyzed by fitting Gaussian profiles across the membrane in both channels (Figure 3.H). LAMP-1 profiles were narrow and consistently centered, whereas Psa profiles were broader and more variable along the membrane. The average Psa profile was offset by 17 nm from LAMP-1 towards the cytosolic side, while the mean absolute distance between individual Psa and LAMP-1 peaks was 34 ± 54 nm. The difference between these two values indicates that Psa peaks are distributed on either side of LAMP-1 rather than being uniformly displaced. Since the epitope of the LAMP-1 antibody lies in the luminal domain of the protein, these results suggest that a fraction of Psa is associated with the vacuolar membrane. To confirm our observations, we performed immunogold labelling of Psa in cells infected for 24 h (Figure 3.I). In WT-infected cells, gold particles were detected over filamentous material occupying the vacuolar lumen and along the vacuolar membrane. No comparable labelling was detected in Δ*psaA*-infected cells. Psa was also detected in YCVs in the small intestine of mice, demonstrating that this phenotype also occurs upon *in vivo* infection (Figure S3.A). Together, these observations confirm that Psa is present within the YCV *in vitro* and *in vivo* and is associated with the vacuolar membrane.

To test whether the fimbria had to be assembled at the bacterial surface to interact with the YCV and induce its enlargement, we generated a point mutant for *psaA* (W113A), since this mutation was reported to impair Psa polymerization [41]. We confirmed that this mutant could produce similar Psa levels as the WT by western blot (Figure S3.B), but that it exhibited clumps of Psa instead of filaments at the bacterial surface when cultured under inducing conditions (LB pH 6, 37 °C) (Figure S3.C). In the case of infected cells, this mutant did not enlarge the YCV (Figure S3.D) and displayed a Psa signal inside the YCV but not at the vacuolar membrane (Figure S3.E and S3.F), indicating that Psa polymerization is required for its association with the vacuolar membrane and for its enlargement. Together, our results support that internalized bacteria trigger Psa expression early upon entry, assemble the fimbria at their surface, leading to Psa translocation towards the vacuolar membrane, which in turn drives YCV enlargement.

### Psa promotes the fusion of endosomal compartments to the YCV

We then investigated how PsaA impacted host compartment identities, their morphologies and the fusogenic capacity of YCVs with endosomal compartments. Comparing WT and Δ*psaA* YCVs no clear differences were observed in the recruitment of LAMP-1, Rab7, or CD63 to the YCV, indicating that both strains persist within a late endosomal-like compartment (Figure S4.A). Through ultrastructural inspection of the WT YCV, we observed the presence of host compartments in proximity to the WT YCV and vesicular material within the YCV lumen 13 h p.i. (Figure S4.B). CryoEM tomograms evidenced the presence of multivesicular bodies in direct contact with the YCV membrane 8 h p.i. (Figure 4.A). These observations prompted us to further investigate whether the fusion of endosomal compartments could differ between WT and Δ*psaA* YCVs.

**Figure 4.**
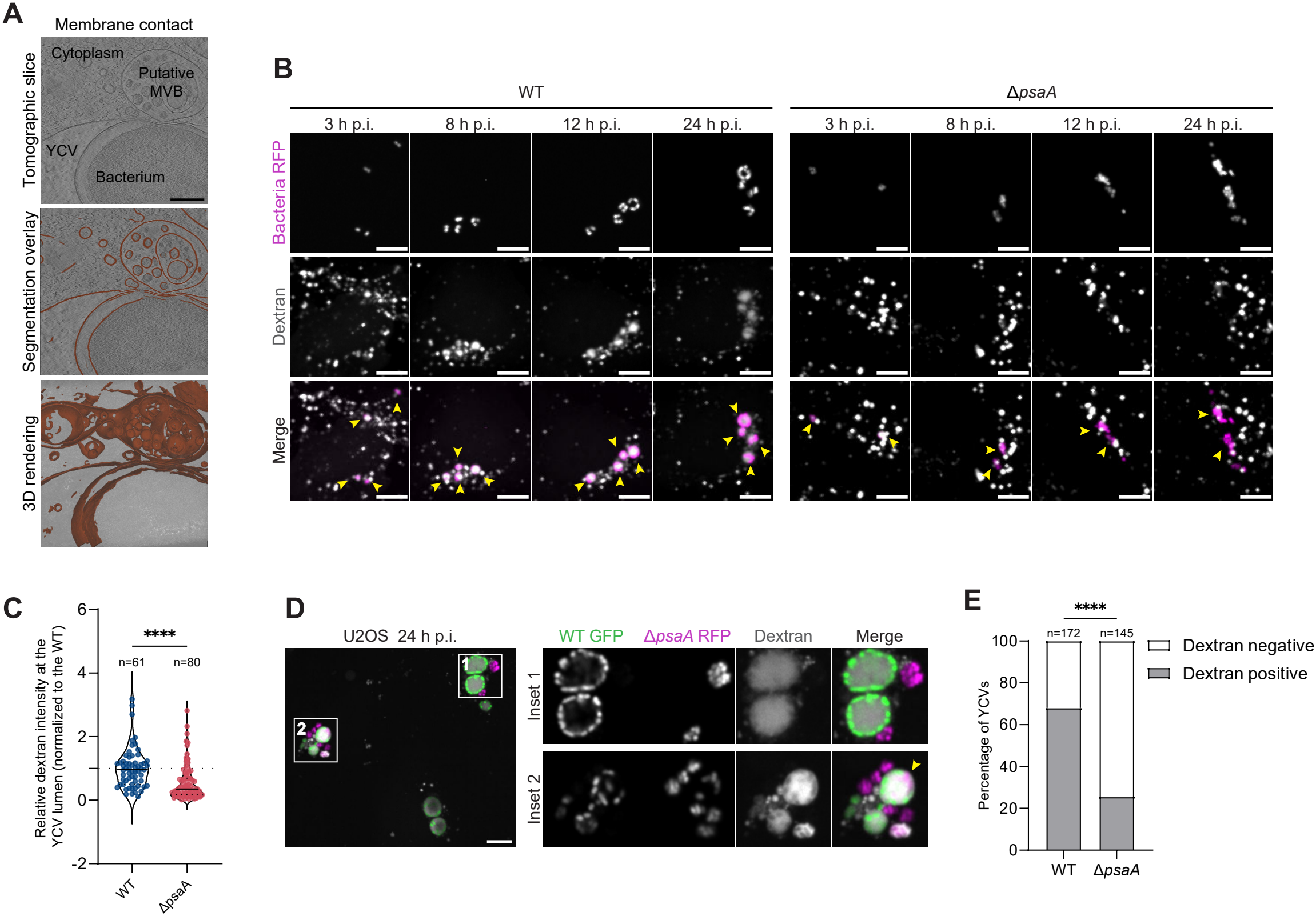
Psa promotes the fusion of endosomal compartments to the YCV. (A) Representative tomographic slice, segmentation overlay, and 3D rendering from cryo-electron tomography (cryo-ET) of U2OS cells infected with the WT strain at 8 h p.i. Images show a membrane contact between a putative multivesicular body (MVB) and the YCV. Scale bar: 200 nm; applies to all panels. (B) Representative images of dextran assay (Alexa Fluor 488-conjugated) delivered to the WT and Δ*psaA* mutant YCVs at 3, 8, 12, and 24 h p.i. of U2OS cells. YCVs are highlighted with a yellow arrow. Scale bar: 10 µm. (C) Measurement of mean dextran intensity (488_nm_) inside a designated region of interest (drawn around the bacteria to cover the YCV) relative to the WT. Each point represents one vacuole from one experiment (n= number of analyzed YCVs), with the violin showing the distribution and the horizontal lines showing the median and quartiles. Statistics correspond to a two-tailed Mann-Whitney test (U = 1199, ****: p < 0.0001). (D) Representative images of dextran Blue Cascade delivery to YCVs in U2OS co-infected with the WT and Δ*psaA* strains at 24 h p.i. Scale bar: 10 µm. (E) Percentage of dextran-positive (grey) and dextran-negative (white) YCVs at 24 h p.i. for U2OS cells co-infected with the WT and the Δ*psaA* strains. Data corresponds to one experiment (n=number of analyzed YCVs). Vacuoles containing both WT and Δ*psaA* were excluded from the percentage analysis. Statistical analysis was performed by a Two-sided Fisher’s exact test (****: p < 0.0001).

To this end, we incubated U2OS cells with Alexa Fluor 488-conjugated 10,000 MW dextran overnight to label endosomal compartments before infection and monitored dextran accumulation within the YCV over time (Figure 4.B). WT YCVs were already dextran-positive at the beginning of the acquisition (3 h p.i.) and continued to accumulate dextran-positive material over time, with endosomal compartments frequently observed in close apposition to the vacuole membrane. In contrast, Δ*psaA* YCVs showed occasional contact with dextran-positive compartments, reminiscent of the transient “kiss-and-run” contacts described during endosomal maturation. Quantification of dextran intensity within the YCV 24 h p.i. confirmed a significant reduction in Δ*psaA* vacuoles compared to WT (Figure 4.C), indicating that WT YCVs are more fusogenic with surrounding endosomal compartments. To determine whether the delivery of endosomes was specifically directed toward the YCV, we used dextran Blue Cascade and co-infected cells with fluorescently labeled WT (GFP) and Δ*psaA* (RFP) (Figure 4.D). The proportion of dextran-positive YCVs was different between the WT (68.02%) and the Δ*psaA* mutant (25.52%) (Figure 4.E). When both strains coinfected a single cell, dextran accumulated preferentially within WT vacuoles (Figure 4.D, inset 1). In addition, when a YCV contained both WT and Δ*psaA*, the vacuole was enlarged and positive for dextran (Fig 4.D, inset 2). Altogether, these results support that Psa promotes the delivery of endosomal compartments to the YCV.

### Psa induces an inflammatory host transcriptional response associated with bacterial release and host cell death

To explore the host cellular response to Psa-dependent YCV remodeling, we performed RNA-sequencing of U2OS cells infected with WT or Δ*psaA* at 8 and 24 h p.i. Although 8 h p.i. revealed no differences between the two bacterial strains (Figure S5.A), after 24 h. WT-infected cells showed 31 upregulated genes (|log_2_FC|>1 and adjusted *p*<0.05) in comparison to the mutant strain, with the majority of them associated with the inflammatory response, including TRAF1, TNFAIP3, and CXCL8 (Figure 5.A, Data S1). Pathway enrichment analysis confirmed this signature (Figure 5.B), showing WT-infected cells enriched in immune responses such as the tumor necrosis factor (TNF), interleukin-1, cytokine stimuli, I-kappaB kinase/NF-kappaB, among others. In contrast, Δ*psaA*-infected cells showed relative enrichment of pathways associated with ADP metabolism and actin filament bundles. Together, this pattern suggested a pronounced inflammatory and stress-associated signature specific to WT-infected cells.

**Figure 5.**
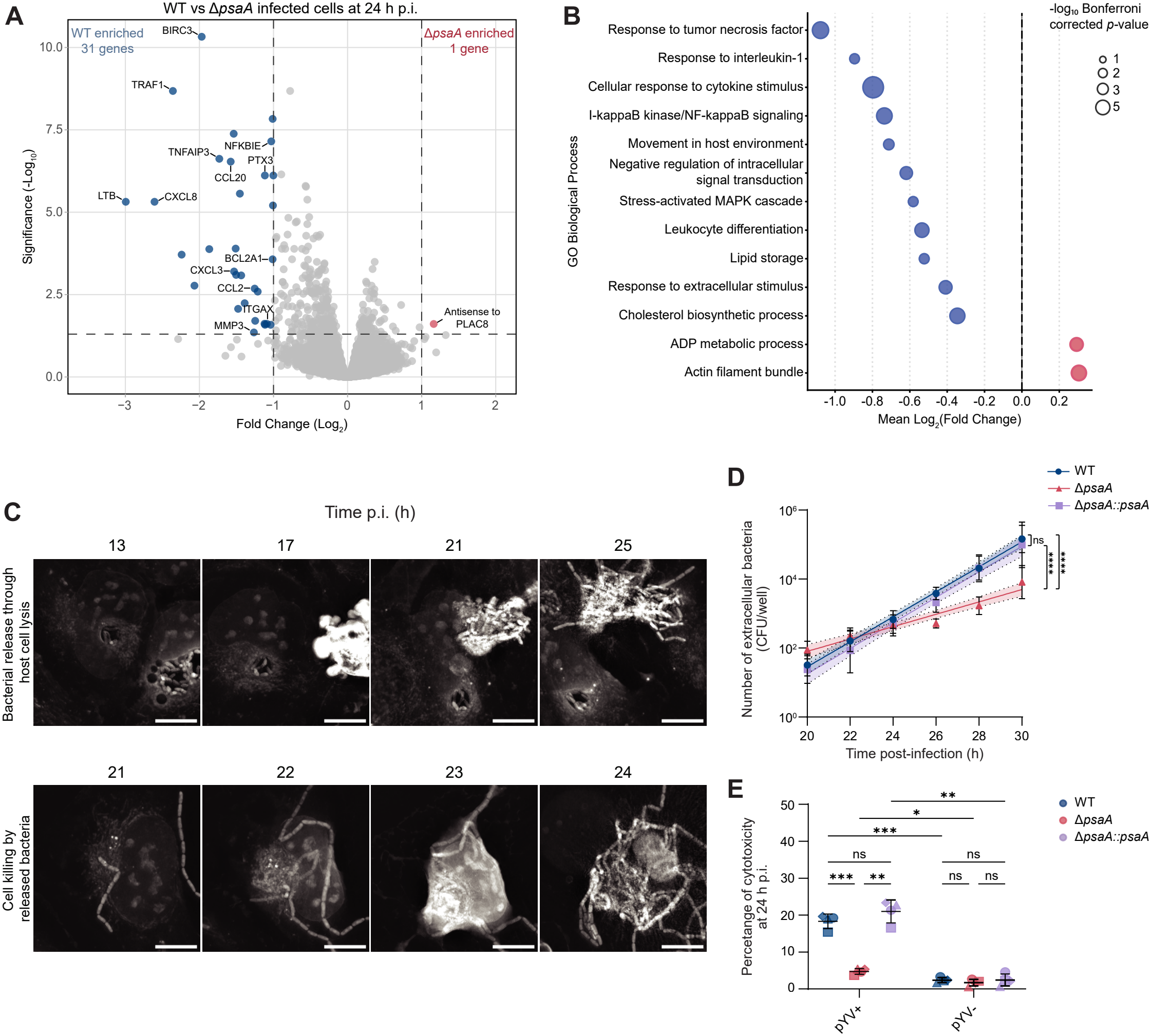
Psa induces an inflammatory host transcriptional response associated with bacterial release and host cell death. (A) Volcano plot of differentially expressed genes in WT versus Δ*psaA*-infected U2OS cells at 24 h p.i. (RNA-seq, n = 4 biological replicates). Genes with |log_2_FC|>1 and adjusted *p*<0.05 are colored. Genes related to the inflammatory response are labeled. (B) Gene ontology analysis of up- and down-regulated pathways in WT versus Δ*psaA*-infected U2OS cells at 24 h p.i. The y-axis shows enriched GO biological process pathway and the x-axis values are the mean Log_2_FC of the DEGs in each enriched pathway. Up- and down-regulated pathways are represented in blue and red, respectively. Circle size is proportional to the Bonferroni-corrected *p*-value, with larger circle indicating lower *p*-value. (C) Representative Nanolive time-lapse images of the WT after removing gentamicin at 4 h p.i., depicting sequential YCV filling, host cell lysis, and release of bacterial chains into the culture medium. Released bacteria subsequently target host cells in the well and trigger their death from the outside. Brightness and contrast were adjusted identically across all images within each panel for proper visualization and comparison. Scale bar 10 µm. (D) Number of extracellular bacteria in the culture supernatant from 20 to 30 h p.i., for WT, Δ*psaA*, and Δ*psaA*::*psaA.* Symbols represent the mean ± SD of five biological replicates at each timepoint; lines show the linear regression fit to log-transformed data, flanked by 95% confidence bands. Strain-specific accumulation rates (slopes) were compared by linear regression (F = 32.31, p < 0.0001), followed by one-way ANOVA on the fitted slopes with Tukey’s multiple comparisons test. (E) LDH-based cytotoxicity assay at 24 h p.i. for WT, Δ*psaA*, and Δ*psaA*::*psaA* strains, with or without the pYV plasmid. Plotted values represent mean ± SD of four biological replicates. Data were analyzed by two-way ANOVA matched by experiment (pYV effect, p=0.0018; strain effect, p=0.0009; interaction, p=0.0002), followed by Tukey’s multiple comparisons test. For all comparisons, ns: p > 0.05; *: p ≤ 0.05; **: p ≤ 0.01; ***: p ≤ 0.001; **** p: ≤ 0.0001.

Considering that *Y. pseudotuberculosis* is not an obligate intracellular pathogen, we wondered whether, at late time points, bacteria were being released into the medium through the induction of host cell death, a process that could explain the inflammatory response and also the reduction in intracellular WT bacteria over time previously observed in the gentamicin protection assay (Figure 2.H), since released bacteria would be killed by gentamicin present in the medium. To test this, we first explored this phenomenon through Nanolive imaging after removing gentamicin from the medium at 4 h p.i. (Figure 5.C). By doing this, we directly visualized bacterial release from infected U2OS cells at late time points (around 20 h) and captured the sequential process by which a bacteria-packed YCV precedes host cell lysis, releasing bacteria into the culture medium. These released bacteria were able to replicate at the extracellular level and to attach to and kill neighboring U2OS cells from the outside. We wondered if this extracellular killing could be driven by the Ysc T3SS. After repeating the experiment with a WT pYV-negative strain, this strain was still released and could replicate at the extracellular level, but no cell killing was triggered from the extracellular bacteria despite bacterial-host cell contact (Figure S5.B).

To evaluate if Psa could influence bacterial release, we infected cells with the WT and Δ*psaA*, removed gentamicin at 20 h p.i., and quantified extracellular bacteria in the supernatant over time. Through a linear regression analysis, we confirmed that the number of extracellular bacteria over time (a result of release, replication, and cell killing) was significantly lower with the Δ*psaA* mutant compared to the WT and complemented strains (Figure 5.D). Since Nanolive imaging supported that bacterial release correlated with host cell death, we measured lactate dehydrogenase (LDH) release from infected cells cultured in gentamicin-containing medium (Figure 5.E). At 24 h p.i., the LDH-derived cytotoxicity index was significantly higher for WT-infected cells than for Δ*psaA-*infected ones, and *psaA* complementation restored the WT phenotype. Infection with pYV-cured derivatives of all strains reduced LDH levels to those of uninfected controls (7.91 ± 5.52 %, based on the four experiments performed), demonstrating that both intracellular and extracellular cytotoxicity are T3SS-dependent.

Collectively, these data showed that Psa-mediated YCV enlargement induces a stress response in the host cell linked to bacterial release and host cell death, dependent on a functional T3SS, placing Psa and the YCV in an interplay with the Ysc T3SS.

### YCV membrane properties potentially limit T3SS injection in the Δ*psaA*

To further explore the relationship between the T3SS and Psa, we tested the secretion efficiency of the WT and Δ*psaA* strains *in vitro*, at the extracellular level, and at the intracellular level, using the previously described YopE-TEM construct [41]. We also constructed a Δ*yscF* as a negative control for this assay, since it lacks the needle required for translocation. When grown in LB-MOX (low-calcium medium to induce the T3SS), no significant differences in secretion were detected among strains using the nitrocefin assay (a chromogenic cephalosporin cleaved by YopE-TEM, shifting from yellow to red) (Figure S6.A).

Since the T3SS has been mainly described to act at the extracellular level, we induced expression of the T3SS and Psa and then added bacteria to U2OS cells pretreated with cytochalasin D (an actin inhibitor that prevents bacterial internalization) to measure T3SS activity from the extracellular bacteria (Figure S6.B). Based on the CCF4 signal (a Förster resonance energy transfer probe cleaved by YopE-TEM, shifting from green to blue), we found no differences in injection between the WT and Δ*psaA* strains regardless of testing different pre-incubation conditions of the inoculum.

We next tested secretion at the intracellular level by infecting U2OS cells in the presence of gentamicin and measuring the CCF4 signal at 24 h p.i. (Figure 6.A). Under these conditions, cells infected with the WT strain displayed a higher blue/green intensity ratio than cells infected with Δ*psaA*, and this phenotype was rescued by complementation (Figure 6.B). Given that differences in YopE translocation were detected only at the intracellular level, we hypothesized that this defect is consistent with an indirect effect mediated by vacuolar conditions, rather than a direct interaction between Psa and the T3SS.

**Figure 6.**
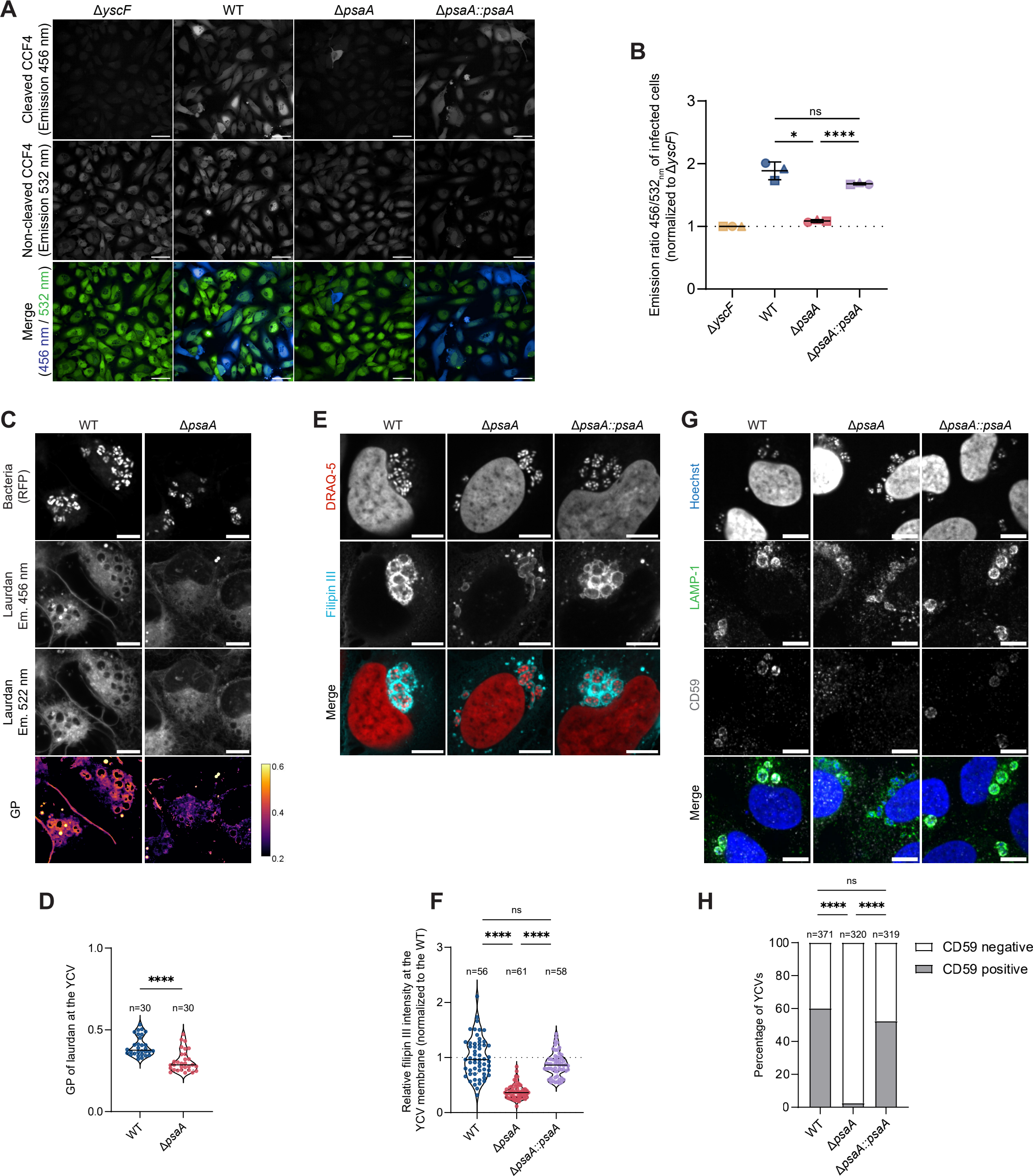
YCV membrane properties potentially limit the efficiency of T3SS translocation in the Δ*psaA*. (A) Representative images of CCF4-AM staining of infected U2OS at 24 h p.i. in the presence of gentamicin. When CCF4-AM is cleaved, fluorescent emission shifts from 532_nm_ to 456_nm_. Scale bar 50 µm. (B) Quantification of the CCF4 456/532_nm_ cytoplasmic ratio of infected cells normalized by the Δ*yscF* negative control. Values correspond to the mean ± SD of three independent experiments (six replicates each). Data of WT, Δ*psaA*, and Δ*psaA*::*psaA* were analyzed by one-way repeated-measures ANOVA, matched by independent experiment, followed by Tukey’s multiple comparisons test between strains (C) Representative images of Laurdan-labeled infected cells with RFP bacteria at 24 h p.i., showing emission at 456_nm_, 522_nm_, and generalized polarization (GP) with its corresponding calibration bar. In a packed membrane, Laurdan emits fluorescence at 456_nm_, while in a loosely packed membrane, emission shifts towards 522_nm_. Within each row, both strains are displayed with the same intensity scale. Scale bar 10 µm. (D) Laurdan GP measured at the YCV membrane of the WT or the Δ*psaA* mutant at 24 h p.i. Each point represents one vacuole from one experiment (n= number of analyzed YCVs), with the violin showing the distribution and the horizontal lines showing the median and quartiles. Statistics correspond to a two-tailed Mann-Whitney test (U = 134, p < 0.0001). (E) Representative images of Filipin III (cholesterol)-labeled infected cells at 24 h p.i. DRAQ5 was included to label DNA. Scale bar: 10 µm. (F) Quantification of filipin III intensity at the YCV membrane, normalized to the mean of the WT, in cells infected with the WT, the Δ*psaA* mutant, or the complemented strain (Δ*psaA::psaA*) at 24 h p.i. Each point represents one vacuole from one experiment (n= number of analyzed YCVs), with the violin showing the distribution and the horizontal lines the median and quartiles. Statistics correspond to Welch’s ANOVA (W = 154.9, p < 0.0001) followed by Dunnett’s T3 multiple comparisons test. (G) Representative images of CD59-labeled infected cells at 24 h p.i. Scale bar: 10 µm. (H) Percentage of CD59-positive (grey) and CD59-negative (white) YCVs at 24 h p.i. for the WT, the Δ*psaA* mutant, and Δ*psaA*::*psaA*. Data correspond to one experiment (n=number of analyzed YCVs). Statistical analysis was performed by a chi-square test on the 3 × 2 contingency table (p < 0.0001), followed by pairwise Fisher’s exact tests with Bonferroni correction for multiple comparisons. For all statistical comparisons: ns: p > 0.05; *: p ≤ 0.05; **: p ≤ 0.01; ***: p ≤ 0.001; ****: p ≤ 0.0001).

Previous studies have described functional lipid rafts and lipid-ordered membranes as key supporters of T3SS translocon pore insertion and effector delivery into host cells [42]. Lipid rafts are transient membrane domains rich in cholesterol, saturated lipids, and glycosylphosphatidylinositol (GPI)-anchored proteins, characterized by high molecular order and tight packing [43,44]. The role of membrane lipids in *Y. pseudotuberculosis* infection remains an emerging area of investigation, where it has been shown that lipid raft homeostasis mediated by the GPI-linked protein CD59 is necessary for T3SS function [45]. We therefore investigated whether our phenotype could be related to YCV membrane properties.

Using the fluorescent lipophilic probe Laurdan, we found that the WT vacuole displayed a higher generalized polarization (GP) index than the Δ*psaA* vacuole, indicating that the YCV membrane is more ordered and less fluid when Psa is produced (Figure 6.C and 6.D). This was further supported by filipin III (Figure 6.E and 6.F) and CD59 labeling (Figure 6.G and 6.H), which confirmed significantly more cholesterol in the WT YCV membrane and a higher percentage of CD59-positive YCVs in the WT, respectively. Three independent approaches consistently indicate that WT YCV membranes have properties associated with lipid-ordered domains. Together, these results suggest that PsaA is involved in modifying YCV membrane properties required for efficient T3SS injection.

### Psa is conserved across *Yersinia* species and produced in their YCVs

Although our work has focused on *Y. pseudotuberculosis*, the Psa fimbria was first described in *Y. pestis*, and a homolog known as Myf (mucoid *Yersinia* factor) is found in *Y. enterocolitica*. We therefore assessed the distribution of the *psa* operon and its *myf* homolog across the genus. We performed a phylogenetic analysis of 374 isolates spanning 28 *Yersinia* species (Figure 7.A), focusing on the *psa* (*psaABCEF*) and *myf* (*myfABCEF*) operons. Because our results suggested that the Psa fimbria’s role is linked to the intracellular lifestyle, we also included the *inv* genes of *Y. pseudotuberculosis* (YPTB_RS09190) and *Y. enterocolitica* (YE_RS12815) in the analysis. Among the analyzed strains, the *psa* and *myf* loci were always located at the same chromosomal location: between the *fruA* and *nfo* genes. The *psa* locus was highly conserved (>99% identity) across all strains of *Y. pestis* and *Y. pseudotuberculosis* (with the exception of strain IP32801, in which *psaF* is absent), and was also present, at lower identity, in *Y. similis* and *Y. wautersii*. Notably, these species also encoded the YPTB_RS09190 *inv* gene, with the exception of *Y. pestis*, in which *inv* is a pseudogene inactivated by insertion sequences [46]. The full *myf* operon was present in all genotypes of *Y. enterocolitica* except the non-pathogenic ones, which retained only *myfE*, *myfF*, and *myfC* (genotype 1Aa) or lacked the operon entirely (genotype 1Ab). Some strains of the non-pathogenic *Y. proxima*, *Y. artesiana*, *Y. kristensenii*, and *Y. alsatica* carried an incomplete *myf* operon, consistently lacking the *myfA* fimbria subunit. The YE_RS12815 *inv* gene was detected in all *Y. enterocolitica* strains, as well as in *Y. fenwicki*, *Y. proxima*, and *Y. artesiana*.

**Figure 7.**
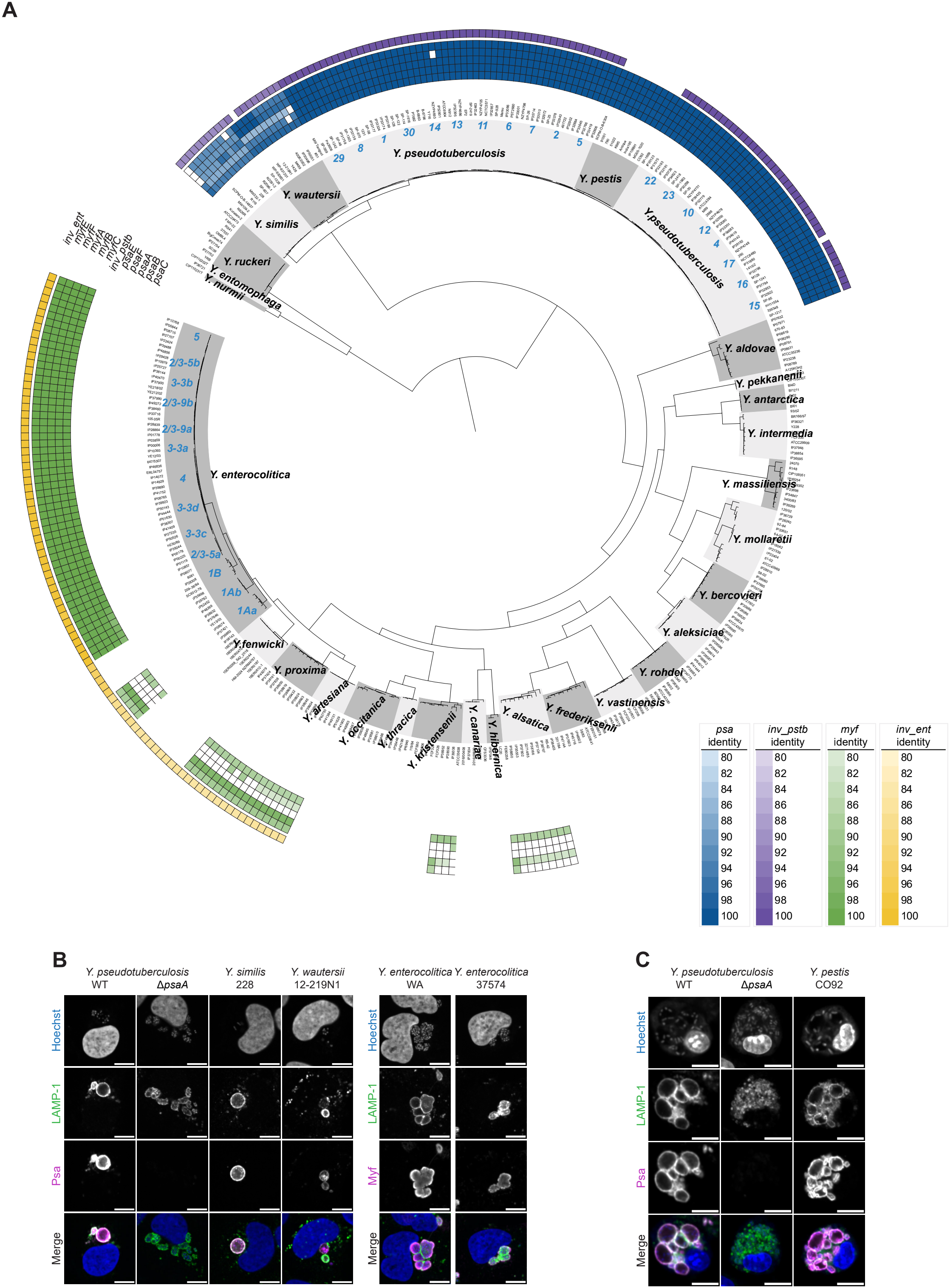
The Psa fimbria is conserved among *Yersinia* species and produced in their intracellular niche. (A) Conservation of the *psa* (*psaABCEF*) and *myf* (*myfABCEF*) operons across 374 isolates spanning 28 *Yersinia* species, as well as the *inv* genes of *Y. pseudotuberculosis* (YPTB_RS09190) and *Y. enterocolitica* (YE_RS12815). Color code: *psa* identity in blue, *inv* of *Y. pseudotuberculosis* in purple, *myf* in green, *inv* of *Y. enterocolitica* in yellow. White/empty squares indicate gene absence based on the employed thresholds (≥ 80% nucleotide identity and ≥80% coverage). (B) YCVs of *Y. pseudotuberculosis IP32953, Y. similis,* and *Y. wautersii* (stained for Psa) and *Y. enterocolitica* WA and 37574 (stained for Myf) in U2OS cells at 24 h p.i. MOI 10. Scale bar 10 µm. (C) YCVs of *Y. pseudotuberculosis* and *Y. pestis* in murine bone marrow-derived macrophages at 24 h p.i. MOI 10. Scale bar 10 µm. Brightness and contrast were adjusted per channel identically across all images within each panel for proper visualization and comparison.

By infecting mammalian cells, we confirmed that all fimbria-positive species were capable of establishing a spacious LAMP-1-positive YCV and that they expressed their fimbria in U2OS cells (*Y. pseudotuberculosis*, *Y. enterocolitica*, *Y. wautersii*, and *Y. similis*) (Figure 7.B) and in murine BMDM (*Y. pseudotuberculosis* and *Y. pestis*) (Figure 7.C) at 24 h p.i. The Δ*psaA* of *Y. pseudotuberculosis* also showed an impairment in vacuole enlargement in the tested BMDM. Altogether, our observations suggest that the Psa/Myf fimbria could have been conserved throughout evolution for a role in the intracellular lifestyle of *Yersinia*.

Our results also point to the independent acquisition of Psa and Myf and potential co-occurrence with the invasin gene. On one side of the tree, it seems like the last common ancestor positive for the *psa* operon and the YPTB_RS09190 *inv* gene gave rise to *Y. similis*, *Y. wautersii*, *Y. pseudotuberculosis*, and *Y. pestis*. On the other side, it is possible that a last common ancestor positive for the *myf* operon and the YE_RS12815 *inv* gene gave rise to *Y. enterocolitica*, *Y. fenwicki*, *Y. proxima*, and *Y. artesiana*. Non-pathogenic species and genotypes within this latter lineage appear to have lost the *myf* operon (*Y. fenwicki*) or to be in the process of losing it (*Y. proxima*, *Y. artesiana,* and *Y. enterocolitica* 1A). Nevertheless, *myfF* and *myfC* were also found in *Y. kristenseni.* and *Y. alsatica*, pointing to either multiple acquisition events of the fimbriae or the presence of the *myf* operon in an earlier ancestor followed by the loss of the operon in several species.

## DISCUSSION

In this work, we have explored the intracellular lifestyle of *Y. pseudotuberculosis*. By performing a high-throughput microscopy screen, we identified the Psa fimbria as the bacterial factor driving the biogenesis of spacious YCVs. We show that Psa associates with the YCV membrane and mediates the interaction of the YCV with endosomal vesicles and tubules, generating an environment that favors the activity of the T3SS at the intracellular level, which subsequently triggers host cell death and the release of bacteria with a functional T3SS (Figure 8). Furthermore, we show that Psa is conserved in the *Y. pseudotuberculosis* complex and that the homologous Myf is present in *Y. enterocolitica*, suggesting that the functionality of this fimbria could be conserved along the *Yersinia* genus since the protein can be detected inside YCVs of several species, including *Y. pseudotuberculosis*, *Y. pestis*, *Y. wautersii*, *Y. similis*, and *Y. enterocolitica*.

**Figure 8.**
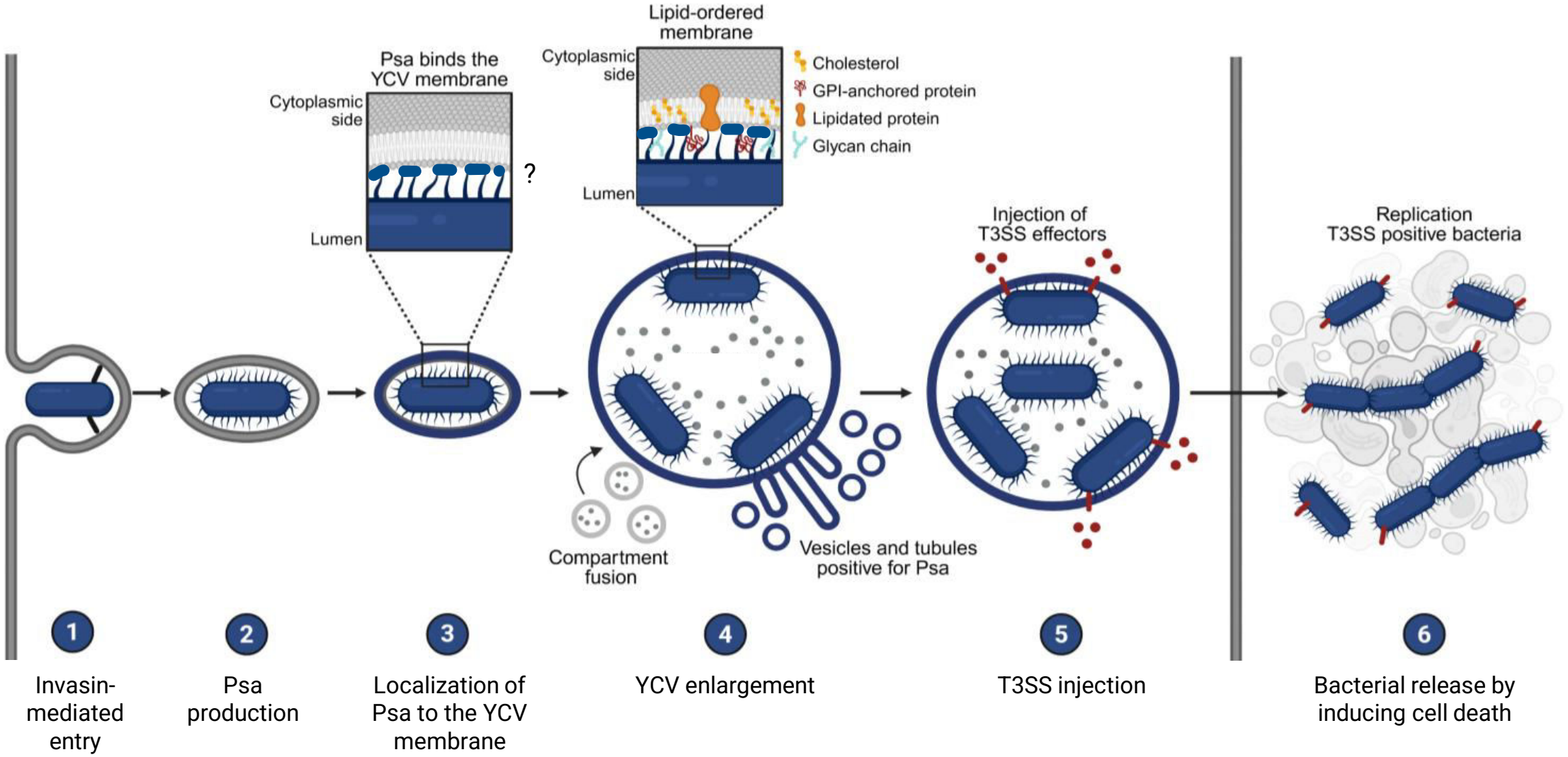
Proposed model for Psa-dependent YCV biogenesis in epithelial cells. (1) *Y. pseudotuberculosis* enters the host cell through invasin-mediated interactions. (2) Once the bacterium is enclosed in a vacuole, the Psa fimbria is expressed. (3) Psa binds the YCV membrane (inset), potentially by interacting with one of its ligands: glycosphingolipids or phosphatidylcholine. (4) Enlargement of the YCV is triggered, during which the vacuole fuses with endosomal compartments, while Psa-positive tubules and vesicles emerge from the vacuolar membrane. The membrane of the enlarged YCV displays features of a lipid-ordered state (inset), including cholesterol and GPI-anchored proteins. Glycan chains and lipidated proteins are canonical constituents of lipid-ordered domains and are illustrated for context. (5) Bacteria assemble their T3SS and inject effectors across the vacuolar membrane into the host cytoplasm. (6) Host cell death is induced in a T3SS-dependent manner, promoting bacterial release and extracellular replication with an active T3SS. Psa is depicted on released bacteria for continuity; whether the fimbria is retained following release was not addressed in this work. Created with BioRender.com.**SUPPLEMENTAL FIGURES**

Pathogenic *Yersinia* have been used over the years as major models to investigate the molecular basis of host-pathogen interactions. Indeed, invasin was the very first virulence factor shown to promote bacterial internalization within non-phagocytic epithelial cells for *Y. pseudotuberculosis* [47] and *Y. enterocolitica* [48] through interaction with β1-integrins as host cell receptors [11,12]. An insertion sequence has inactivated the *inv* gene in *Y. pestis* [46], hampering bacterial entry in epithelial cells. Nevertheless, *Y. pestis* was previously observed proliferating within spacious vacuoles in phagocytic cells, proposed as a means to evade early host defenses [14,49]. Subsequently, this intracellular stage was observed as a common evolutionary strategy for *Y. pestis* and *Y. pseudotuberculosis* [10], and it was proposed that the autophagy machinery participated in the biogenesis of this niche [16,21,23]. Subversion of autophagy was also described following the invasin-β1 integrin-dependent internalization of *Y. enterocolitica* [24,25]. Apart from the autophagy pathway, endosomal markers such as LAMP-1 and Rab5 have been described to be recruited during YCV biogenesis [21–23], and it has been proposed that the hijacking of the endosomal pathway and Rab GTPases is central for replication of *Y. pestis* in macrophages [18,19]. Our results support this endosomal hijacking by showing that YCVs acquire late endosomal markers (LAMP-1, Rab7, and CD63). On the bacterial side, it has been shown that the response regulator PhoP in *Y. pseudotuberculosis* [50] and the *pgm* locus in *Y. pestis* [51] are required for bacterial replication within macrophages, with no bacterial factors yet identified as responsible for YCV biogenesis. Our results now identify the chaperone-usher fimbria Psa in *Y. pseudotuberculosis* as the bacterial factor promoting vacuole enlargement.

Psa was originally identified as a *Y. pestis* surface antigen produced at acidic pH and 37°C [33,52] associated with agglutination of red blood cells, skin lesions in infected animals, and cytotoxicity for monocytes [34]. These biological activities were also reported for Psa in *Y. pseudotuberculosis* [53]. More recently, Psa was proposed as a *Y. pestis* antiphagocytic factor in the context of interactions with macrophages [54], but also as an adhesin for alveolar epithelial cells in the lungs [55]. Importantly, Psa was shown to be required for full *Y. pestis* virulence in the context of bubonic plague [38,39]. Psa has been reported to be assembled through the action of PsaB and PsaC, functioning as chaperone and usher, respectively, with PsaA as the fimbria subunit [56,57]. In addition, the PsaE and PsaF regulators mediate the high temperature and low pH activation of the *psa* locus [58,59]. PsaA has been described to interact with β1-linked galactosyl residues in glycosphingolipids and the phosphocholine group in phospholipids [60,61], and it has been proposed in *Y. pseudotuberculosis* that PsaA favors binding to mammalian cells [62]. The homologous Myf in *Y. enterocolitica* has been associated with the production of a surface fibrillar structure [63,64] only at the surface of pathogenic strains [65], but its function has never been explored. Nonetheless, it has been proposed that, during evolution, Myf specialized as a carbohydrate-binding adhesin, facilitating the attachment of *Y. enterocolitica* to intestinal cells and lacking affinity for phosphatidylcholine [61].

Psa and Myf both belong to the γ-fimbria chaperone-usher family, together with other fimbriae described as important virulence factors for several bacterial species, mediating adherence and interactions with host tissues [66]. For instance, one of the most characterized examples corresponds to FimA of *E. coli*, where the rigid helical fimbria is assembled by the chaperone FimC and the usher FimD and is tipped with the monomeric adhesin FimH [67,68]. In uropathogenic *E. coli*, FimH binds to the alpha-D-mannosylated moieties of the host surface glycoproteins uroplakins Ia and Ib, which coat the luminal surface of the mammalian bladder urothelium [69]. FimH/uroplakins interaction prevents not only bacterial cleansing by mechanical shear forces of urine flow [70], but also triggers bacterial internalization within bladder cells [71,72], allowing the formation of an intracellular niche where *E. coli* is protected from immune responses and establishes a quiescent intracellular bacterial biofilm in the cytoplasm responsible for recurrent infections and dependent on FimH [73–75]. Furthermore, the pseudo-capsule F1 of *Y. pestis* is another example of a chaperone-usher fimbria, proposed to play a role as an antiphagocytic factor and promote flea-borne transmission [76,77]. Other chaperone-usher fimbriae have been identified in *Y. pestis* potentially playing a role in cell adhesion, through molecular mechanisms to be elucidated [78].

To our knowledge, our work is the first report demonstrating a role for fimbria in the biogenesis of a bacterial intracellular compartment. PsaA was reported to be activated by intracellular association with macrophages [56]. In addition, a bacterial point mutant unable to assemble the fimbria polymer does not show Psa relocalization from the bacterial surface to the YCV membrane and precludes vacuolar enlargement, suggesting that Psa polymerization and relocalization are critical steps leading to vacuolar enlargement. In the same vein, deletion of the *psaA* gene fully inhibits the capacity of *Y. pseudotuberculosis* to enlarge its YCVs without influencing bacterial replication or survival. Through dextran fusion assays, we showed that WT vacuoles fuse more frequently with endosomal compartments than a Δ*psaA* mutant, and we hypothesize that these compartments bring membranes to support YCV enlargement. However, how Psa interacts with the YCV membrane and alters trafficking remains to be characterized. A concomitant study also identified Psa as the bacterial factor triggering vacuole enlargement in *Y. pseudotuberculosis* (Lüneberg et al. submitted to BioRxiv), consistent with our findings. The authors also show that Psa can be contained inside extracellular vesicles that trigger vacuole enlargement and that the enlargement could be the result of osmotic changes dependent on a vacuolar calcium transporter and the vacuolar ATPase. Both our research and theirs support the role of Psa as the factor triggering vacuole enlargement and as a potential endosomal hijacker.

Pathogenic *Yersinia* species have also been instrumental in understanding the seminal contribution of T3SS in bacterial pathogenesis [79,80]. Activation of the *Yersinia* T3SS depends on a complex regulatory pathway, in which temperature serves as the primary gating signal indicating host entry. Shift from environmental (25°C) to host (37°C) temperatures induces expression of the master transcriptional activator LcrF (VirF in *Y. enterocolitica*), which will induce expression of T3SS structural genes and effectors [81,82]. Nevertheless, secretion of Yops is repressed until secondary signals trigger T3SS opening, and direct contact with host cell membranes triggers Yops translocation to the host cell cytoplasm [83]. The bacterial inner membrane proton motive force is also a critical factor that energizes both the assembly of the T3SS basal body and the secretion kinetics of unfolded Yop substrates [84]. In addition, host factors have been proposed as key players for injection, and along this line, it has recently been shown that the presence of membrane lipid ordered domains and GPI-binding proteins are necessary for optimal T3SS injection [45,85]. Our observations show that U2OS cells infected with WT bacteria mount a stronger inflammatory host response than cells infected with the Δ*psaA* mutant. This phenomenon could be associated with WT bacteria significantly inducing more host cell death and bacterial release at late time points post-infection (24 h), potentially due to a more active T3SS at the intracellular level. Since no differences were detected in injection under *in vitro* or extracellular conditions, we hypothesize that this phenomenon is not dependent on a direct interaction between Psa and the T3SS, but instead that Psa contributes to remodeling of the YCV, generating a compartment with membrane properties that favor T3SS activation and effector delivery into the host cytoplasm.

By performing a *Yersinia* genus-wide investigation for the presence of *psa* and *myf* operons, we observed that the locus is present in other species beyond the three major pathogens, and all these species express their fimbriae in their intracellular environment. Indeed, Psa is present in all species of the *Y. pseudotuberculosis* complex, which, besides *Y. pestis* and *Y. pseudotuberculosis*, also includes *Y. wautersii*, a species that has been isolated from humans and has been proposed as potentially pathogenic [86], and *Y. similis*, which has been considered until now as non-pathogenic, while being commonly isolated from the intestinal tissue of animal species [87]. Although neither *Y. wautersii* nor *Y. similis* have ever been explored in the context of host-pathogen interactions, they both encode for an invasin and, as shown by our results, these species have the capacity to invade epithelial cells and generate YCVs. We hypothesize that, as in the case of *Y. pseudotuberculosis,* Psa is the molecule responsible for the formation of enlarged YCVs in *Y. pestis*, *Y. wautersii*, and *Y. similis*. It would be worth investigating in the future whether the two nonpathogenic species can expand superficially in the enterocyte layer of the animal intestine, where colonization may allow bacterial expansion and shedding in feces without causing severe infections. In the case of *Y. pestis*, the intracellular lifestyle occurs in phagocytic cells, where Psa could also contribute to the biogenesis of this compartment, considering that our results show that a Δ*psaA* mutant of *Y. pseudotuberculosis* also evidences a non-enlarged compartment in murine macrophages. Notably, it has been recently proposed that the intracellular lifestyle of *Y. pestis* could contribute to persistence in the environment and the vertical transmission of the bacteria since it was detected inside spacious YCVs in the oocytes of the flea *Xenopsylla cheopis* [88], where Psa could also contribute to this novel niche. Concerning Myf, only *Y. enterocolitica* carries the full operon (structural subunit, chaperone, and usher), and the fimbria can be detected labeling the YCV as well. While other close species such as *Y. fenwicki, Y. artesiana,* and *Y. proxima* harbor an invasin, they evidence an incomplete or fully absent *myf* locus. Whether these species can enter or survive inside cells and establish YCVs remains to be determined. Nevertheless, the loss of the capacity to produce fimbriae in these invasin positive species could be attributed to a change in their niche towards becoming environmental species.

Our study has several limitations, with the main one being the cell line employed in this study. Although U2OS cells represent a great model for high-throughput screening and imaging, the key phenotypes identified in this study should be validated in more physiological cell models such as intestinal and phagocytic cells, where the host cell response and the dynamics of infection may vary. In addition, as mentioned above, further experiments should be performed to validate whether the fimbria encoded by the other *Yersinia* (particularly *Y. pestis* and *Y. enterocolitica*) is playing the same role as the one identified for *Y. pseudotuberculosis*. Furthermore, the specific interaction between Psa and the YCV membrane remains to be elucidated, although the fact that both Psa and Myf can be found in the YCV membrane suggests that it probably corresponds to a shared ligand, such as glycosphingolipids. It was previously shown that Psa could interact with host membranes, and it was hypothesized that this interaction was due to glycosphingolipids [89], further motivating this validation.

Putting all our results into perspective, we hypothesize that Psa and Myf have been acquired independently during *Yersinia* evolution as factors associated with the bacterial intracellular lifestyle, potentially allowing *Yersinia* spp. to modulate their YCV inside eukaryotic cells for persistence. Upon the appearance of more severe mammalian pathogenicity in the genus through the acquisition of the pYV encoding the T3SS, we propose that the intracellular stage became a preparatory niche for the bacteria to survive until the T3SS is expressed, assembled, and ready to inject, allowing the bacteria to be released with an active T3SS to establish the replicative and virulent extracellular stage. Additional research in other species, cell types, and *in vivo* should eventually provide more evidence to test these hypotheses, illuminating the role of Psa, of the YCV, and of the intracellular lifestyle in the virulence and evolution of *Yersinia* spp.

## ACKNOWLEDGEMENTS

This research was supported by the Institut Pasteur Paris. This work was also supported by the Fondation pour la Recherche Médicale (grant number ECO202306017408 to JBC), Inception project (ANR-16-CONB-0005, to JBC), and LabEx Integrative Biology of Emerging Infectious Diseases (ANR-10-LBX-62-IBEID). This work was also supported by the ATIP-Avenir program to A.W. We acknowledge the ImagoSeine core facility of the Institut Jacques Monod, the UtechS PBI and IAH core facilities of the Institut Pasteur, all members of the France BioImaging infrastructure supported by the French National Research Agency (ANR-24-INBS-0005 FBI BIOGEN) and GIS-IBiSA, and the support of the Région Île-de-France (Sesame, ImagoSeine) and DIM1HEALTH 2.0 (UtechS PBI).

The authors thank Anne Danckaert, Quentin Leprat, Jean-Marc Verbavatz, Remi Le Borgne, Ivo G. Boneca, Arnaud Echard, Kristine Schauer, Cédric Delevoye, Etienne Morel, Nathalie Sauvonnet, Robert G. Parton, Thierry Soldati, Stéphanie Seveau, Camila Valenzuela Montenegro, and Léa Swistak for enriching discussions and their feedback. We thank Matteo Bonazzi, Virginie Stévenin, and Christophe Beloin for gifting us some cell lines and plasmids used in this study. We also thank Christelle Travaillé for microscopy training and Hugo Varet for guidance during the statistical analysis. The authors thank all the members of the *Yersinia* Unit, as well as trainees Vildan Çakıl, Jeannie Chau and students from the Institut Pasteur General Microbiology course who helped with the enrichment of the mutant library, and Sulaymanman El Badri for help concerning work with bioluminescent reporters.

## AUTHOR CONTRIBUTIONS

Conceptualization by J.B.C., A.D., J.P.C. Experiments, acquisitions, and data analysis performed by J.B.C., A.D., J.M., O.P.P., A.G.G., S.A., G.M., K.E., A.W., P.Y.M., J.G. Phylogenetic analyses performed by C.S. Identification of transposon insertion site by P.L.B. Image analysis and statistics performed by J.B.C., A.D., N.M., M.S.P., G.M., K.E., M.H. Funding acquisition by J.P.C., J.B.C. Supervision by J.P.C., A.D, M.L., J.Y.T., J.E., N.A. Writing and editing by J.B.C., A.D., J.P.C.

## DECLARATION OF GENERATIVE AI AND AI-ASSISTED TECHNOLOGIES IN THE WRITING PROCESS

During the preparation of this work, the authors used Claude (Anthropic) to improve the clarity, grammar, and readability of the manuscript text. After using this tool, the authors reviewed and edited the content as needed and take full responsibility for the content of the published article.

## MATERIALS AND METHODS

### Bacterial strains

Bacterial strains used in this study are specified in Table S1. For *Yersinia* spp., strains were grown in lysogeny broth medium (LB, Difco) in liquid broth under agitation overnight or in agar plates for two days at 28°C. To induce the production of Psa, *Yersinia* spp. were grown in liquid LB at pH 6 at 37°C overnight. To induce the T3SS, bacteria were grown in LB-MOX liquid (LB without NaCl supplemented with 20 μM MgCl2, 20 μM sodium oxalate, and 1% NaCl). For pYV loss, candidates were selected on calcium-deficient Congo-red magnesium oxalate tryptic soy agar (CR-MOX). For *Y. pestis*, LB plates were supplemented with 0.002% porcine hemin. For *Escherichia coli*, strains were grown in LB broth or agar plates overnight at 37°C. When required, the media were supplemented with carbenicillin (Carb, 100 μg/mL), kanamycin (Kan, 30 μg/mL), arabinose (Ara, 5 mM), or diaminopimelic acid (DAP, 0.3 mM). Bacterial concentrations were determined by optical density at 600 nm (OD_600nm_) and by colony-forming unit (CFU) enumeration.

### Eukaryotic cell culture

Cells lines used in this study are listed in Table S2. Epithelial cell lines were cultured in Dulbecco’s Modified Eagle Medium with GlutaMAX (DMEM, GIBCOTM, ref. 31966047) supplemented with 10% heat-inactivated fetal bovine serum (FBS, Biowest) and maintained at 37°C and 5% CO_2_. For U2OS mCherry (kind gift from M. Bonazzi, Institut de Recherche en Infectiologie de Montpellier), media were supplemented with puromycin (Puro, 10 μg/mL).

For murine bone marrow-derived macrophages (BMDMs), cells were isolated from female 7-8-week-old C57BL/6J mice (Charles River, ref. 632C57BL/6J). Mice were euthanized by cervical dislocation, and femurs were extracted and cleaned. Bone extremities were removed with fine scissors, and the marrow cavity was flushed with 10 mL of cold phosphate-buffered saline (PBS, Gibco, ref. 14190-094) using a 5 mL syringe fitted with a 21G needle into a petri dish. The resulting cell suspension was filtered sequentially through 100 µm and 70 µm strainers and centrifuged (400 × g, 10 min, 4°C). The pellet was resuspended in 1 mL of red blood cell lysis buffer (Sigma-Aldrich) and incubated for 15 min at room temperature (RT). Lysis was stopped by adding 10 mL of PBS, followed by centrifugation (400 × g, 10 min, 4°C). Cells were resuspended in 5 mL of complete DMEM (supplemented with 15% fetal calf serum, 10 mM HEPES, Gibco, and 50 µM 2-mercaptoethanol) containing 50 µg/mL of penicillin-streptomycin (Gibco). A total of 3E7 cells were seeded in a tissue culture-treated dish (Falcon, ref. 353003) in 12 mL of complete DMEM containing 50 µg/mL penicillin-streptomycin and 50 ng/mL recombinant mouse colony-stimulating factor (M-CSF) (ImmunoTools), and incubated for 24 h at 37°C, 5% CO₂. After 1 day of differentiation, non-adherent cells were collected, centrifuged (400 × g, 10 min), and resuspended in 36 mL of antibiotic-free complete DMEM containing 50 ng/mL M-CSF. The suspension was distributed across non-tissue culture-treated dishes (Greiner) and incubated for 24 h at 37°C, 5% CO₂. After 3 days of differentiation, 4 mL of complete DMEM containing 50 ng/mL M-CSF was added to each dish. After 6 days of differentiation, BMDMs were fully differentiated and harvested by replacing the culture medium with 12 mL of cold complete DMEM per dish and detaching cells by vigorous flushing. Cells were centrifuged (400 × g, 10 min, 4°C) and resuspended in 10 mL of complete DMEM. Cell density was adjusted to 3E5 cells/mL in complete DMEM containing 22.5 ng/mL M-CSF, and this macrophage suspension was used to seed 96-well plates (100 µL/well) or cell culture dishes, as required for downstream applications.

### Bacterial genetics

Plasmids and primers used in this section are described in Tables S3 and S4, respectively.

#### Construction of a transposon-mutant library

A random-mutant library was constructed using the pSAM-AraC plasmid [90] harboring the Himar*1* mariner transposon with the ability to insert into TA dinucleotides. To generate the mutants, mating was performed using an overnight culture of *E. coli* MFD-pir as donor and *Y. pseudotuberculosis* IP32953 as a recipient. Strains were mixed (OD 2, 1:1 ratio) and placed on a 0.45 µm filter (Millipore, ref. HVWP047S6) on an LB/Ara/DAP plate for 4 to 6 h at 28°C. The filter was washed in LB, diluted, and plated in LB/Kan and incubated at 28°C for two days. Individual transconjugants were picked using a sterile toothpick and inoculated into a 96-well tube plate containing 800 μL of LB/Kan broth per tube and incubated overnight under agitation at 28°C. The previous liquid overnight growth was used to store each transconjugant at −80°C in LB glycerol 20% in ordinary tubes organized in a rack and 2D barcoded tubes (Fisher Scientific, ref. 15573704).

To identify the transposon insertion site, single-primer PCR using primer 1969 was performed on each transconjugant grown overnight in LB (broth or agar plate) as described elsewhere [91]. The obtained PCR products were then transferred to a 96-well sequencing plate and sent to Eurofins Sequencing Services for Sanger sequencing employing oligo 1961 as the sequencing primer. Sequencing results were processed by identifying the last 42 nucleotides of the transposon sequence downstream of primer 1969 and then aligning the following 50 nucleotides to the *Y. pseudotuberculosis* IP32953 genome (NCBI accessions NC_006155.1 for the chromosome, NC_006153.2 for pYV, and NC_006154.1 for pYptb32953 cryptic plasmid) to determine the site of insertion. Transposon insertion sites were identified by searching the 42 bp downstream oligo 1969, followed by aligning the following 50 bp to the bacterial genome. Hits were classified into five confidence levels based on query length and mismatches to the transposon and genome sequences: high (transposon: 42 bp query, 0–3 mismatches; genome: 1 hit, 0-5 mismatches), good (transposon: 42 bp query, 4-10 mismatches; genome: 1 hit, 6-9 mismatches), medium (transposon 37-42 bp query, 11-20 mismatches; genome: 1 hit, 10-16 mismatches), low (transposon: 11-37 bp query, <10 mismatches; genome: >1 hit, >16 mismatches), or null (transposon: <10 bp query, genome: 0 hits). For visual representation, mutants assigned to medium, good, or high confidence based on the insertion site were mapped against the genome of *Y. pseudotuberculosis* IP32953 using pyCirclize v1.10.1 [92] in Python v3.11, with Biopython v1.87 [93]. A circular map was generated separately for each replicon from its GenBank annotation file and transposon insertion coordinates to display genomic coordinates, position of insertion, forward-strand and reverse-strand CDS, and the deviation of GC content from the average GC content of the whole genome (blue above, green below the average). GC content was calculated in a sliding window of 1/500 of replicon length with a step of 1/1000 of the replicon length.

#### Gene deletion

The pCVD442 vector [94] was used to generate deletions of the entire gene of interest through homologous recombination. To delete *psaA*, 591 bp upstream of *psaA* were amplified by PCR using oligonucleotides 995 and 996, and the 485 bp downstream with oligonucleotides 997 and 998. Upstream region was cloned into SalI/SphI and the downstream into SphI/SmaI, generating plasmid pCVD442-up-down-*psaA*. To generate a point mutation in the amino acid sequence of PsaA, a two steps PCR was used to change the tryptophan at position 113 for an alanine (W113A). In the first step, two PCR products were obtained using pair of oligonucleotides 995 and 2472 and pair of oligonucleotides 2471 and 998, where 2471 and 2472 are antisense oligonucleotides harboring the nucleotide substitution. Second step, one PCR product was obtained using as DNA template the two PCR products previously obtained and oligonucleotides primers 995 and 998. The final PCR product (1556 bp) was cloned in SalI/SmaI restriction sites, generating pCVD442-W113A. To delete *yscF*, 530 bp upstream of *yscF* were amplified using primer 2571 and 2572 and 508 bp downstream using 2573 and 2574. Then, a second PCR product was obtained using as DNA templates the two PCR products previously obtained and oligonucleotides 2571 and 2574. The final PCR product (1072 bp) was cloned into pCVD442 following vector amplification with oligonucleotides 2569 and 2570 and using the NEBuilder® HiFi DNA Assembly Cloning Kit (New England Biolabs, ref. E5520S) as described in the commercial protocol, generating plasmid pCVD442-up-down-*yscF*. All constructed pCVD442 plasmids were electroporated in *E. coli* BW for amplification and verified through sequencing. After that, plasmids were electroporated into *E. coli* SM10 and transferred to *Yersinia* by mixing the two strains (OD 1, 1:1 ratio) and mating on a 0.45 µm filter (Millipore, ref. HVWP047S6) in a LB plate overnight at 28°C. The filter was washed in LB, diluted, and plated in LB/Irg/Carb incubated at 28°C for two days to select *Yersinia* merodiploids. Resistant colonies were grown overnight in LB broth at 28°C and plated in LB without NaCl supplemented with sucrose 10% at 28°C for two days for counterselection. The deletion of the gene of interest was verified by PCR (*psaA* primers, 2295 and 2296; *yscF* primers, 2577 and 2578) and sequencing.

#### Gene insertion via miniTn7

The pUC18R6KT-miniTn*7*-Km vector [95] was used to insert fluorescent reporters, bioluminescent constructs, and *psaA* into the chromosome of *Yersinia*, based on the miniTn*7* unique insertion at the attTn*7* site between *pstS* and *glmS*. For fluorescence, the previously described pUC18R6KT-miniTn*7*-RFP [96] and pUC18R6KT-miniTn*7*-GFP (kind gift from C. Beloin, Institut Pasteur) [95] were used. For bioluminescent constructs, the previously described promoter fusion reporters pUC18R6KT-miniTn*7*-*luxCDABE* and pUC18R6KT-miniTn*7*-P*rplN*-*luxCDABE* and were used as a negative and positive control, respectively [97]. To construct a bioluminescent reporter under the *psaA* promoter, the *psaA* promoter region was amplified by PCR using oligonucleotides 769 and 770, which anneal 3’ downstream *psaF* and 5’ upstream *psaA* respectively. The resulting 531bp PCR product was cloned into SpeI/XmaI of pUC18R6KT-miniTn*7*-*luxCDABE*, generating a promoter reporter fusion designated pUC18R6KT-miniTn*7*-P*psaA*-*luxCDABE*. For complementation, the region between *psaF* and *psaB,* containing the *psaA* gene with its native promoter and terminator, was amplified by PCR using oligonucleotides 2425 and 2493 and cloned into ApaI/XhoI, generating pUC18R6KT-miniTn*7*-*psaA.* All generated plasmids were electroporated into *E. coli* BW for amplification and verified through sequencing. After that, plasmids were electroporated into *E. coli* SM10 for mating. Three-way mating was performed between *Yersinia*, *E. coli* SM10 harboring the pUC18R6KT-miniTn*7*-Km-derivative of interest, and *E. coli* SM10 harboring the pTNS2 vector, encoding the Tn*7* transposase. For this, the three strains were mixed (OD 2, 1:1:1 ratio) and placed on a 0.45 µm filter (Millipore, ref. HVWP047S6) in a LB plate at 28°C for 5h. The filter was washed in LB, diluted, and plated in LB/Irg/Kan incubated at 28°C for two days to select *Yersinia* that incorporated the construct. Resistant colonies were screened by PCR to verify the proper insertion of the miniTn*7* (primers 744, 745, 746, and 747) as previously described [97].

Once the promoter fusion bioluminescent reporters and the complementation construct were inserted into *Yersinia*, the Kan cassette flanked by FRT regions was removed by mating with a donor *E. coli* SM10 harboring the pFLP3 plasmid. Mating was performed by mixing the two strains (OD 2, ratio 1:1) and incubating them in a 0.45 µm filter placed in LB at 28°C for 5h. The filter was washed in LB, serially diluted, and plated in LB/Irg/Carb incubated at 28°C for two days to select *Yersinia* with the plasmid. The obtained colonies were tested by streaking in LB/Kan and incubated overnight at 28°C to verify cassette loss. Colonies sensible to Kan were grown overnight in LB broth at 28°C and plated in LB without NaCl supplemented with sucrose 10% at 28°C for two days to remove the pFLP3 through counterselection. Plasmid loss was confirmed by streaking in LB/Carb and incubation overnight at 28°C.

#### Insertion of YopE-TEM construct

To generate *Yersinia* containing the YopE-TEM construct for secretion assays, the pSR47S-E-TEM [41] was introduced into *Yersinia* by mating. For this, *Yersinia* and *E. coli* SM10 containing the pSR47S-E-TEM were mixed (OD 2, 1:1 ratio) and placed on a 0.45 µm filter (Millipore, ref. HVWP047S6) in a LB plate at 28°C for 5h. The filter was washed in LB, diluted, and plated in LB/Irg/Kan and incubated at 28°C for two days to select *Yersinia* that incorporated the construct. Resistant colonies were verified by sequencing to confirm integration of the plasmid into the pYV, resulting in two copies of *yopE*: one copy consisting of the native *yopE* promoter driving the TEM reporter, followed by plasmid sequence and the intact *yopE* promoter present on the plasmid driving a wild-type *yopE* open reading frame, as previously described [41].

#### Removal of the pYV

To cure the pYV plasmid, strains were grown overnight in liquid LB at 37°C and plated on CR-MOX [98]. Bacteria that lost the plasmid were selected based on their capacity to grow faster and produce big white colonies and they were further verified by PCR (primers 160A and 160B).

### Quantification of intracellular gentamicin and minimal inhibitory concentration

U2OS cells were seeded in 96-well flat-bottom culture plates (TPP®, ref. 92096) (100 μL per well) at a density of 1.5E5 cell/mL, followed by overnight incubation at 37°C and 5% CO_2_. Well content was then replaced with culture media containing Gen at 25 μg/mL, followed by incubation under the same conditions. After different exposure times, media containing Gen was removed and three washes were performed in each well using culture media to remove traces of the antibiotic. Cells were then lysed with distilled water, and five wells were pooled for further quantification of the intracellular Gen. Cell-containing wells without Gen treatment were used as a control.

Intracellular Gen was quantified by injecting 10 μL of the sample into a Dionex Ultimate 3000 UHPLC system coupled to a qExactive Focus (Thermo Fischer) equipped with an electrospray ionization source, operating in positive ion mode. A Luna(R) Omega C18 column (150 x 2.1 mm, 100 A, 1.6 μm) was used, with a flow rate of 0.3 mL/min and a linear gradient from 10% B to 80% B over 25 min (A: H2O + 0.1% formic acid, B: acetonitrile + 0.1% formic acid), and the column was re-equilibrated over 5 min under the initial conditions. The column temperature was 20°C. The concentration of Gen was then determined using a calibration curve of spiked samples, which was constructed by plotting the gentamicin peak area against its concentration. The limit of detection of the technique corresponded to 0.0026 μg/mL of Gen per analyzed sample.

In parallel, the MIC for Gen was determined for the *Y. pseudotuberculosis* IP32953 strain through E-test (bioMérieux, ref. 412368) and broth dilution assay in DMEM/FBS. For the E-test, an overnight culture was adjusted to an OD_600nm_ of 0.02, and 5 mL of the suspension was loaded in an LB agar plate. Excess volume was removed, plates were dried, and the E-test was placed in the center of the plate. Lecture of the inhibition halo was performed after 24 h incubation at 28°C to determine the MIC. For the broth dilution assay, increasing concentrations of Gen (1, 2, 4, 6, 8, 10, 12, 14, 16, and 18 μg/mL) were tested in a 96-well plate, at a volume of 150 μL per well at a bacterial OD_600nm_ of 0.1. Plates were incubated at 37°C, 5% CO_2_ to simulate infection conditions. After 24 h, the OD_600nm_ of each well was measured and the media of each well was plated in LB for CFU enumeration.

### Antibody generation

Antibodies generated during this study were developed and purchased from Covalab. Antibodies against *Y. pseudotuberculosis* IP32953 were raised in guinea pig after inoculation with heat-killed bacteria (1 h, 60°C). Antibodies against Psa were developed through two different methods. To recognize linearized PsaA in Western Blot, antibodies were raised in rabbits against two PsaA peptides: SGEVTVKQGNTFHVDF and YINDDSPKDIKDHLY. To recognize native Psa in immunofluorescence, a Psa-rich fraction was first obtained through protein precipitation. For this, *Y. pseudotuberculosis* IP32953 pYV-negative was grown overnight in LB pH 6 at 37°C under agitation. The overnight culture was vortexed and strongly mixed to detach the fimbria from the bacterial surface, followed by centrifugation at 940 x g for 30 min at 4°C. Proteins in the supernatant were precipitated using ammonium sulfate at 45% saturation under agitation for 1 h and centrifugation at 940 x g for 30 min at 4°C. Saturation was repeated at 60% ammonium sulfate. The protein concentration of the obtained pellets was measured by Qubit Protein BR Assay (ThermoFisher Scientific, ref. Q33211) and loaded onto an SDS Page and Western Blot to confirm the presence of PsaA in the fractions. The 45% fraction was sent to Covalab to raise antibodies in rabbits. To remove antibodies non-specific for Psa, the rabbit sera were absorbed three times with heat-killed Δ*psaA* (1 h, 60°C) cultured in LB pH 6 at 37°C, followed by centrifugation at 13 000 rpm for 30 min at 4°C. To label native Myf by immunofluorescence, a Myf-rich fraction was obtained as described above from an overnight culture of *Y. enterocolitica* WA pYV⁻, and the 45% fraction was sent to Covalab for antibody production in rabbits. The resulting serum was pre-adsorbed against heat-killed (60 °C, 1 h) WA pYV⁻ bacteria grown in LB pH 7 at 37 °C.

### Holotomography/live cell imaging

For holotomography/live cell imaging, U2OS cells were seeded in 35 mm low μ-dishes (ibidi, ref. 80136) at a density of 5E4 cells per well and incubated for 24 h at 37°C and 5% CO_2_. *Y. pseudotuberculosis* IP32953 WT-RFP were cultured overnight in LB at 28°C. The next day, bacteria were washed in PBS and diluted in DMEM/FBS to get an inoculum at a density of 1E5 CFU/mL, for a multiplicity of infection (MOI) near 2. Dishes were then centrifuged at 188 x g for 5 min and incubated at 37°C, 5% CO_2_ for 30 min. Afterwards, the content of each well was removed, and the wells were washed thrice with media and incubated in DMEM/FBS/Gen 25 μg/mL to kill extracellular bacteria. A non-infected dish was included as a control. In some cases, the DMEM/FBS/Gen media of each dish was removed after 4 h of incubation, followed by three washes with DMEM/FBS to remove the traces of Gen, and replaced with DMEM/FBS to visualize the behavior of bacteria exiting the cells. Dishes were then placed in a temperature- and CO_2_-controlled chamber coupled with the holotomographic microscope Nanolive CXA (Nanolive, Ecublens, Switzerland) and the Eve Analytics software (Nanolive, Ecublens) to capture the live kinetics of infection. Cells were monitored for 24 h, and images were acquired every 20 min using the refractive index and TRTC fluorescence channels of the microscope.

### Spinning disk fluorescence live imaging

For the recruitment of cellular markers, live imaging was performed in HeLa cells engineered to express GFP LAMP-1, CD63, or Rab7 (kind gift from V. Stévenin, Leiden University Medical Center). For this, cells were seeded at a density of 1E5 cells/mL in 96-well flat bottom Pheno Plates (Revvity, ref. 6055302) and incubated overnight at 37°C and 5% CO_2_. For the recruitment of dextran, U2OS cells were seeded at a density of 1E5 cells/mL in 96-well flat-bottom Pheno Plates and cultured overnight at 37°C and 5% CO_2_ in DMEM/SVF containing 0.5 mg/mL of Dextran, Alexa Fluor™ 488; 10,000 MW (ThermoFisher Scientific, ref. D22910). On the day of infection, the medium was replaced with fresh DMEM/SVF 2 h before the infection to allow dextran internalization.

*Y. pseudotuberculosis* strains engineered to express fluorescent RFP were cultured overnight in LB. For infection, bacteria were washed in PBS and diluted in FluoroBrite^TM^ (ThermoFisher Scientific, ref. A1896701) supplemented with 10% FBS to 5E5 CFU/mL (MOI of 5). The medium in each well was replaced with 100 μL of the inoculum, followed by plate centrifugation at 188 g for 5 min to synchronize infection, and 30 min of incubation at 37°C, 5% CO_2_ for bacterial infection. Each well was then washed thrice, and its content was replaced with FluoroBrite^TM^/SBF and Gen 25 μg/mL. The plate was then incubated in a temperature- and CO_2_-controlled chamber, part of the Spinning Disk Nikon Eclipse Ti2 equipped with the CSU-547 W1 spinning disk confocal scanning unit (Yokogawa), a 40× 1.15 NA water immersion objective, a fibre-coupled Coherent OBIS laser illumination system (405/488/561/640 nm), and a Prime 95B sCMOS camera (Teledyne Photometrics). Acquisition was controlled by Nikon’s NIS-Elements JOBS model. A total of five fields of view per well were captured every 20 min using the Cy3 (exc. 561 nm) and GFP (exc. 488 nm) channels, capturing a z-stack of ± 2 μm. A maximal projection of the z-stack was reconstructed using the NIS-Elements software, and movies were analyzed in Fiji after applying a simple ratio bleach correction (version 2.1.0). The percentage of positive YCVs for each marker was determined manually by visual inspection of the movies. Dextran intensity was quantified in Fiji imageJ [99] by manually tracing a region of interest around the bacteria (corresponding to the YCV) and calculating the mean intensity. To determine background intensity, five regions of interest of the same size were drawn in empty areas distributed across different zones of the same image, and their mean intensities were averaged. This background value was subtracted from each vacuole’s mean intensity.

### Fluorescent spinning disk microscopy on fixed samples

#### Cell infection screen of the mutant library

For the primary screen, U2OS mCherry cells were seeded in a 96-well flat bottom PhenoPlate at a density of 1E5 cells/mL and incubated overnight at 37°C, 5% CO2. Transconjugants from the *Y. pseudotuberculosis* IP32953 generated mutant-library were cultured in LB/Kan overnight in 96 deep-well tubes under agitation at 28°C. After OD_600nm_ verification in a GlowMax® plate reader (Promega, ref. GM3000), bacterial cultures were diluted to 10^-3^ in DMEM/FBS/Puro to get the inoculum for the infection. Cell media was then replaced with 100 μL of bacterial inoculum, and the plate was centrifuged at 188 x g for 5 min at RT to synchronize infection, followed by 1 h incubation at 37°C, 5% CO_2_. Each well was then washed twice and replaced with 100 μL of DMEM/FBS/Puro supplemented with Gen 25 μg/mL and incubated at 37°C, 5% CO_2_. A total of eight positive (WT-infected cells) and negative (non-infected cells) control wells were included in each screening plate. For the confirmatory screen, the same procedure was followed, with the modification that the bacterial strains were cultured in LB overnight, and on the day of the infection, the bacteria were washed in PBS and diluted in DMEM/FBS to obtain an inoculum at a density of 1E6 CFU/mL, for an MOI of 10.

#### U2OS or BMDM infection

U2OS (only or mCherry) or BMDM were seeded in a 96-well flat-bottom PhenoPlate at a density of 1E5 cells/mL or 3E5 cells/mL, respectively, and incubated overnight at 37°C, 5% CO_2_. Bacterial strains were cultured overnight at 28°C in LB liquid or plate for U2OS or BMDM infection, respectively. The day of infection, bacteria were washed in PBS and diluted in DMEM/FBS to get an inoculum at an MOI of 10. When infection of two strains was assessed at the same time (WT RFP vs WT GFP or WT GFP vs Δ*psaA* RFP), the two inocula were mixed in a 1:1 proportion and vortexed. Cell media was then replaced with 100 μL of bacterial inoculum, and the plate was centrifuged at 188 x g for 5 min at RT, followed by 30 min incubation at 37°C, 5% CO_2_. When different *Yersinia* species were tested in U2OS cells, incubation was prolonged to 1 h. Each well was then washed thrice and replaced with 100 μL of DMEM/FBS supplemented with Gen (25 μg/mL for U2OS or 10 μg/mL for BMDM) and incubated at 37°C, 5% CO_2_. Bacterial inoculums were diluted and plated in LB for enumeration.

#### Labeling

For details of antibodies and reagents, see Table S5. At the time point of interest (24 h for the primary and confirmatory screens, variable for the other infections), cells were fixed for 15 min with 4% formaldehyde, blocked with 1% bovine serum albumin (BSA) in PBS (PBS/BSA), permeabilized with 0.1% Triton X-100 for 4 min, and washed once with PBS/BSA. For the immunostaining, cells were incubated for 30 min in PBS/BSA containing the respective primary antibody (1/500 of mouse α-human LAMP-1, rat α-mouse LAMP-1, rabbit α-Psa, or rabbit α-CD59). Wells were washed three times using PBS/BSA, followed by a 30 min incubation containing Hoechst 33342 (1/1000) to stain DNA and the respective secondary antibody (1/100 of goat α-mouse Alexa Fluor^TM^ Plus 488, goat α-rat Alexa Fluor^TM^ Plus 488, or goat α-rabbit Alexa Fluor^TM^ 647). Two final washes in 1% BSA were performed, and samples were kept in PBS at 4°C until microscopy.

For other probes, the following procedures were used. For Dextran, Cascade Blue™, 10,000 MW (ThermoFisher Scientific, ref. D1976), U2OS cells were seeded in DMEM/SVF containing 0.5 mg/mL of dextran overnight, followed by the removal of the dye and replacement with fresh DMEM/SVF 1 h before infection. Infection was performed as described above, and images were acquired without fixation after replacing the DMEM/FBS with FluoroBrite^TM^/FBS containing Gen 25 μg/mL. For monitoring membrane tension, the Laurdan fluorescent probe (Sigma-Aldrich, ref. 850582P) was added to the cells at 20 μM at 23 h p.i. for 1 h, followed by media replacement with prewarmed FluoroBrite^TM^/FBS containing Gen 25 μg/mL prior to imaging. For cholesterol labeling, cells were fixed and stained with filipin III (Sigma-Aldrich, ref. SAE0087, dilution 1/50) and DRAQ5 (ThermoFisher Scientific, 62254, diluted 1/500) for 30 min, without permeabilization.

#### Microscopy

Cells were imaged on the Revvity Opera Phenix® confocal spinning disk microscope (Revvity) using a 40x or 63x water immersion objective (numerical aperture of 1.1) and excitation/emission filters for Hoechst/Dextran Blue (exc. 405 nm, em. 456 nm), Alexa 488/GFP (exc. 488 nm, em. 522 nm), mCherry/RFP (exc. 561 nm, em. 599 nm), Alexa 647/DRAQ-5 (exc. 640 nm, em. 706 nm), or filipin III (exc. 405 nm, extended em. 494 nm). For Laurdan, the dye was excited at 405 nm, and emission was collected at 456 nm (ordered membrane) and 522 nm (disordered membrane) to determine its polarization.

#### Image analysis

To calculate Laurdan polarization, three z-steps of 0.5 µm were taken to generate a maximum intensity projection in z. Generalized polarization (GP) was calculated in Fiji imageJ [99] using the formula GP = (Intensity_456nm_-Intensity_522nm_) / (Intensity_456nm_+Intensity_522nm_). For each projection and channel, the background was subtracted using the modal gray value of the image, and pixels with intensities below one tenth of the maximum value of the corresponding channel were considered non-significant and excluded from the calculation, so that only pixels with signal in both channels contributed to the GP image. The membrane of individual YCVs was traced with segmented lines, expanded to a fixed width of 5 pixels. Thirty YCVs were drawn per condition. The mean GP was measured along each line on the GP image.

For Filipin III, intensity was quantified by manually tracing a segmented line around the vacuolar membrane of each YCV, expanded to a fixed width of 5 pixels, in one representative image per independent experiment (approximately 60 vacuoles per image). To determine background intensity, five lines of the same size were drawn in empty areas distributed across different zones of the same image, and their mean intensity was averaged. This background value was subtracted from each vacuole’s mean line intensity.

For Psa, Dextran Cascade Blue, and CD59 staining, the percentage of positive compartments was assessed by eye at the time points of interest.

### Stimulated emission depletion fluorescent microscopy (STED)

For imaging of bacteria only, bacteria were grown overnight in LB liquid at 28°C. Bacteria were washed in PBS and diluted in LB pH 6 at a density of 5E5 CFU/mL. A total of 500 μL of each bacterial preparation was placed in a flat 24-well plate containing 1.5 mm round cover slips. Plates were centrifuged at 188 g for 5 min and incubated at 37°C without agitation for 5 h.

For imaging of infected cells, U2OS were seeded density of 1E5 cell/mL in 1.5 mm round cover slips placed in a flat 24-well plate at a density of 1E5 cell/mL and incubated overnight at 37°C and 5% CO_2_. Bacterial strains were cultured overnight in LB at 28°C. The day of infection, bacteria were washed in PBS and diluted in DMEM/FBS to obtain an inoculum at an MOI of 5. The media in each well were replaced with 500 μL of the inoculum followed by centrifugation at 188 g for 5 min to synchronize infection, and 30 min of incubation at 37°C, 5% CO_2_ for bacterial infection. Each well was then washed thrice, and its content was replaced with culture media supplemented with Gen 25 μg/mL to eliminate extracellular bacteria until fixation.

At the time point of interest, coverslips were fixed in 4% paraformaldehyde (PFA) for 15 min and washed with PBS/BSA. Cells were permeabilized with 0.1% Triton X-100 diluted in PBS/BSA for 4 min, washed once with PBS/BSA, and blocked for 30 min in PBS/BSA at RT. Antibodies are described on Table S5. Coverslips were incubated face-down in 25 µL of the primary antibodies (guinea pig α-*Y. pseudotuberculosis*, rabbit α-Psa, or mouse α-LAMP-1) diluted in PBS/BSA and placed on Parafilm for 60 min at RT, followed by three 5-min washes in PBS/BSA and a further 30-min blocking step in PBS/BSA. Secondary antibodies (Star Red α-guinea pig, Star Red α-mouse, or Star Orange α-rabbit) were applied in the same manner (25 µL per coverslip on parafilm, 30–60 min at RT), followed by three 5-min washes in PBS/BSA. Coverslips were mounted on microscopy slides using 10–20 µL of Mowiol mounting medium, allowed to polymerize overnight at RT, and kept at 4°C until acquisition.

Confocal and STED images were acquired on a STED expert line microscope (Abberior Instruments) using a 100×/1.4 NA oil objective (Olympus) and Avalanche Photodiodes (single-point photon counting modules) detector (Excelitas). The two-color STED images were obtained in line-interleaved mode, switching on one excitation laser line at a time, 561 nm for Abberior StarOrange and 640 nm for Abberior StarRed. The laser line for STED was 775 nm, pulsed. Pinhole size was set to 0.7 Airy units in STED mode. In confocal mode, pixel size was 50 nm and elementary pixel dwell time was 1 μs with 10-line averaging. In STED mode, pixel size was 15 nm and elementary pixel dwell time was between 500 ns and 1.5 µs with averaging of lines between 15 and 150 for STAR Orange and STAR Red, for an effective dwell time between 15 µs and 32 µs.

STED Images were analyzed using Fiji ImageJ [99]. The region of interest along the membrane in the LAMP-1 channel was first straightened. Then, Gaussian fits of all the fluorescence intensity profiles of LAMP-1 across the membrane were independently shifted in order to be centered on the exact same transverse position, assuming no small radius of curvature of the membrane. Gaussian fits of the fluorescence intensity profiles of Psa were subsequently shifted by the same amount as for the alignment of the LAMP-1 fits. Relevant profiles of Psa were selected by imposing a lower threshold on the maxima of the Gaussian fits and an upper threshold on their widths. From the selected Psa profiles and LAMP-1 profiles, average profiles were computed to estimate the distance between the average positions. As well, the average of distances (in absolute values) between LAMP-1 and Psa distributions, over the selected positions along the membrane was calculated.

### Electron microscopy and immunogold

U2OS cells were seeded at a density of 1E5 cell/mL in cell culture Petri dishes (Falcon, ref. 353003) at a final volume of 10 mL and incubated overnight at 37°C and 5% CO_2_. Bacteria were grown overnight in LB broth at 28°C. The day of infection, bacteria were washed in PBS and resuspended in DMEM/FBS for an inoculum of MOI 50. For infection, the contents of each plate were replaced by 8 mL of inoculum and the plates were incubated at 37°C, 5% CO_2_ for 1 h. Each plate was then washed thrice with PBS, and its content was replaced with culture media supplemented with Gen 25 μg/mL until the time point of interest.

For transmission electron microscopy and serial block-face (SBF), at the timepoint of interest, the media of each plate was removed, and cells were washed once with DMEM without SVF. Cells were fixed in a mixture of 1% glutaraldehyde and 3% formaldehyde in PBS at RT for 1 h, washed with PBS, and stored at 4°C until processing. Sample blocks were prepared for transmission electron microscopy and serial block-face (SBF) using the NCMIR protocol [100]. For this, samples were washed 3 times with PBS. After washing, cells were scrapped in 2% gelatin solution and then pelleted in 12% gelatin. Gelatin pieces containing cells were post-fixed with 2% osmium tetroxide reduced with 1.5% potassium ferrocyanide in PBS for 1 h, followed by incubation with a 1% thiocarbohydrazide (TCH) solution in water for 20 minutes at RT. Subsequently, samples were fixed with 2% OsO4 in water for 30 minutes at RT, followed by 1% aqueous uranyl acetate at 4 °C overnight. The samples were then subjected to en bloc Walton’s lead aspartate staining [101] and placed in a 60 °C oven for 30 minutes. Then samples were dehydrated in graded concentrations of ethanol for 10 minutes each. The samples were infiltrated with 50% agar low-viscosity resin (Agar Scientific Ltd) for 3 hours and 100% agar low-viscosity resin overnight. The resin was then changed to 100% agar low viscosity for 1 h, twice, and the samples were further incubated for 1 h prior to polymerization for 18 h at 60°C. The polymerized samples were mounted onto special aluminum pins for SBF imaging (FEI Microtome 8mm SEM Stub, Agar Scientific), with a two-part conduction silver epoxy kit (EMS, 190215). 70-nm-thin sections were cut using an EM UC6 ultramicrotome (Leica) and mounted on copper grids. Sections were examined with a 120 kV TEM (Tecnai 12, Thermo Fisher Scientific) equipped with a 4K CDD camera (Oneview, Gatan). SBF-SEM data was processed using Fiji and Amira (ThermoFisher). Manual segmentation was performed using Amira.

For immunogold, the content of each plate was removed at 24 h p.i., and cells were washed once in PBS. Cells were then trypsinized for 5 min at 37 °C, 5% CO_2_, followed by resuspension in DMEM/FBS. Cells were then centrifuged for 7 min at 200 x g and resuspended in PBS. Cells were centrifuged again for 7 min at 200 x g and resuspended in 4% PFA and 0.1% glutaraldehyde in PBS and incubated at ET for 1.5 h. Cells were centrifuged for 7 min at 200 x g to remove the fixation buffer, washed in PBS, centrifuged again, resuspended in PBS, and kept at 4 °C until analysis. Samples were centrifuged at 300 g for 10 min and, after removing the supernatant, cell pellets were included in 12% gelatin and infused with sucrose 2.3 M overnight at 4°C. 90 nm ultra-thin cryosections were made at −120°C on a LEICA FC7 cryo-ultramicrotome. Ultra-thin sections were retrieved with methylcellulose 2% / sucrose 2.3 M mixture (1:1) and collected onto formvar/carbon coated nickel grids. After removal of gelatine at 37°C, sections were incubated on drops of 1:100 rabbit α-Psa antibody diluted in PBS. After six washes of five minutes each, grids were incubated on drops of PBS containing 1:50 gold-conjugated goat α-rabbit (6 nm) (Aurion, Wageningen, Netherlands). Grids were finally washed with six drops of PBS (five minutes each), post-fixed in 1% glutaraldehyde, and rinsed with three drops of distilled water. Contrasting step was performed by incubating grids on drops of uranyl acetate 2% / methylcellulose 2% mixture (1:10). The sections were imaged in a transmission electron microscope at 100 kV (JEOL 1011).

### Cryogenic electron microscopy (CryoEM)

Cryo-EM gold grids (Quantifoil R2/2 Au 200 mesh, Quantifoil) were glow-discharged for one minute and placed under UV irradiation in a laminar flow hood for 15 min. Cell culture medium was added to the dish and equilibrated for 15 min at 37 °C. 1E5 U2OS cells were seeded and grown for 24 h at 37 °C, 5% CO_2_. RFP bacteria were cultured overnight in LB broth. On the day of the infection, bacteria were washed in PBS and diluted in DMEM/FBS to an MOI of 10. Before the infection, cells were washed three times with DMEM, and the media of each well was replaced with the inoculum, followed by centrifugation at 188 g for 5 min to synchronize infection, and 1 h incubation at 37°C, 5% CO_2_. Each grid was then washed thrice and incubated in DMEM/FBS supplemented with Gen 25 μg/mL until 8 h p.i. Cells were then washed 3 times in PBS and fixed for 15 min in 2% PFA (Electron Microscopy Science), 0.05% Glutaraldehyde (Sigma-Aldrich) in 0.1 M HEPES (Gibco), followed by 15 min in 4% PFA, 0.1% Glutaraldehyde in 0.1 M HEPES. Following fixation, grids were blotted from the backside for 7 seconds and plunged into liquid ethane using a Leica EM GP automatic plunger. To prepare Cryo-FIB lamella, plunge-frozen grids were first clipped using Autogrid rings (NanoSoft 11011003) and C-clips (NanoSoft 11011002). The grids were then transferred to an Aquilos 2 dual-beam cryo-FIB scanning electron microscope (cryo-FIB-SEM; ThermoFisher Scientific) using its cryo-transfer system. The grids were first mapped in Maps V3.29 (ThermoFisher) to identify cells of interest before deposition of an organometallic platinum layer for 1 min using the gas injection system. Lamellae were then automatically milled in AutoTEM (V2.4.3 ThermoFisher) at a 10° angle, stepwise with a 1 nA-10 pA reducing current until the final thickness reached approximately 150-250 nanometers. After final polishing of the lamellae manually using a 10nA cleaning cross-section pattern, they were then unloaded and stored in liquid nitrogen before tilt series collection.

All Cryo-ET data were collected on a Thermo Fisher Titan equipped with a 300kV cold field emission gun a Falcon 4i camera (ThermoFisher), and a Selectris X energy filter (Thermo Fisher), using SerialEM software (version 4.1.4). The microscope was set to nanoprobe mode with the energy filter slit set to 20 eV and an objective aperture of 100. Tilt series were acquired with a dose-symmetric scheme [102] from +70° to −50° with a 10° pretilt corresponding to the FIB milling angle, with 3° increments of collection at a magnification of 62,000X corresponding to a pixel size of 3.14 Ä, with a defocus range of 3-6 µm, with a total final dose of approximately 140 e^-^ /Å^2^. Frames were saved in EER format before motion and gain correction and subsequent tomogram reconstruction using AreTomo3 [103]. Final tomogram reconstruction was done at bin 4, with darkTol enabled to remove high-angle tilts with low contrast. Following reconstruction, tomograms were then denoised and missing-wedge corrected with IsoNet2 [104]. IsoNet2-corrected tomograms were then automatically segmented with MemBrain v2 [105]. Before manual segmentation and classification of major features in napari v0.4.19 (napari contributors, 2019). For visualization and movie and figure making, segmented and denoised tomograms were imported into ChimeraX [106].

### Promoter activation

U2OS cells were seeded at a density of 1E5 cells/mL in a 96-well opaque white plate (Costar, ref. 3610) and incubated overnight at 37 °C, 5% CO_2_. Bacterial strains harboring bioluminescent promoter fusion constructs were cultured overnight in LB liquid at 28 °C. Bacteria were washed in PBS and diluted in DMEM/FBS for an MOI of 10. The media in each well was replaced by 100 μL of the inoculum followed by plate centrifugation at 188 g for 5 min to synchronize infection and 30 min of incubation at 37°C, 5% CO_2_ for bacterial infection. Each well was then washed thrice and its content was replaced with culture media supplemented with Gen 25 μg/mL to eliminate extracellular bacteria. Wells containing media only were used as blanks. At each time point of interest, the bioluminescence of each well was measured using GlowMax® plate reader (Promega, ref. GM3000). The mean value obtained for the media only was subtracted from the value of each well. In addition, the mean value obtained for the pUC18R6KT-miniTn*7*-*luxCDABE* (vector without promoter) was also subtracted to the values obtained for the P*rplN* and P*psaA* constructs to remove background signal.

### Gentamicin protection assays

U2OS were seeded in 96-well flat bottom TPP® tissue culture plates (ref. 92096) at a density of 1E5 cell/mL. Plates were then incubated overnight at 37°C and 5% CO_2_. Bacterial strains were cultured overnight in LB broth. The day of infection, bacteria were washed in PBS and diluted to obtain an inoculum in DMEM/FBS for an MOI of 10. The media of each well was then replaced by 100 μL of the inoculum followed by centrifugation at 188 g for 5 min to synchronize the infection and 30 min of incubation at 37°C, 5% CO_2_. Each well was then washed thrice with culture media, and its content was replaced with media supplemented with Gen 25 μg/mL to eliminate extracellular bacteria. To quantify intracellular bacteria at the timepoint of interest, the media in each well was removed, and wells were washed thrice with DMEM/FBS to remove traces of Gen. Cells were then lysed with sterile distilled water. The content of each well was serially diluted and 10 μL of each dilution was plated in LB.

### Quantification of cell death

U2OS cells were seeded in 96-well flat bottom TPP® tissue culture plates (ref. 92096) at a density of 1E5 cell/mL and incubated overnight at 37°C and 5% CO_2_. Bacterial strains were cultured overnight in LB broth. The day of infection, bacteria were washed in PBS and an inoculum of each strain was prepared in DMEM/FBS to get a MOI of 10. The media in each well was then replaced by 100 μL of the inoculum followed by plate centrifugation at 188 g for 5 min to synchronize the infection and 30 min of incubation at 37°C, 5% CO_2_. Each well was then washed thrice with culture media and its content was replaced with DMEM without phenol red (ThermoFisher Scientific, ref. 11520556) supplemented with Gen 25 μg/mL to eliminate extracellular bacteria. To quantify cell death, release lactate dehydrogenase (LDH) was measured using the CytoTox 96 ® non-radioactive cytotoxicity assay (Promega, ref. G1780) following kit specifications. Absorbance at 490 nm was measured using the GlowMax® plate reader (Promega, ref. GM3000).

### Quantification of extracellular bacteria

U2OS were seeded in 96-well flat bottom TPP® tissue culture plates (ref. 92096) at a density of 1E5 cell/mL and incubated overnight at 37°C and 5% CO_2_. Bacterial strains were cultured overnight in LB. On the day of infection, bacteria were washed in PBS and diluted in DMEM/FBS to get an inoculum for an MOI of 10. The media in each well were then replaced by 100 μL of the inoculum, followed by centrifugation at 188 g for 5 min to synchronize the infection and 30 min of incubation at 37°C, 5% CO_2_. Each well was then washed thrice, and its content was replaced with DMEM/FBS supplemented with Gen 25 μg/mL to eliminate extracellular bacteria. To quantify the accumulation of extracellular bacteria (product of bacterial release, extracellular replication, and cell killing), each well was washed thrice with DMEM/FBS to remove traces of Gen 20 h post-infection and fresh media without antibiotic was added in each well. Every 2 h, the content of each well was plated in LB to numerate extracellular bacteria, and fresh media was added to the cells.

### Quantification of T3SS activity

To determine the activity *in vitro*, *Y. pseudotuberculosis* strains carrying the YopE-TEM reporter were grown overnight in LB/Kan liquid at 28°C with agitation. Overnight cultures were centrifuged, resuspended in PBS, and adjusted to an OD_600_ of 1. Aliquots (1 mL) were pelleted (5,000 rpm, 8 min) and resuspended in 10 mL of LB-MOX at pH 7 or pH 6 to an OD_600_ of 0.1. Cultures were distributed into 96-well deep-well plates (800 µL/well) and incubated at 37°C with agitation. At 24 h post-induction, the OD_600_ of each culture was recorded for normalization. A 1 mL aliquot was centrifuged twice (6,000 rpm, 3 min each), and 80 µL of the resulting supernatant was mixed with 20 µL of 1 mM nitrocefin (APEXBIO, ref. B6052) in PBS. Samples were incubated for 30 min at RT, protected from light, and absorbance at 486 nm was measured in the GlowMax® plate reader (Promega, ref. GM3000) to quantify the enzymatic activity of the YopE-TEM.

To determine the activity in cells, U2OS cells were seeded in 96-well flat bottom PhenoPlate at a density of 1E5 cell/mL and incubated overnight for 24 h at 37°C and 5% CO_2_. Bacterial strains harboring the YopE-TEM construct were cultured overnight in LB/Kan at 28°C. To measure injection from the extracellular space, 1 mL of overnight culture was pelleted, washed in PBS, and resuspended in LB-MOX pH 7 or pH 6 followed by incubation at 37°C for 2 h to induce T3SS activation. The overnight culture was kept as a control. Cells were treated with 1 μM of cytochalasin D diluted in DMEM/FBS 1 h before infection to inhibit actin polymerization and prevent bacterial internalization. Bacteria were then washed in PBS and diluted into DMEM/FBS containing cytochalasin D for an MOI of 10. The media of each well was replaced by 100 μL of the inoculum followed by plate centrifugation at 188 g for 5 min to synchronize the infection, and 30 min of incubation at 37°C, 5% CO_2_ until the time point of interest. To measure injection from the intracellular compartment, overnight-grown bacteria were washed in PBS and diluted in DMEM/FBS for an MOI of 10. The media of each well was replaced by 100 μL of the inoculum, followed by plate centrifugation at 188 g for 5 min to synchronize the infection and 30 min of incubation at 37°C, 5% CO_2_. Each well was then washed thrice, and its content was replaced with culture media supplemented with Gen 25 μg/mL to eliminate extracellular bacteria until the time point of interest.

To detect injection, the LiveBLAzer™ FRET-B/G Loading Kit with CCF4-AM (ThermoFisher Scientific, ref. K1095) was employed. A 6X CCF4-AM loading solution was freshly prepared by combining, per well, 0.16 μL CCF4-AM (1 mM stock; Invitrogen, K1095) with 1.08 μL of solution B (Invitrogen, K1036), 15.76 μL of 1X EM buffer (120 mM NaCl, 7 mM KCl, 1.8 mM CaCl_2_, 0.8 mM MgCl_2_, 5 mM glucose and 25 mM Hepes pH 7.3), 3 μL of probenecid (Sigma-Aldrich, 0.1 M), DRAQ5 (ThermoFisher Scientific, 62254, diluted 1/500). At 1h 30 min before readout (2 h p.i. and 24 h p.i. for extracellular and intracellular injection, respectively), 20 μL of 6X loading solution was added directly to each well, mixed by gentle pipetting, and plates were incubated for 1.5 h at 37°C protected from light.

After incubation, the content of each well was replaced with PBS containing 1 mM probenecid and imaged in the Revvity Opera Phenix® confocal spinning disk microscope (Revvity) using a 40x water immersion objective (numerical aperture of 1.1). For the CCF4-AM probe, excitation was performed at 405 nm with emission collection at 456 nm (blue, cleaved CCF4) and 522 nm (green, noncleaved). For DRAQ-5, excitation and emission were acquired at 640 nm and 706 nm, respectively. Cells were segmented in Signals IMageArtist 1.5.1 (Revvity) using an automatic script that segments nuclei based on DRAQ-5 staining, cytoplasm based on CCF4 green channel, and then calculates the ratio of 456 nm and 522 nm cytoplasmic signal per cell.

### Image analysis pipelines

#### Segmentation of Nanolive holotomography movies

For the Nanolive, cells and subcellular compartments were segmented from 2D maximum-intensity projections of the 3D refractive index (RI) stacks, using pre-trained published models [107]. Cells and nuclei were segmented with the corresponding U-Net [108] models. Each frame was divided into overlapping patches of 448 × 448 pixels (89.6 × 89.6 µm) with a 15% overlap, and each patch was processed independently by the two models. For nuclei, the U-Net probability map was binarized at a probability of 0.5 and, for cells, the probability map was retained. Patch-level predictions were then reassembled into full-frame images by weighted averaging. The reconstructed cell probability map was additionally filtered with a 5 × 5 pixel (1×1 µm) median filter to remove stitching artifacts. In contrast to the propagation-based approach used in the original study, individual cells and nuclei were resolved using the pre-trained Cellpose-SAM [109,110] model (Cellpose v4.0.8). Nuclei were first segmented by applying Cellpose-SAM directly to the reconstructed binary nuclear mask, using an object diameter of 130 pixels (26 µm). Nuclear instances smaller than 100 µm² were discarded as debris or incompletely segmented objects. Cell instances were then obtained from a two-channel composite image, in which the first channel contained the reconstructed cell probability map and the second contained the nuclear label image. Cellpose-SAM was applied to these composites with an object diameter of 260 pixels (52 µm) and with the number of dynamics iterations increased to 500 to accommodate the large, spread morphology of the cells. This procedure yielded, for each frame, a labeled image of cell instances together with the corresponding nuclear labels.

Infected cells were then tracked using Trackmate [111,112]. Since cells are highly deformable and change shape substantially between consecutive frames, tracking based on the cell outline proved unreliable. Nuclei, in contrast, are compact and displace comparatively little over the 20 min frame interval and were therefore used as the tracking objects. Nuclear labels were imported into TrackMate and linked across time with the LAP tracker with frame to frame linking of 15 µm, gap closing of 15 µm (maximum 5-frame gap), splitting of 15 µm, and with merging disabled. Tracks were then reviewed and corrected manually. Because tracking was performed on nuclei, each nuclear track was subsequently linked to the corresponding cell.

YCVs were segmented with a StarDist [113] model trained from scratch. Because YCVs are small at early time points and difficult to distinguish from other RI structures, the model was given two input channels: the RI and the bacterial fluorescence signal, which helps differentiate YCVs from other structures. Training data consisted of 100 annotated fields of 1036 × 1036 pixels (207 × 207 µm), in which vacuole outlines were first generated semi-automatically in QuPath [114] using the SAM 2 [115], then inspected and manually corrected. Each field was divided into patches of 148 × 148 pixels (29.6 × 29.6 µm), and patches containing no annotated vacuole, or in which an annotated vacuole retained less than 90% of its full-field area, were discarded. This yielded 2,049 patches, which were split 80/20 into training and validation sets. On the validation set, the model reached a precision of 0.92, a recall of 0.94, and an F1 score of 0.93 at an intersection-over-union threshold of 0.5.

The trained model was then applied to segment YCVs of all tracked cells. Segmentation results were then curated manually: for every analyzed cell and time point, the predicted vacuole outlines were inspected together with the corresponding cell and nuclear contours, and frames in which any of the three segmentations was incorrect were excluded from downstream analysis.

To delineate the region occupied by bacteria within each YCV from the RI image, the intensity within the YCV mask was rescaled to [0, 1] and smoothed with a Gaussian filter (σ = 0.5 pixels). The bacterial area was then segmented by local adaptive thresholding over a 13 × 13 pixel (2.6 × 2.6 µm) neighborhood. Noise was removed using diameter opening to discard objects smaller than 5 pixels (1 µm) in diameter. The number of bacteria per YCV was estimated from the segmented bacterial area divided by the mean area of a single bacterium under our imaging conditions (2 µm²). This value was estimated from the segmented masks of individually distinguishable bacteria at early time points after infection. Assuming exponential growth, the bacterial number evolves as

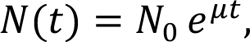

with *N*_0_ the estimated bacterial number at the start of the observation and *μ* the growth rate. Least-squares regression was used to estimate *μ*. The replication time was then calculated as

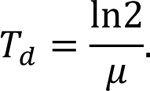

#### Mutant library screen

For the mutant library screen, images were analyzed with Cellpose-SAM [109,110] using a retrained model to segment YCVs. Cytoplasm, nuclei, bacteria, and vacuoles were segmented independently using appropriate fluorescent channels. Raw images were either downscaled to a resolution of 512×512px for cytoplasm and nuclei segmentation, whereas higher resolution (2160×2160px) was used for YCVs detection. Bacteria were segmented through a threshold-based method. Manual annotation of random YCVs present in forty images of infected cells (positive controls), coming from seven independent plates, was used to train the model before validation on ten images. Resulting segmentation masks were visually inspected and reannotated to consider true false positives and false negatives and calculate metrics. Illustration of the segmentation is shown in Figure S2.B. Cells were then reconstituted and associated with corresponding bacteria and YCVs, to calculate and extract various parameters per well (number of cells, percent of infection, mean number of YCVs per cell). For statistical analysis, the robust standardized mean difference (rSSMD) was calculated for each plate, following the approach described elsewhere [116]. Screen plates were designed to contain at least eight positive controls (C+, WT infected cells) and eight negative controls (C−, naive cells). rSSMD was calculated using the formula below, where x is the log_2_-transformed value for a given well, Median_ref is the median of the relevant reference control population, and MAD_C-_ and MAD_C+_ are the median absolute deviations of the negative and positive control populations, respectively.

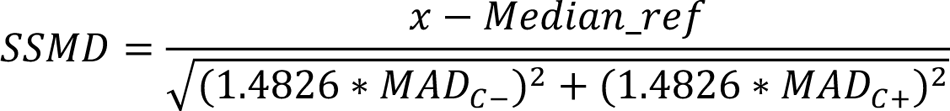

For the primary screen, mutants were tested in 57 independent 96-well plates. Plate acceptance was based on a quality control threshold of rSSMD ≥ 4.71 between C+ and C- for both percentage of infection and YCV/cell, ensuring adequate separation between controls on each plate. Plates not meeting this criterion (4 plates) were excluded from further analysis, leaving a total of 3845 mutants. Mutants were then filtered based on the number of cells (within the window ±4.71 rSSMD from the C+, indicating a similar cell number) to avoid any confounding factors due to a variable cell density, resulting in a set of 3163 mutants to be further analyzed. To identify strong hits corresponding to mutants impaired in vacuole biogenesis and still infecting similarly than the WT, hits were called based on two criteria: (i) a percentage of infection within ±4.71 rSSMD of the C+, and (ii) a number of YCV/cell ≤ 3 rSSMD relative to the C-. Identified candidates were retested in the confirmatory screen, consisting of at least three independent experiments with calibrated MOI 10. rSSMD was recalculated as described above. Candidates were validated as true hits when the median rSSMD across independent experiments fell within the defined threshold for the number of cells, percentage of infection, and number of YCV per cell.

### Conservation of the *psa* locus

A phylogenetic analysis was performed using the concatenated nucleotide sequences of the 500 genes of the cgMLST *Yersinia* (PMID: 31580794) with 374 isolates belonging to the 28 species of the Yersinia genus (PMID: 32853134), including the very recently described *Y. fenwicki* and *Y. antarctica* [1,117]. Concatenated sequences were aligned using MAFFT v7.467 and a maximum-likelihood phylogenetic reconstruction was performed using IQ-TREE v2.4.0 with ModelFinder to estimate the best variant of the General Time Reversible model [118,119]. The presence of the genes *inv* and genes belonging to the *myf* and *psa* operons was examined in the genomes of the 374 isolates with ABRicate v 1.0.1 (https://github.com/tseemann/abricate) by constructing a custom database that included the following reference genes: *psaC* (locus tag YPTB_RS07385), *psaB* (YPTB_RS07380), *psaA* (YPTB_RS07375), *psaF* (YPTB_RS07370), *psaE* (YPTB_RS07365) and *inv* (YPTB_RS09190) from the *Y. pseudotuberculosis* reference genome (strain IP32953, accession number NC_006155.1); *myfC* (locus tag YE_RS07380), *myfB* (YE_RS07375), *myfA* (YE_RS07370), *myfF* (YE_RS07365), *myfE* (YE_RS07360) and *inv* (YE_RS12815) from the *Y. enterocolitica* reference genome (strain 8081, accession number NC_008800.1). All searches were performed using the default thresholds of ≥ 80 % nucleotide identity and ≥ 80 % coverage. The distance between the *nfo* (YPTB_RS07390/YE_RS07385) and *fruA* (YPTB_RS07360/ YE_RS07355) genes, which flank the *psa*/*myf* operon, was estimated using gene coordinates obtained from ABRIcate on the same contig.

### SDS-Page and Western Blot

Protein samples were separated on a 4–12% polyacrylamide gel (Invitrogen, NP0322BOX) by electrophoresis (80 V for 10 min, then 100 V for 90 min) using Precision Plus Protein™ All Blue Standards (Bio-Rad) as molecular weight markers and MES buffer for migration. Proteins were transferred to a PVDF membrane (Invitrogen, IB401002) using the iBlot® Dry Blotting System (7 min, 20 V), and membranes were blocked overnight in TBS buffer containing 0.1% Tween 20 (TBS-T) and 5% milk at 4°C. Membrane loading was verified by staining the post-transfer gel with Imperial™ Protein Stain (Thermo Scientific). Membranes were cut based on the size of the protein of interest and incubated with primary antibodies (see Table S5) (rabbit α-PsaA, 1/700 or mouse α-GAPDH, 1/1000) diluted in TBS-T 1% milk for 1h at RT under agitation. Blots were washed thrice with TBS-T and then incubated with secondary antibodies (goat α-rabbit or goat α-mouse conjugated with horseradish peroxidase, 1/2000) diluted in TBS-T 1% milk for 1 h at RT under agitation. Membranes were then washed thrice with TBS-T. To reveal the bands, the membrane was incubated in 6 mL of Pierce^TM^ ECL Western Blotting substrate (Thermo Scientific, ref. 32209) for 5 min at RT. Chemiluminescence in the membrane was visualized by exposing the gel in the Amershan Imager 680 under automatic detection (GE Healthcare BioSciences Corp.).

### RNA isolation and sequencing

U2OS were seeded at a density of 1.5E5 cell/mL in a 6-well plate (2 mL per well) and incubated overnight at 37°C and 5% CO_2_. Bacterial strains were cultured overnight in LB. The day of infection, bacteria were washed in PBS and an inoculum of each strain was prepared in DMEM to get 6E6 CFU/mL and the media of each well was replaced with 500 μL of the inoculum (MOI 10). Plates were incubated for 1 h at 37°C, 5% CO_2_ for bacterial infection. Each well was then washed thrice and its content was replaced with culture media supplemented with Gen 25 μg/mL to eliminate extracellular bacteria. At 8 and 24 h post-infection, total RNA from epithelial cells infected with *Y. pseudotuberculosis* WT or Δ*psaA* was extracted using QIAzol lysis reagent (Qiagen) and purified using the RNeasy Mini Kit (Qiagen), with a DNAse digestion (Qiagen) incorporated in the protocol. cDNA libraries were prepared and sequenced on a NovaSeq X Plus platform using the Plasmidsaurus RNA-Seq service. RNA-seq reads were aligned to the human hg38 reference genome using STAR v2.7.11. Differential gene expression analysis was performed using edgeR v4.0.16, with lowly expressed genes filtered using the filterByExpr function with default parameters. Gene Ontology (GO) enrichment analyses were performed using the ClueGO app (version 2.5.3) in Cytoscape [120] (ref). The following parameters were applied: pathways with a nominal p-value ≤ 0.01; minimum and maximum GO levels of 3 and 8, respectively; a minimum GO group size of >1 and a minimum of 6 genes associated with a GO term. GO term enrichment was assessed using a hypergeometric test, with p-values<0.05 considered significant after Bonferroni correction.

### Ethics statement

To perform animal assays in compliance with French and European Regulations (EC Directive 86/609, French Law 2001-486 issued on 6 June 2001), mice were housed in the animal facility of the Institut Pasteur (accredited by the French Ministry of Agriculture, B 75 15-01, issued on May 22nd, 2008). In particular, the protocol used in this study was approved by the Institut Pasteur CHSCT (no. 18 261) and the French Ministry of Research (no. CETEA 2018-0074).

### Histology in infected mice

Female 7-week-old C57BL/6J (Charles River, ref. 632C57BL/6J) mice were left for acclimatization to the animal facility for one week prior to infection and were trained to feed on bread to infect them following a bread-feeding model described elsewhere [121]. Bacteria were grown overnight in LB broth under agitation at 28°C and the next day plated in LB agar plates incubated overnight at 28°C. From the agar plate, bacteria were resuspended in PBS to reach an infective dose of 1E9 CFU in 20 μL. At 6 h p.i., mice were euthanized by cervical dislocation and the cecum and small intestine were collected without conjunctive tissue, washed in 20 mL of ice-cold PBS and fixed in 10 mL PBS containing 4% PFA. Small intestines and cecum were opened and pinned onto a 4% agarose pad and immersed in 4% PFA PBS overnight at 4 °C. Then samples were washed 3 times in PBS. Cecum was analyzed with the whole-mount technique, allowing observation without the need for cutting. Small intestine was embedded in 4% agarose and sectioned into 70-μm-thick slices using a vibratome. Samples were washed in PBS, then incubated at RT for 2 h in blocking-permeabilization solution (3% BSA and 0.4% Triton X-100 in PBS). Tissues were then labelled (see Table S5) with either the α-mouse LAMP-1 (1/500) or α-Psa (1/500) primary antibodies overnight at 4 °C in mild blocking conditions (3% BSA and 0.4% Triton X-100 in PBS), washed in PBS, and then incubated with secondary antibodies (Alexa 488, 1/100), Hoechst-3342 (1/1000), and Phalloidin-Alexa 647 (1/1000) when indicated for 2 h at RT. Small intestine sections were washed in PBS and then mounted on glass slides under coverslips in mounting medium. The slides were left in darkness overnight before observation under a Zeiss LSM900 or LM710 microscope and acquisition with the ZEN software.

### Statistical analysis and image processing

Unless indicated otherwise, graphs and statistical analyses were performed in Graph Pad Prism 10.4.2 and images were processed using Fiji v1.54p.

---

**Figure S1.**
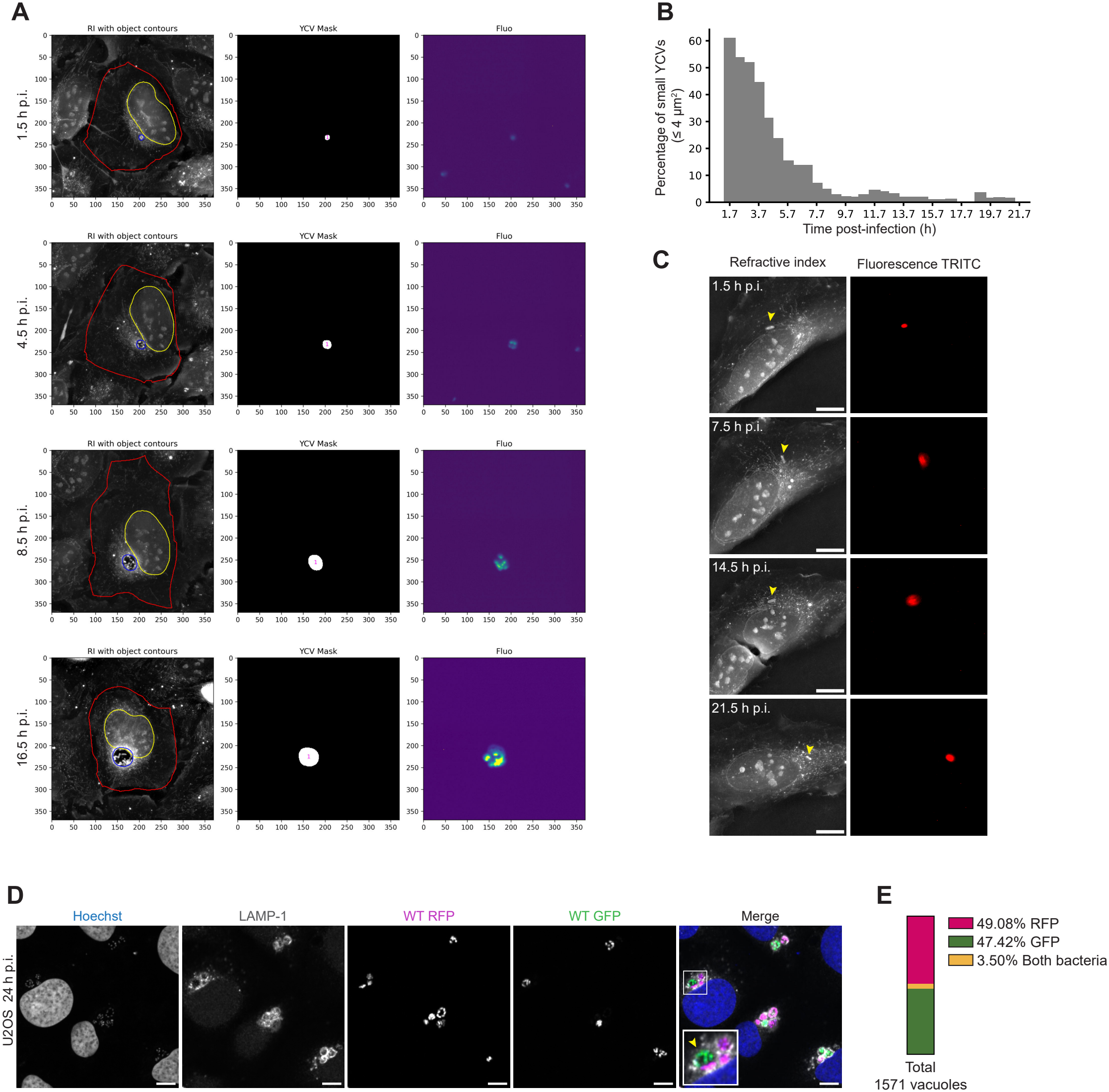
Automated segmentation of YCVs, characterization of the non-enlargement phenotype, and assessment of vacuole fusion. Related to Figure 1. (A) Representative images of the in-house trained model for YCV segmentation in Nanolive at different time points (1.5, 4.5, 8.5, and 16.5 h p.i.). On the left, the refractive index (RI) acquired image together with the nuclei (yellow) and cytoplasm (red) masks. In the middle, the predicted YCV mask. On the right, the acquired fluorescent channel (TRITC) depicting bacteria, used for YCV segmentation. Scale bar: 10 µm. (B) Proportion of YCVs ≤ 4 µm^2^ over time. Percentages were calculated among all the YCVs detected by the trained segmentation model on 38 cell tracks from two independent experiments. As observed, while at the beginning of infection (∼1.5 h) 60% of the YCVs are ≤ 4 µm^2^, this value drops to 2.91% at 11.5 h and 1.69% at 21.5 h, suggesting that the population that does not enlarge the vacuole is a minority. (C) Example time lapses of intracellular bacteria that retain fluorescence and seem to persist at the intracellular level without enlarging the vacuole. (D) Representative images of U2OS coinfected with the WT strain expressing either RFP or GFP. The yellow arrow indicates the presence of a vacuole with both GFP and RFP bacteria. Scale bar: 10 µm. (E) Quantification of the percentage of YCVs harboring RFP, GFP, or both bacterial populations. Values were calculated based on manual counting of 1571 vacuoles from two independent experiments.

**Figure S2.**
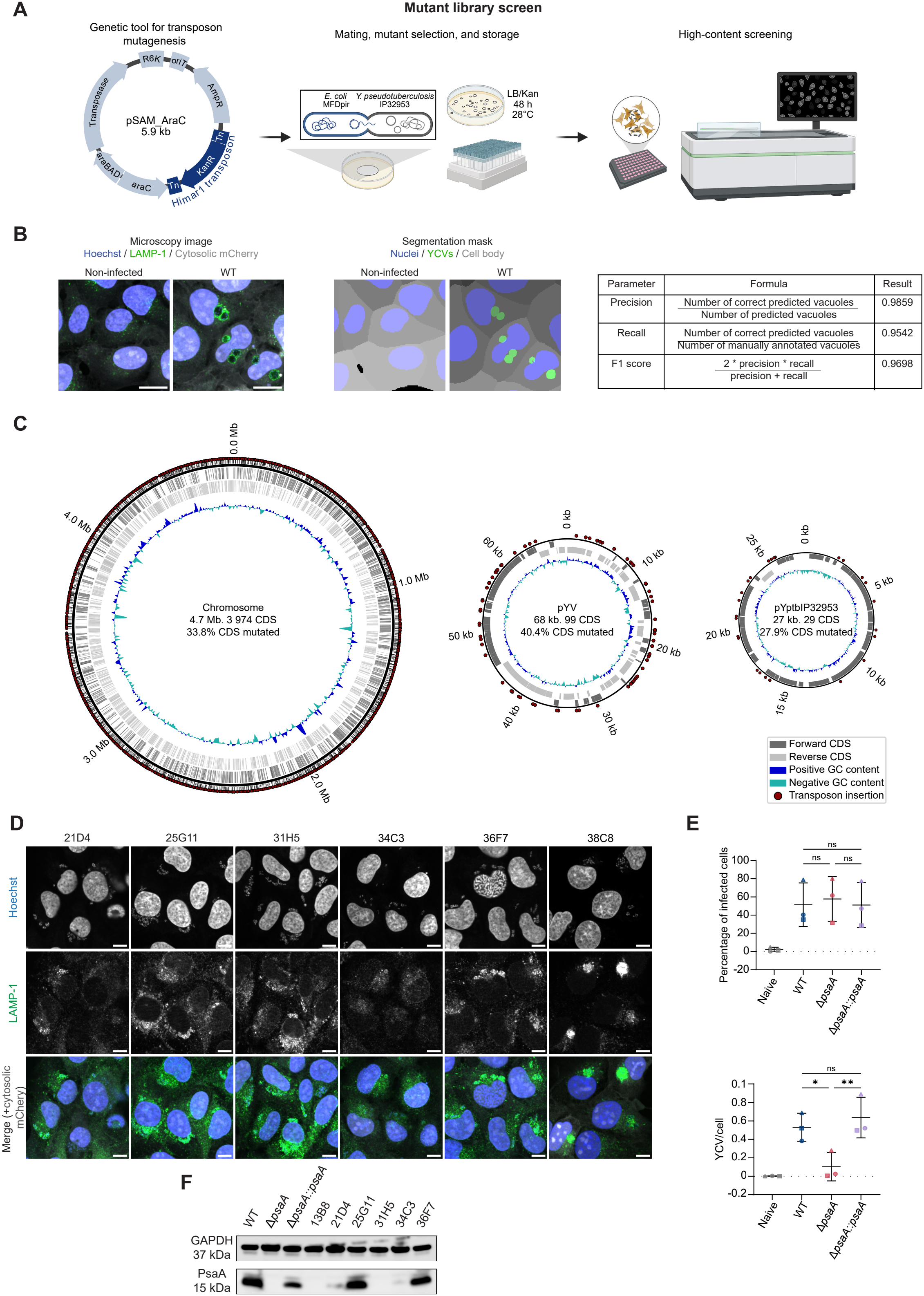
Transposon mutant screen and validation of Psa as the bacterial factor driving YCV enlargement. Related to Figure 2. (A) Schematic representation of the performed mutant library screen. A Himar*1* transposon library was generated in *Y. pseudotuberculosis* by random mutagenesis, using the pSAM_AraC plasmid delivered by conjugation. Mutants were selected based on kanamycin resistance, stored, sequenced to map the insertion sites, and screened for their capacity to infect U2OS mCherry cells and form YCVs in the Opera Phenix high-content confocal microscope. (B) Cellpose-based image analysis pipeline used to assess infection capacity and YCV formation. Representative microscopy images of non-infected or WT-infected U2OS cells at 24 h p.i. are shown next to their corresponding segmentation masks. Model performance was evaluated on ten test images, after visual re-inspection of the masks, by calculating precision, recall, and F1 score. (C) Distribution of transposon insertions across the *Y. pseudotuberculosis* genome. The insertion sites of 2,968 mutants (red dots) were identified by sequencing and mapped along the chromosome, the pYV plasmid, and the cryptic plasmid pYptb32953, covering 33.89% of the CDS in the genome. (D) Representative images of the vacuole phenotype of the remaining validated hits from the confirmatory screen at 24 h p.i. in U2OS mCherry cells. Scale bar, 10 µm. Brightness and contrast were adjusted identically across all images in this panel and in Figure 2D for comparison. (E) Quantification of the percentage of infected cells and YCV/cell determined by the Cellpose-based script for the WT, Δ*psaA*, and Δ*psaA::psaA* at 24 h p.i. in U2OS mCherry. Values represent the mean ± SD of three independent experiments. The value of naïve cells is given as a reference. Data were analyzed by one-way repeated-measures ANOVA, matched by independent experiment, followed by Tukey’s multiple comparisons test between strains (ns: p > 0.05; *: p ≤ 0.05; **: p ≤ 0.01; ***: p ≤ 0.001; ****: p ≤ 0.0001). (F) Western blot detecting PsaA in the WT, Δ*psaA*, and Δ*psaA*::*psaA*, and mutant library hits related to the *psa* locus and *dsbA* after overnight growth in LB at pH 6 and 37°C.

**Figure S3.**
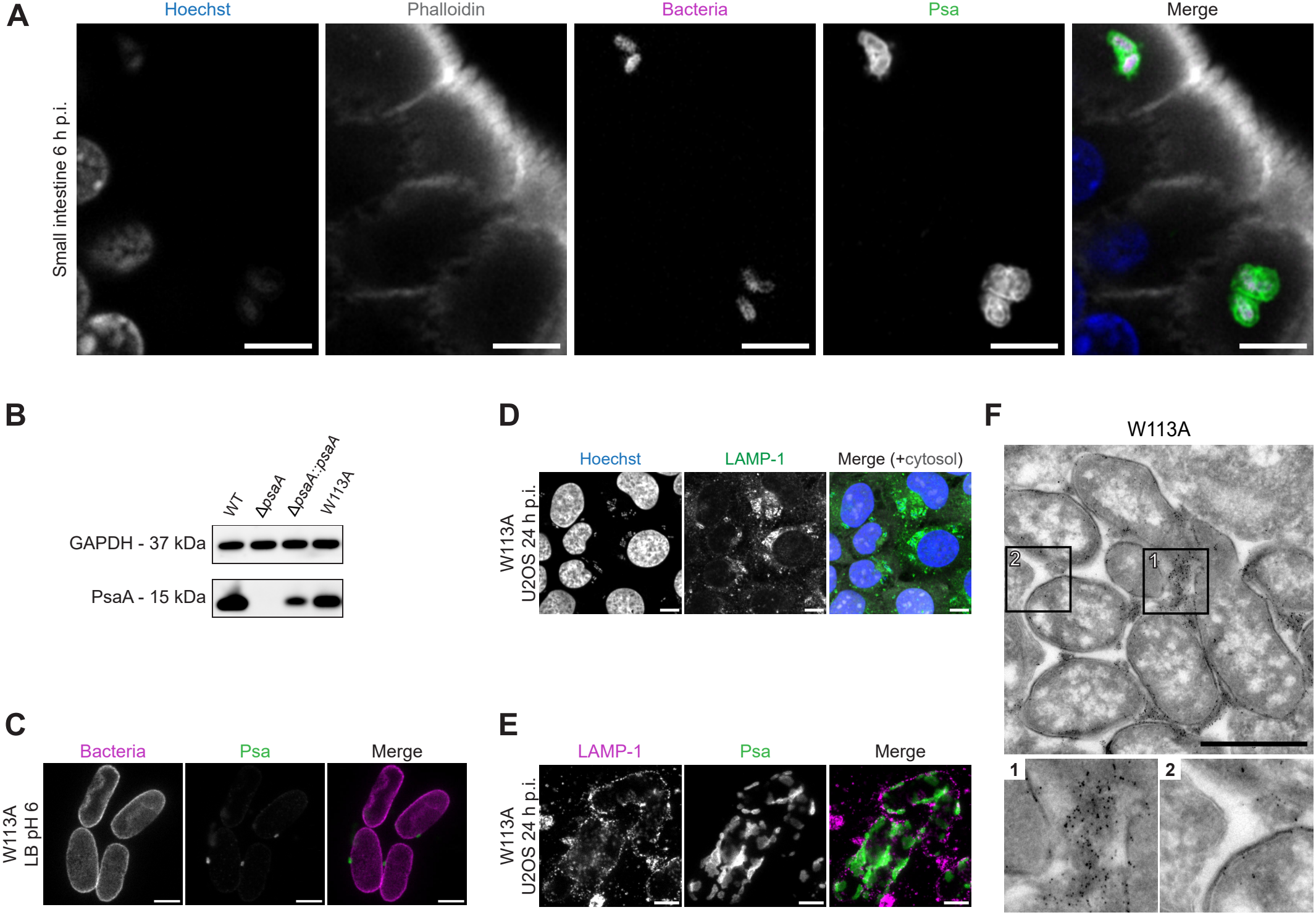
Psa can also be detected at the YCV *in vivo* and requires polymerization for its membrane localization and vacuole enlargement. Related to Figure 3. (A) Representative images of Psa expression by intracellular bacteria in the intestinal tissue of C57BL/6J mice 6 h p.i. Scale bar: 5 µm. (B) Western blot for PsaA detection in the point mutant W113A after overnight growth in LB at pH 6 and 37 °C. (C) Representative images of Psa at the bacterial surface of the point mutant after growth in LB at pH 6 and 37 °C for 5 h. Scale bar: 1 µm. (D) Representative images of U2OS infected with the point mutant at 24 h p.i. Scale bar: 10 µm. (E) Representative images of STED of U2OS infected with the W113A point mutant at 24 h p.i. Scale bar: 1 µm. (F) Representative images of immunogold of U2OS infected with the W113A point mutant at 24 h p.i. Scale bar: 1 µm. Brightness and contrast were adjusted identically across all images within each panel for proper visualization and comparison.

**Figure S4.**
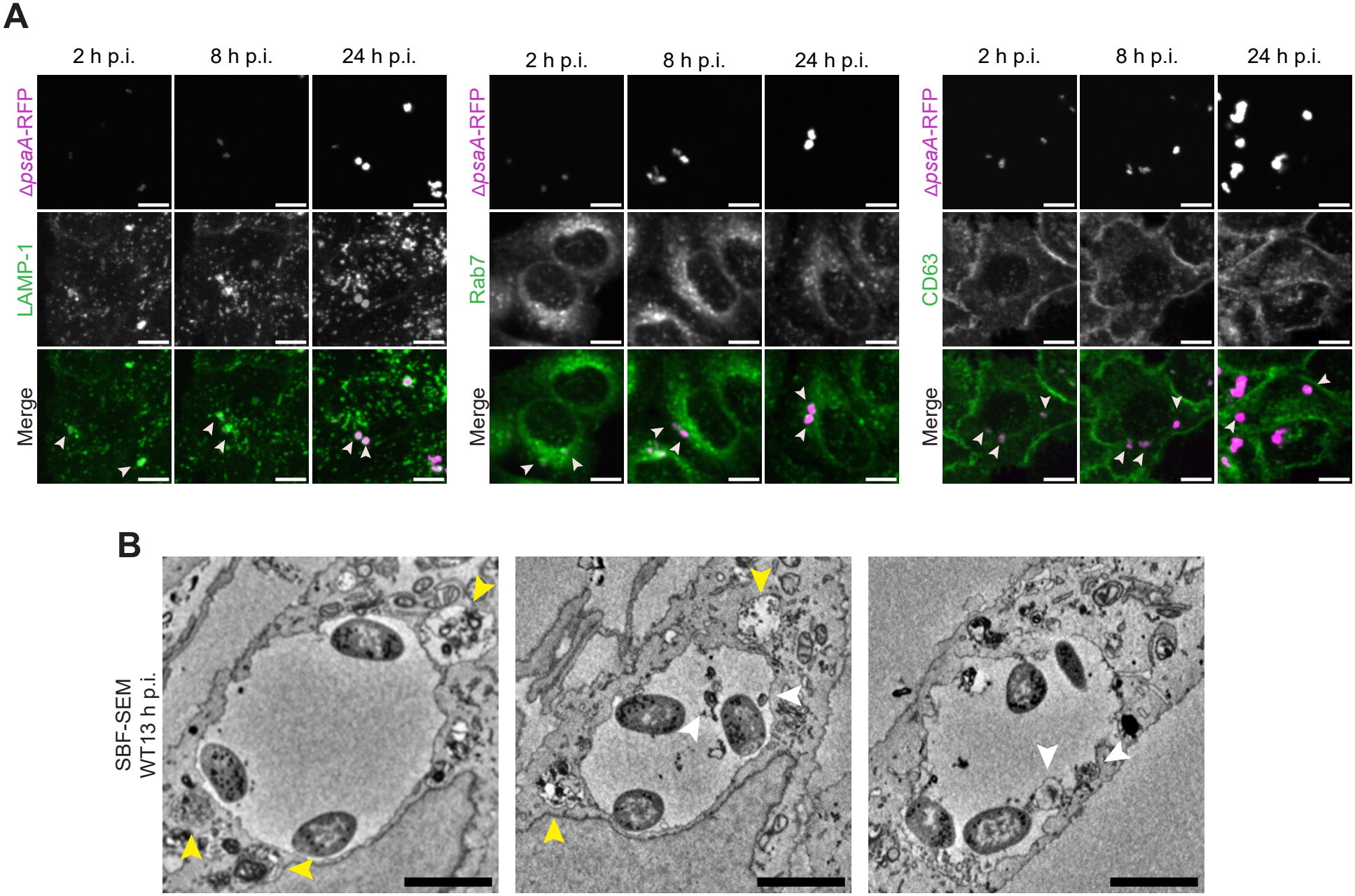
Endosomal marker acquisition by the Δ*psaA* vacuole and ultrastructure of the YCV environment. Related to Figure 4. (A) Representative images of Δ*psaA*-infected HeLa cells stably expressing LAMP-1, Rab7, and CD63-GFP for marker recruitment to the YCV at different time points. Brightness and contrast were adjusted independently for each marker for visualization and are the same as in Figure 1.D for comparison. Scale bar: 10 µm. (B) Representative SBF-SEM images of U2OS cells infected with the WT strain at 13 h p.i. Yellow arrowheads indicate host compartments in close proximity to the YCV; white arrowheads indicate potential vesicular material within the YCV lumen. Scale bars: 2 µm.

**Figure S5.**
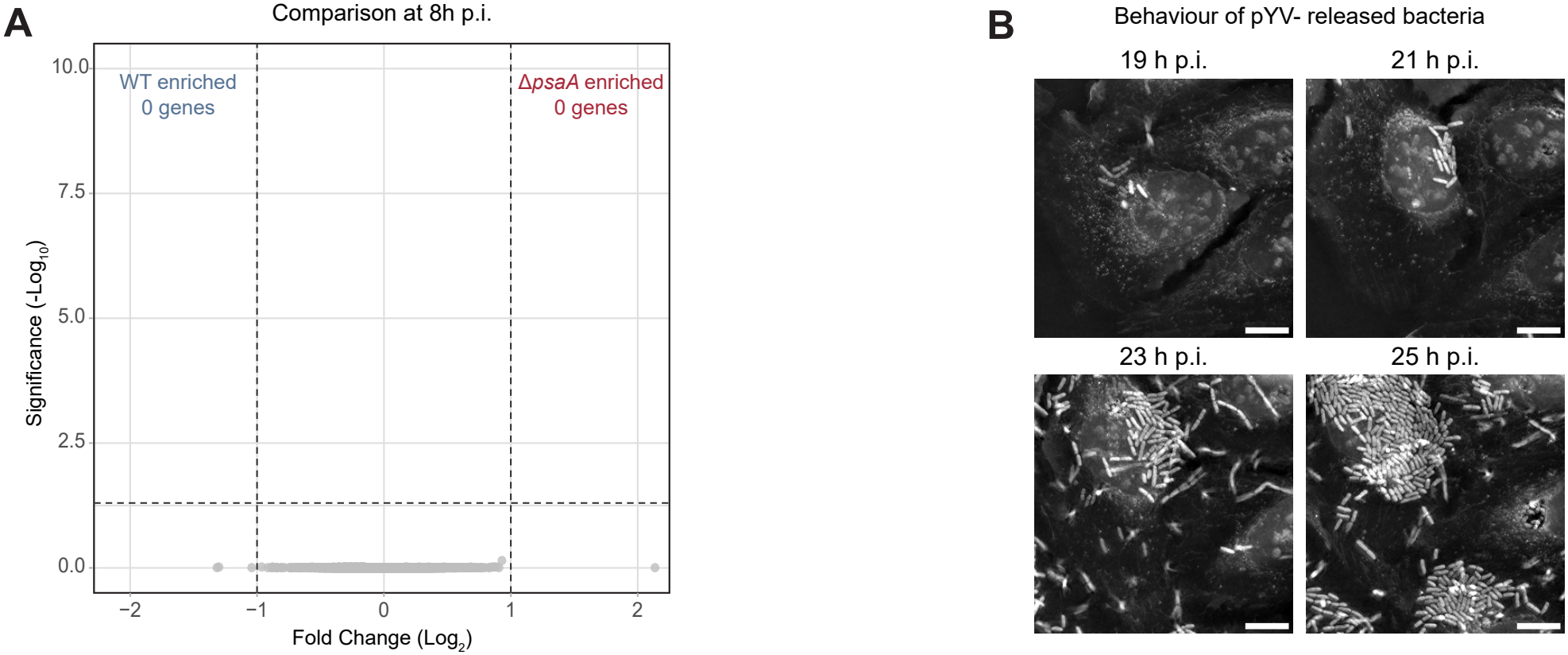
Host transcriptional response at 8 h p.i. and behavior of released pYV-cured strain. Related to Figure 5. (A) Volcano plot of the host transcriptional response comparing WT versus Δ*psaA*-infected U2OS cells at 8 h p.i. (RNA-seq, n = 4 biological replicates). No genes met the thresholds for differential expression (|log_2_FC|>1 and adjusted *p*<0.05) at this earlier timepoint. (B) Representative Nanolive time-lapse images of the pYV-cured WT strain after removing gentamicin at 4 h p.i., showing the absence of extracellular killing of neighboring cells at late time points. Scale bar 10 µm.

**Figure S6.**
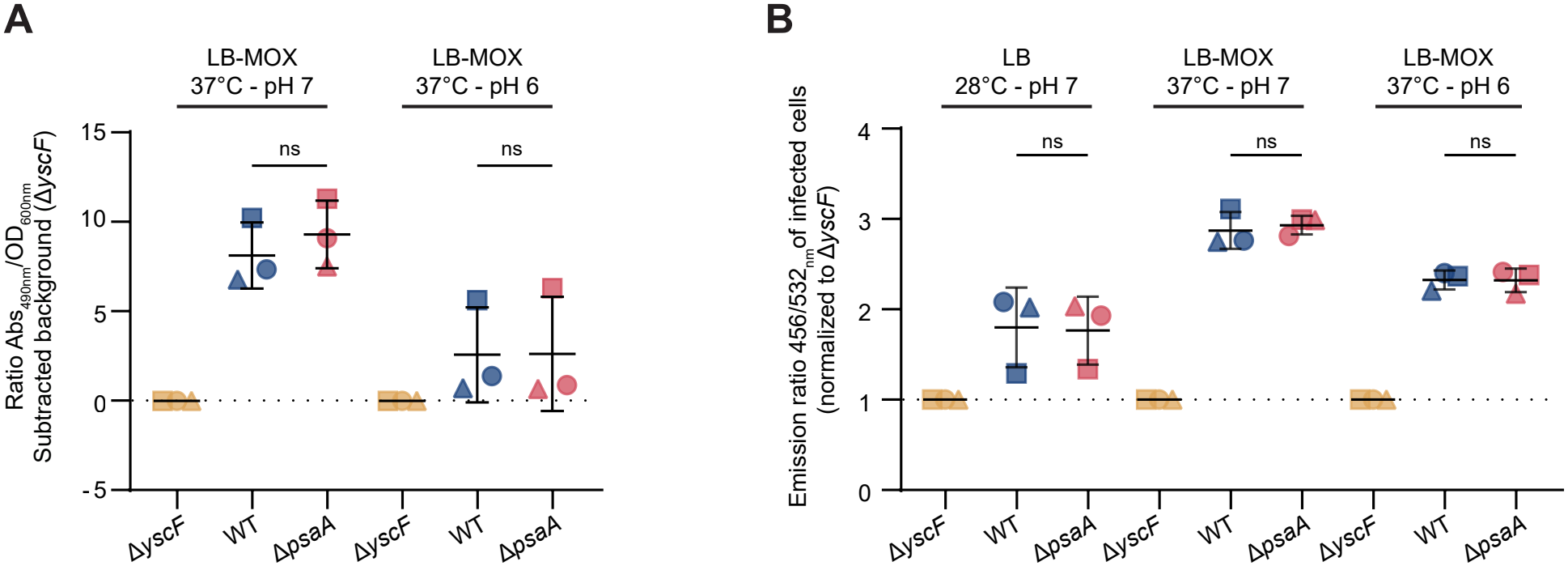
Psa does not contribute to T3SS-mediated injection in broth or during extracellular contact with host cells. Related to Figure 6. (A) Nitrocefin assay measuring YopE–TEM translocation after 24 h of growth in LB-MOX at 37 °C, pH 7 or pH 6. Plotted values correspond to the mean ± SD of three independent experiments. Paired t-tests were performed between WT and Δ*psaA* for each culture condition (ns: p > 0.05). (B) Quantification of the CCF4 456/532 nm emission ratio in infected cells at 2 h p.i., normalised to the Δ*yscF* negative control. Bacteria were pre-cultured under the conditions indicated. Plotted values correspond to the mean ± SD of three independent experiments. Paired t-tests were performed between WT and Δ*psaA* for each condition (ns: p > 0.05).

## SUPPLEMENTAL TABLES

**Table S1.**
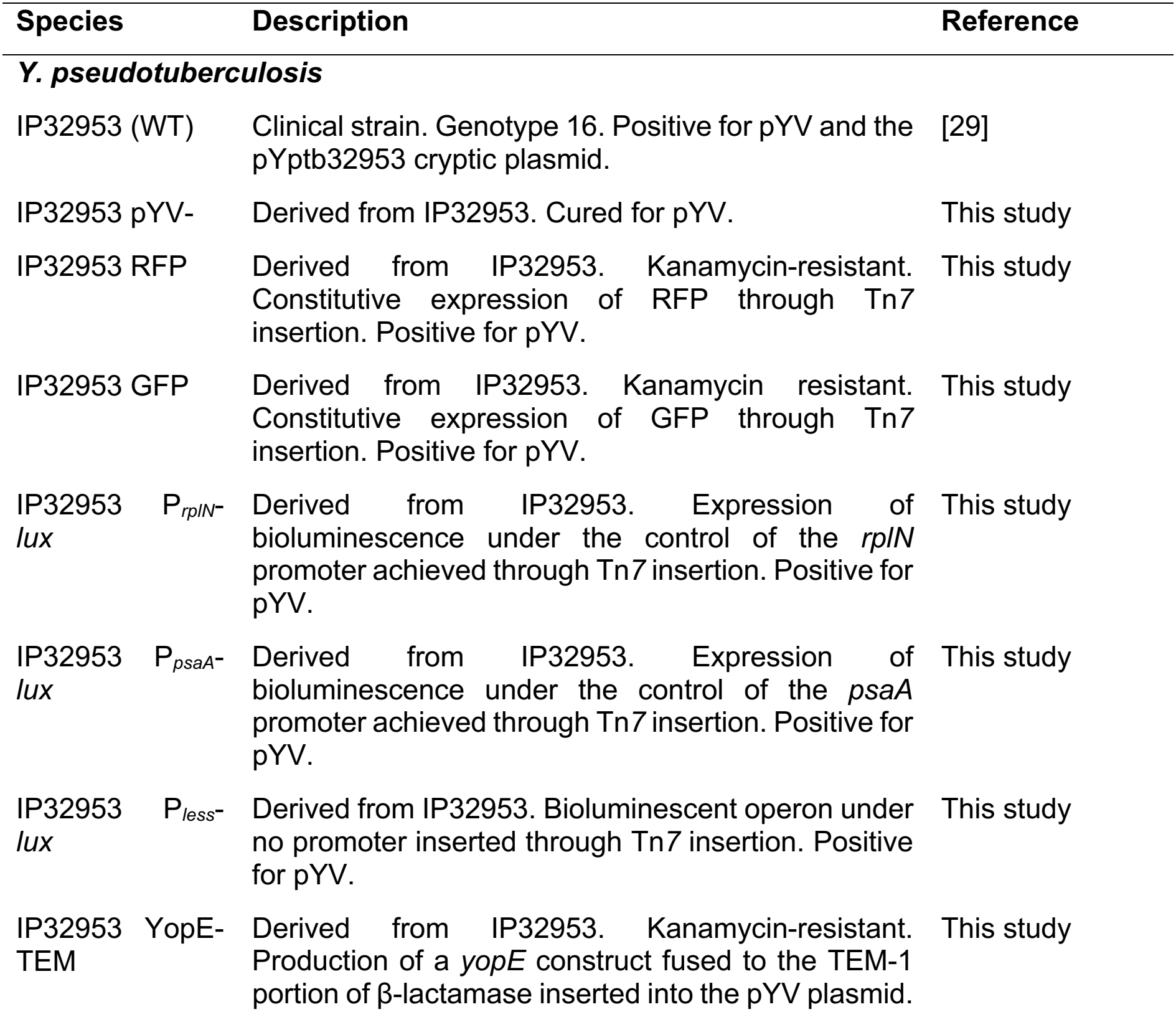
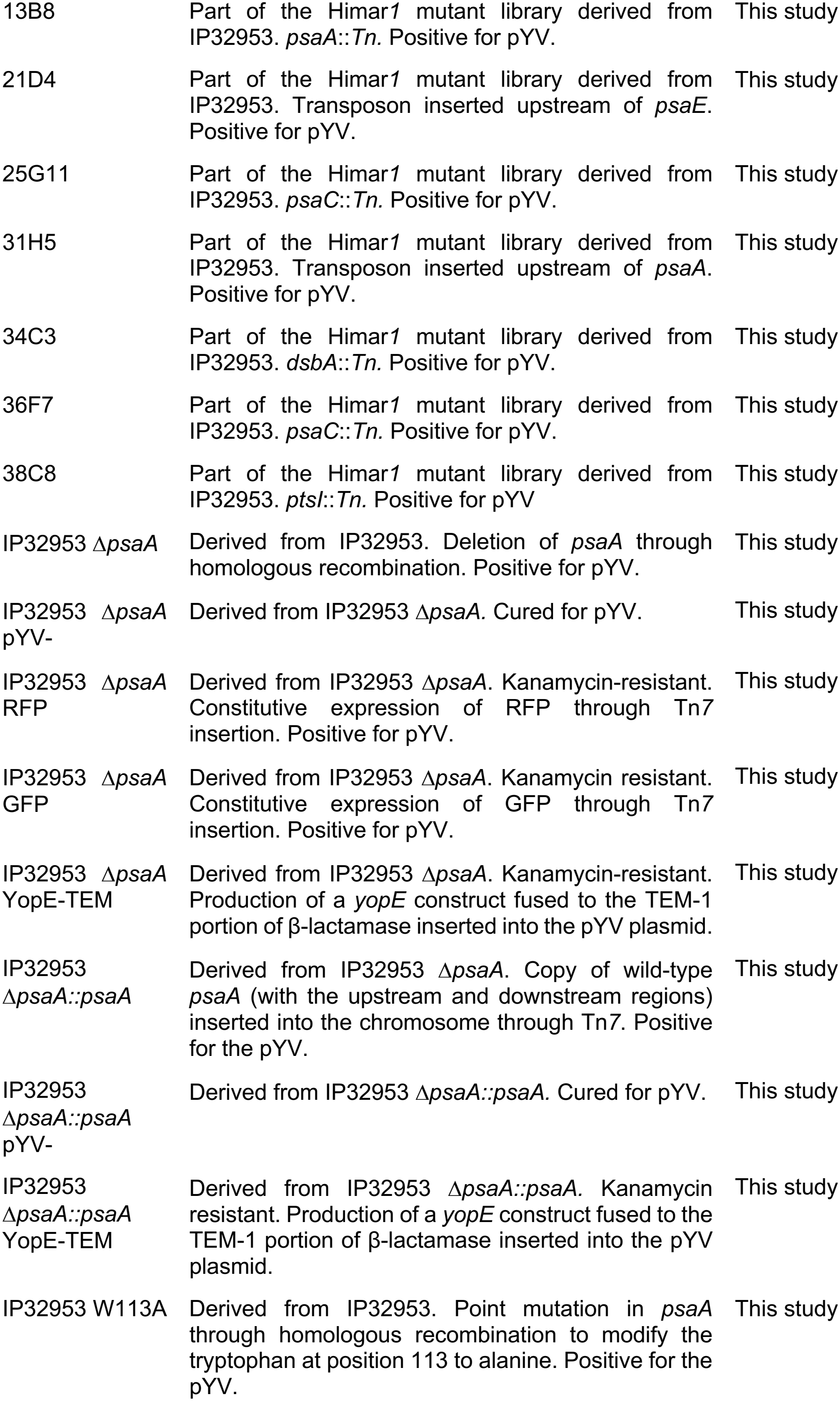
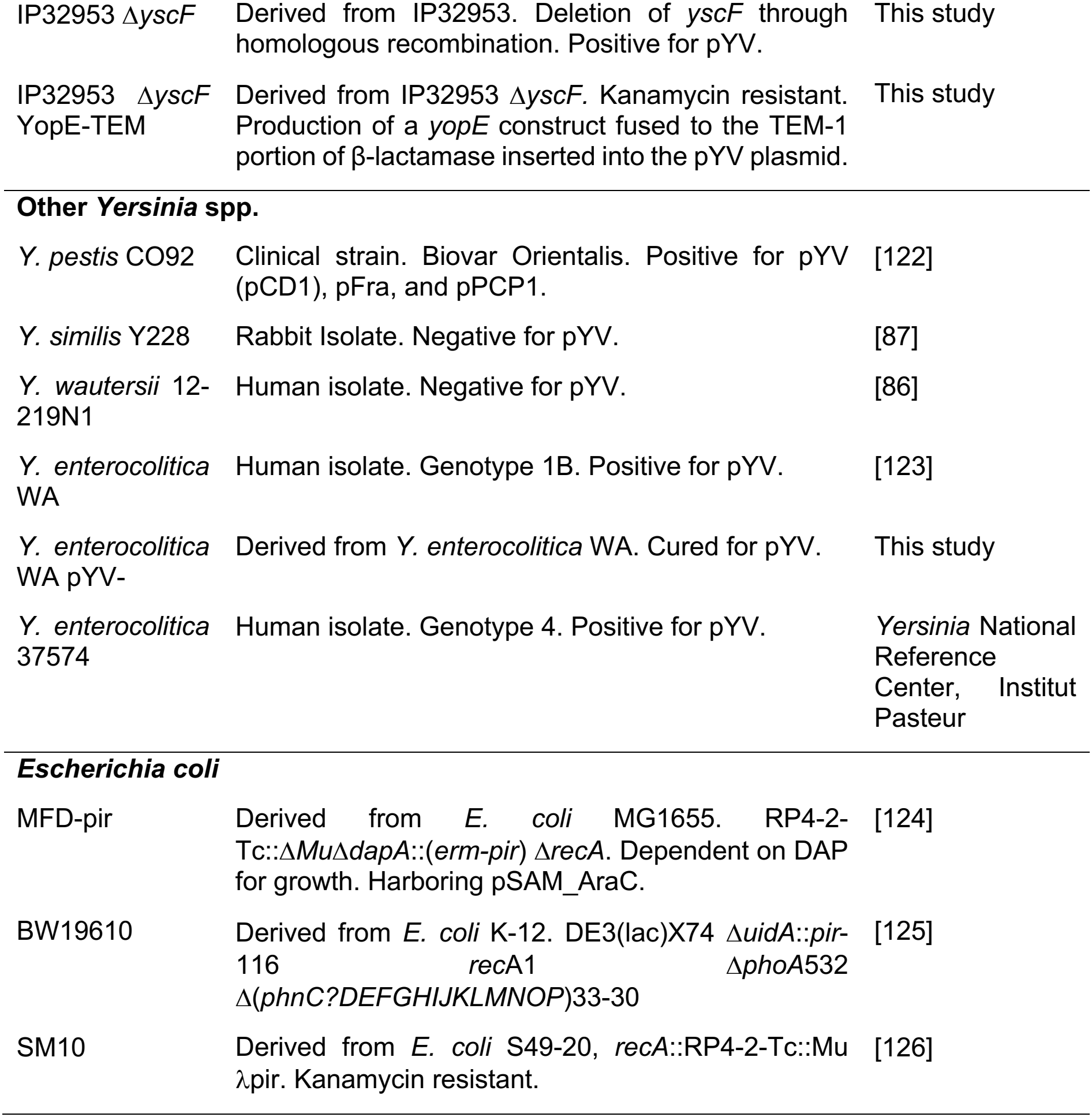
Bacterial strains used in this study.

| **Species** | **Description** | **Reference** |
|---|---|---|
| ***Y. pseudotuberculosis*** |  |  |
| IP32953 (WT) | Clinical strain. Genotype 16. Positive for pYV and the pYptb32953 cryptic plasmid. | [29] |
| IP32953 pYV- | Derived from IP32953. Cured for pYV. | This study |
| IP32953 RFP | Derived from IP32953. Kanamycin-resistant. Constitutive expression of RFP through Tn*7* insertion. Positive for pYV. | This study |
| IP32953 GFP | Derived from IP32953. Kanamycin resistant. Constitutive expression of GFP through Tn*7* insertion. Positive for pYV. | This study |
| IP32953 P<sub>*rplN*</sub>-*lux* | Derived from IP32953. Expression of bioluminescence under the control of the *rplN* promoter achieved through Tn*7* insertion. Positive for pYV. | This study |
| IP32953 P<sub>*psaA*</sub>-*lux* | Derived from IP32953. Expression of bioluminescence under the control of the *psaA* promoter achieved through Tn*7* insertion. Positive for pYV. | This study |
| IP32953 P<sub>*less*</sub>-*lux* | Derived from IP32953. Bioluminescent operon under no promoter inserted through Tn*7* insertion. Positive for pYV. | This study |
| IP32953 YopE-TEM | Derived from IP32953. Kanamycin-resistant. Production of a *yopE* construct fused to the TEM-1 portion of β-lactamase inserted into the pYV plasmid. | This study |
| 13B8 | Part of the Himar*1* mutant library derived from IP32953. *psaA*::*Tn.* Positive for pYV. | This study |
| 21D4 | Part of the Himar*1* mutant library derived from IP32953. Transposon inserted upstream of *psaE*. Positive for pYV. | This study |
| 25G11 | Part of the Himar*1* mutant library derived from IP32953. *psaC*::*Tn.* Positive for pYV. | This study |
| 31H5 | Part of the Himar*1* mutant library derived from IP32953. Transposon inserted upstream of *psaA*. Positive for pYV. | This study |
| 34C3 | Part of the Himar*1* mutant library derived from IP32953. *dsbA*::*Tn.* Positive for pYV. | This study |
| 36F7 | Part of the Himar*1* mutant library derived from IP32953. *psaC*::*Tn.* Positive for pYV. | This study |
| 38C8 | Part of the Himar*1* mutant library derived from IP32953. *ptsI*::*Tn.* Positive for pYV | This study |
| IP32953 Δ*psaA* | Derived from IP32953. Deletion of *psaA* through homologous recombination. Positive for pYV. | This study |
| IP32953 Δ*psaA* pYV- | Derived from IP32953 Δ*psaA.* Cured for pYV. | This study |
| IP32953 Δ*psaA* RFP | Derived from IP32953 Δ*psaA*. Kanamycin-resistant. Constitutive expression of RFP through Tn*7* insertion. Positive for pYV. | This study |
| IP32953 Δ*psaA* GFP | Derived from IP32953 Δ*psaA*. Kanamycin resistant. Constitutive expression of GFP through Tn*7* insertion. Positive for pYV. | This study |
| IP32953 Δ*psaA* YopE-TEM | Derived from IP32953 Δ*psaA*. Kanamycin-resistant. Production of a *yopE* construct fused to the TEM-1 portion of β-lactamase inserted into the pYV plasmid. | This study |
| IP32953 Δ*psaA::psaA* | Derived from IP32953 Δ*psaA*. Copy of wild-type *psaA* (with the upstream and downstream regions) inserted into the chromosome through Tn*7*. Positive for the pYV. | This study |
| IP32953 Δ*psaA::psaA* pYV- | Derived from IP32953 Δ*psaA::psaA.* Cured for pYV. | This study |
| IP32953 Δ*psaA::psaA* YopE-TEM | Derived from IP32953 Δ*psaA::psaA.* Kanamycin resistant. Production of a *yopE* construct fused to the TEM-1 portion of β-lactamase inserted into the pYV plasmid. | This study |
| IP32953 W113A | Derived from IP32953. Point mutation in *psaA* through homologous recombination to modify the tryptophan at position 113 to alanine. Positive for the pYV. | This study |
| IP32953 Δ*yscF* | Derived from IP32953. Deletion of *yscF* through homologous recombination. Positive for pYV. | This study |
| IP32953 Δ*yscF* YopE-TEM | Derived from IP32953 Δ*yscF.* Kanamycin resistant. Production of a *yopE* construct fused to the TEM-1 portion of β-lactamase inserted into the pYV plasmid. | This study |
| **Other *Yersinia* spp.** |  |  |
| *Y. pestis* CO92 | Clinical strain. Biovar Orientalis. Positive for pYV (pCD1), pFra, and pPCP1. | [122] |
| *Y. similis* Y228 | Rabbit Isolate. Negative for pYV. | [87] |
| *Y. wautersii* 12-219N1 | Human isolate. Negative for pYV. | [86] |
| *Y. enterocolitica* WA | Human isolate. Genotype 1B. Positive for pYV. | [123] |
| *Y. enterocolitica* WA pYV- | Derived from *Y. enterocolitica* WA. Cured for pYV. | This study |
| *Y. enterocolitica* 37574 | Human isolate. Genotype 4. Positive for pYV. | *Yersinia* National Reference Center, Institut Pasteur |
| ***Escherichia coli*** |  |  |
| MFD-pir | Derived from *E. coli* MG1655. RP4-2-Tc::Δ*Mu*Δ*dapA*::(*erm-pir*) Δ*recA*. Dependent on DAP for growth. Harboring pSAM_AraC. | [124] |
| BW19610 | Derived from *E. coli* K-12. DE3(lac)X74 Δ*uidA*::*pir*-116 *rec*A1 Δ*phoA*532 Δ(*phnC?DEFGHIJKLMNOP*)33-30 | [125] |
| SM10 | Derived from *E. coli* S49-20, *recA*::RP4-2-Tc::Mu λpir. Kanamycin resistant. | [126] |

**Table S2.** Cell lines used in this study.

| **Name** | **Description** | **Reference** |
|---|---|---|
| U2OS | Human osteosarcoma cell line derived from the tibial bone of a 15-year-old female. | ATCC HTB-96 |
| U2OS mCherry | U2OS cells transfected with the pLVX plasmid encoding mCherry and selected by culture in puromycin. | Gift from M. Bonazzi |
| HeLa | Human cervical carcinoma cell line derived from a 31-year-old female. | ATCC CCL-2 |
| HeLa-LAMP-1-mGFP | HeLa cells endogenously tagged to express LAMP-1-mGFP by CRISPR knock-in. | Gift from V. Stévenin [127] |
| HeLa-Rab7-mGFP | HeLa cells endogenously tagged to express Rab7-mGFP by CRISPR knock-in. | Gift from V. Stévenin |
| HeLa-CD63-mGFP | HeLa cells endogenously tagged to express CD63-mGFP by CRISPR knock-in. | Gift from V. Stévenin |

**Table S3.** Plasmids used in this study.

| **Plasmid** | **Description** | **Reference** |
|---|---|---|
| pSAM-AraC | R6Kγ origin of pir dependent replication. Resistance to carbenicillin (in plasmid) and kanamycin (inside Himar*1* transposon). Encodes the transposase under an arabinose-induced promoter. Non-replicative in *Yersinia*. | [90] |
| pUC18R6KT-miniTn*7-*Km | R6Kγ origin of pir dependent replication. Resistance to carbenicillin (in plasmid) and kanamycin (inside mini-Tn*7* transposon). Kanamycin cassette is flanked by FRT sites for excision if required. Non replicative in *Yersinia*. | [95] |
| pTNS2 | R6Kγ origin of pir dependent replication. Encodes the transposase required for miniTn*7* insertion. Resistance to carbenicillin. Non replicative in *Yersinia*. | [95] |
| pFLP3 | pro1600 origin of replication. Flp recombinase expression vector for cassette excision based on FRT sites. Resistance to chloramphenicol. Contains the sucrose counterselection marker *sacB*. | [95] |
| pUC18R6KT-miniTn*7*-RFP | Derived from pUC18R6KT-miniTn*7-*Km. Encodes two RFP under the *cysZK Yersinia* promoters inside the miniTn*7*. | [96] |
| pUC18R6KT-miniTn*7-*GFP | Derived from pUC18R6KT-miniTn*7-*Km. Encodes GFP under an IPTG promoter inside the miniTn*7*, with leakage under non-inducible conditions. | Gift from Christophe Beloin. [95] |
| pUC18R6KT-miniTn*7-luxCDABE* | Derived from pUC18R6KT-mini*Tn7-*Km. Encodes *luxCDABE* operon under no promoter inside the miniTn*7*. | [97] |
| pUC18R6KT-miniTn*7*-P*rplN*-*luxCDABE* | Derived from pUC18R6KT-mini*Tn7-*Km. Encodes the *luxCDABE* operon under the *rplN Yersinia* promoter inside the miniTn*7*. | [97] |
| pUC18R6KT-miniTn*7*-P*psaA*-*luxCDABE* | Derived from pUC18R6KT-mini*Tn7-*Km. Encodes the *luxCDABE* operon under the *psaA* promoter inside the miniTn*7*. | This study |
| pCVD442 | R6Kγ origin of pir dependent replication. Resistance to carbenicillin (in plasmid). Contains the sucrose counterselection marker *sacB*. Non-replicative in *Yersinia*. | [94] |
| pCVD442-up-down-*psaA* | Derived from pCVD442. Contains the 591 bp upstream and 485 bp downstream of *psaA,* cloned into SalI/SphI and SphI/SmaI, respectively. | This study |
| pCVD442-up-down-*yscF* | Derived from pCVD442. Contains the 530 bp upstream and the last 4 nucleotides plus 504 bp downstream of *yscF.* Cloned by Gibson Assembly. | This study |
| pCVD442-W113A | Derived from pCVD442. Contains *psaA* with a point mutation to change the tryptophan at position 113 for an alanine. Cloned into SalI/SmaI. | This study |
| pUC18R6KT-miniTn*7*-*psaA* | Derived from pUC18R6KT-miniTn*7-*Km. Contains *psaA with* its native upstream (544 bp) and downstream regions (126 bp). Cloned into XhoI/ApaI. | This study |
| pSR47S-E-TEM | Contains the YopE-TEM fusion (N-terminal 100 amino acids of YopE fused to TEM1 β-lactamase) for its insertion into the *yopE* locus by recombination. | [41] |

**Table S4.**
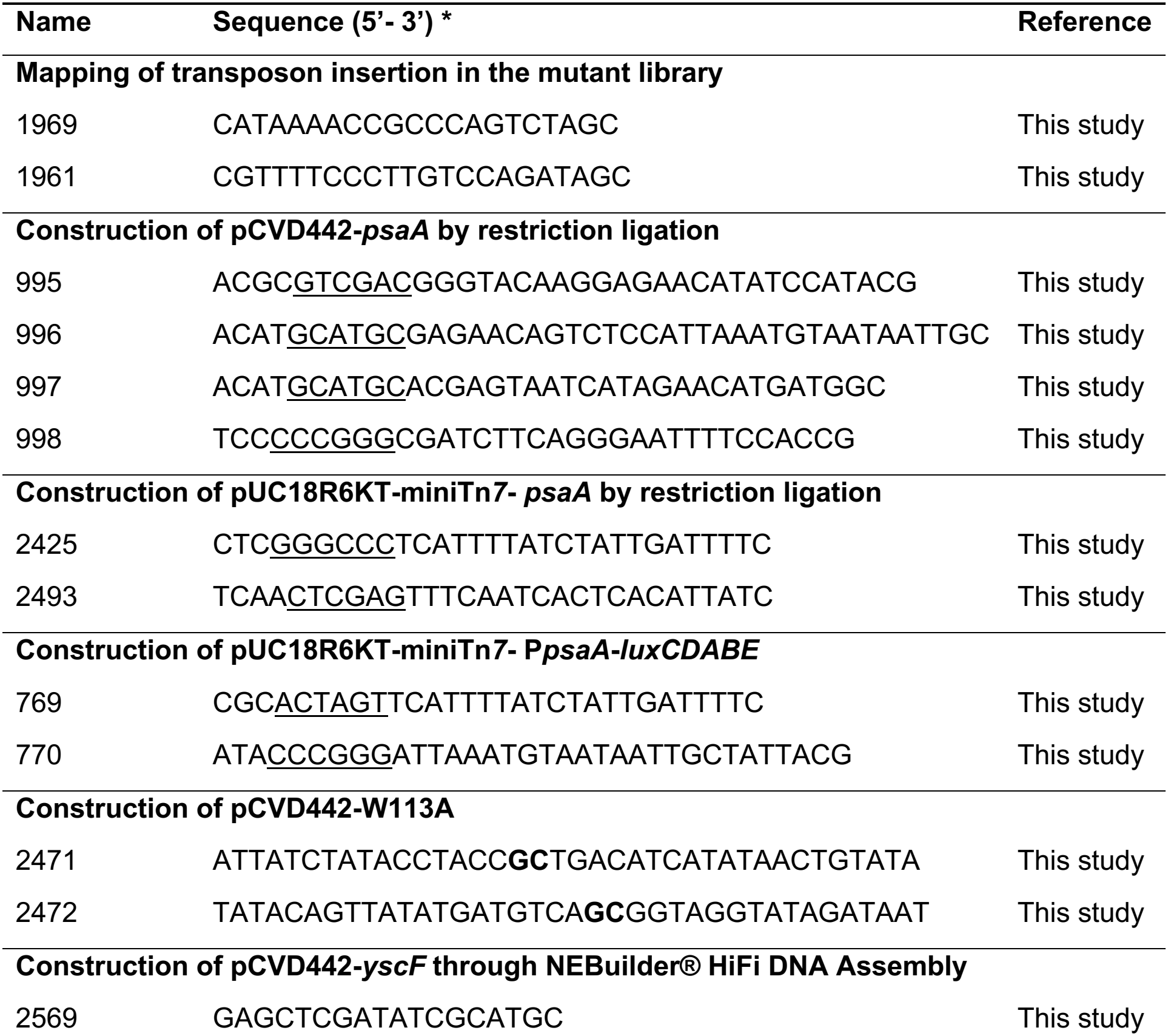
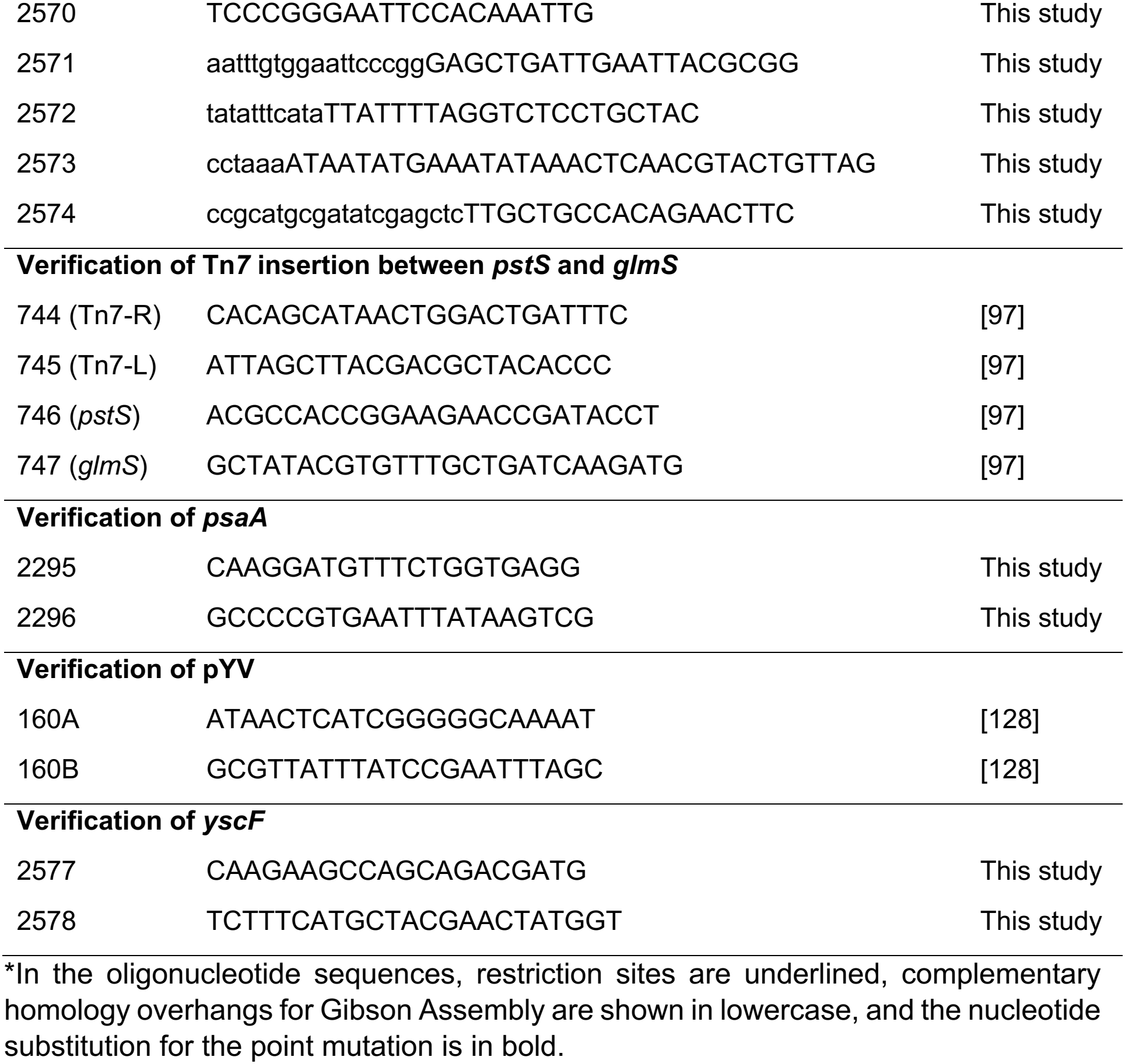
List of oligonucleotides used in this study. Synthesized by Eurofins Scientific.

**Table S5.** List of antibodies, reagents, and dyes used in this study.

| **Reagent** | **Source** | **Identifier** | **Dilution/Concentration\*** |
|---|---|---|---|
| **Primary antibodies** |  |  |  |
| Mouse α-LAMP-1 (human) | Developmental Studies Hybridoma Bank | H4A3 | IF: 1/500<br>STED: 1/200 |
| Rat α-LAMP-1 (mouse) | ThermoFisher Scientific | 1D4B, catalog #14-1071-82 | IF: 1/500 |
| Guinea pig α-*Y. pseudotuberculosis* (obtained by injection of heat-inactivated *Y. pseudotuberculosis*) | Covalab | Generated for this study | STED: 1/500 |
| Rabbit α-PsaA<br>(obtained by peptide injection) | Covalab | Generated for this study | WB: 1/700 |
| Rabbit α-Psa<br>(obtained by injection of protein precipitation) | Covalab | Generated for this study | IF and STED: 1/500<br>Immunogold: 1/100 |
| Rabbit α-Myf<br>(obtained by injection of protein precipitation) | Covalab | Generated for this study | IF: 1/500 |
| Rabbit α-CD59 | Sigma-Aldrich | HPA026494 | IF: 1/500 |
| Mouse α-GAPDH | Abcam | ab125247 | WB: 1/1000 |
| **Secondary** |  |  |  |
| Goat α-mouse IgG (H+L) Highly Cross-Adsorbed, Alexa Fluor<sup>TM</sup> Plus 488 | ThermoFisher Scientific | A32723 | IF: 1/100 |
| Goat α-rat IgG (H+L) Alexa Fluor<sup>TM</sup> 488 | ThermoFisher Scientific | A11006 | IF: 1/100 |
| Goat α-rabbit IgG (H+L) Cross-Adsorbed, Alexa Fluor<sup>TM</sup> 647 | ThermoFisher Scientific | A-21244 | IF: 1/100 |
| Goat α-guinea pig IgG, Abberior Star Red | Abberior | STRED-1006 | STED: 1/200 |
| Goat α-mouse IgG, Abberior Star Red | Abberior | STRED-1001 | STED: 1/200 |
| Goat α-rabbit IgG, Abberior Star Orange | Abberior | STORANGE-1002 | STED: 1/200 |
| Goat α-mouse IgG (H+L)-HRP conjugate | BioRad | #1721011 | WB: 1/2000 |
| Goat α-rabbit IgG F(ab')2-HRP conjugate | ThermoFisher Scientific | #31461 | WB: 1/2000 |
| Gold-conjugated goat α-rabbit (6 nm) | Aurion | # 806.011 | Immunogold: 1/50 |
| **Other dyes and reagents** |  |  |  |
| Hoechst 33342 | ThermoFisher Scientific | 62249 | IF: 1/1000 |
| Phalloidin iFluor<sup>TM</sup> 647 | StemCell Technologies | 100-0854 | IF: 1/1000 |

\*Concentrations are specified for confocal microscopy (IF), STED, immunogold, or western blot (WB).

## SUPPLEMENTAL DATA

**Data S1.** Differential gene expression in U2OS cells infected with *Y. pseudotuberculosis* WT or Δ*psaA*. Related to Figure 5. Contrast: WT vs Δ*psaA*, 24 h post-infection. Negative log2FC indicates enrichment in WT-infected cells.

| **EnsemblID** | **Gene** | **Name** | **log2FC** | **logCPM** | **FDR** | **log10FDR** |
|---|---|---|---|---|---|---|
| ENSG00000227507 | LTB | Lymphotoxin beta | -2.99452 | 0.605328 | 4.824E-06 | 5.31662 |
| ENSG00000169429 | CXCL8 | C-X-C motif chemokine ligand 8 | -2.60648 | 4.51991 | 4.824E-06 | 5.31662 |
| ENSG00000056558 | TRAF1 | TNF receptor associated factor 1 | -2.35858 | 2.58292 | 2.09E-09 | 8.67976 |
| ENSG00000163121 | NEURL3 | Neuralized E3 ubiquitin protein ligase 3 | -2.24028 | 0.565979 | 0.0001939 | 3.71232 |
| ENSG00000266835 | GAPLINC | Gastric adenocarcinoma associated, positive CD44 regulator, long intergenic non-coding RNA | -2.06759 | 0.386041 | 0.0016937 | 2.77116 |
| ENSG00000023445 | BIRC3 | Baculoviral IAP repeat containing 3 | -1.96937 | 4.52678 | 4.73E-11 | 10.3252 |
| ENSG00000126860 | EVI2A | Ecotropic viral integration site 2A | -1.8672 | 0.81651 | 0.0001316 | 3.88063 |
| ENSG00000118503 | TNFAIP3 | TNF alpha induced protein 3 | -1.73177 | 2.95396 | 2.39E-07 | 6.62126 |
| ENSG00000115009 | CCL20 | C-C motif chemokine ligand 20 | -1.57805 | 2.6261 | 2.92E-07 | 6.53499 |
| ENSG00000162892 | IL24 | Interleukin 24 | -1.53744 | 3.07241 | 4.16E-08 | 7.38125 |
| ENSG00000163734 | CXCL3 | C-X-C motif chemokine ligand 3 | -1.53251 | 0.90184 | 0.0006296 | 3.20096 |
| ENSG00000214866 | DCDC2C | Doublecortin domain containing 2C | -1.51104 | 3.11265 | 0.000127 | 3.89618 |
| ENSG00000126550 | HTN1 | Histatin 1 | -1.50521 | 0.473193 | 0.0007987 | 3.09763 |
| ENSG00000304746 | ENSG00000304746 | Uncharacterized LOC124903221 | -1.4779 | 0.494211 | 0.0085555 | 2.06775 |
| ENSG00000236861 | BET1-AS1 | BET1 antisense RNA 1 | -1.45424 | 2.68698 | 2.733E-06 | 5.56339 |
| ENSG00000253522 | MIR3142HG | MIR3142 host gene | -1.43616 | 0.680414 | 0.0008267 | 3.08263 |
| ENSG00000012124 | CD22 | CD22 molecule | -1.38935 | 1.17027 | 0.0057772 | 2.23828 |
| ENSG00000149968 | MMP3 | Matrix metallopeptidase 3 | -1.26504 | 5.71089 | 0.0445369 | 1.35128 |
| ENSG00000108691 | CCL2 | C-C motif chemokine ligand 2 | -1.2542 | 6.23347 | 0.0020795 | 2.68205 |
| ENSG00000100739 | BDKRB1 | Bradykinin receptor B1 | -1.24744 | 0.0791789 | 0.0197963 | 1.70342 |
| ENSG00000258791 | LINC00520 | Long intergenic non-protein coding RNA 520 | -1.21341 | 3.45785 | 0.0025654 | 2.59084 |
| ENSG00000140678 | ITGAX | Integrin subunit alpha X | -1.12144 | 0.694021 | 0.0242914 | 1.61455 |
| ENSG00000163661 | PTX3 | Pentraxin 3 | -1.11672 | 3.59375 | 7.67E-07 | 6.11541 |
| ENSG00000180777 | ANKRD30B | Ankyrin repeat domain 30B | -1.11464 | 0.588533 | 0.0260698 | 1.58386 |
| ENSG00000154133 | ROBO4 | Roundabout guidance receptor 4 | -1.08915 | 1.06546 | 0.0244166 | 1.61231 |
| ENSG00000144366 | GULP1 | GULP PTB domain containing engulfment adaptor 1 | -1.0391 | 3.69496 | 0.0261272 | 1.58291 |
| ENSG00000146232 | NFKBIE | NFKB inhibitor epsilon | -1.03062 | 4.24947 | 7.08E-08 | 7.15002 |
| ENSG00000140379 | BCL2A1 | BCL2 related protein A1 | -1.01226 | 2.87734 | 0.0002682 | 3.57151 |
| ENSG00000164171 | ITGA2 | Integrin subunit alpha 2 | -1.01161 | 4.79316 | 1.47E-08 | 7.83259 |
| ENSG00000123689 | G0S2 | G0/G1 switch 2 | -1.00774 | 3.66943 | 6.232E-06 | 5.2054 |
| ENSG00000185215 | TNFAIP2 | TNF alpha induced protein 2 | -1.00245 | 3.11156 | 7.67E-07 | 6.11541 |
| ENSG00000140465 | CYP1A1 | Cytochrome P450 family 1 subfamily A member 1 | -0.98255 | 1.18021 | 0.0047738 | 2.32113 |
| ENSG00000104951 | IL4I1 | Interleukin 4 induced 1 | -0.973632 | 0.973182 | 0.0197963 | 1.70342 |
| ENSG00000143507 | DUSP10 | Dual specificity phosphatase 10 | -0.969348 | 3.96756 | 6.274E-05 | 4.20249 |
| ENSG00000264301 | LINC01444 | Long intergenic non-protein coding RNA 1444 | -0.967317 | 3.74236 | 0.0384524 | 1.41508 |
| ENSG00000163297 | ANTXR2 | ANTXR cell adhesion molecule 2 | -0.959524 | 3.35199 | 5.592E-05 | 4.25243 |
| ENSG00000100985 | MMP9 | Matrix metallopeptidase 9 | -0.927551 | 5.83563 | 0.0157279 | 1.80333 |
| ENSG00000133048 | CHI3L1 | Chitinase 3 like 1 | -0.924393 | 1.47879 | 0.0098096 | 2.00835 |
| ENSG00000286975 | ENSG00000286975 | Uncharacterized | -0.899511 | 1.97855 | 0.0029943 | 2.5237 |
| ENSG00000104856 | RELB | RELB proto-oncogene, NF-kb subunit | -0.894728 | 4.31346 | 7.12E-07 | 6.14732 |
| ENSG00000132334 | PTPRE | Protein tyrosine phosphatase receptor type E | -0.887211 | 2.86857 | 0.0001292 | 3.88868 |
| ENSG00000202198 | 7SK | 7sk rna | -0.876323 | 1.82726 | 0.0013123 | 2.88197 |
| ENSG00000283293 | RN7SK | RNA component of 7SK nuclear ribonucleoprotein | -0.876323 | 1.82726 | 0.0013123 | 2.88197 |
| ENSG00000130513 | GDF15 | Growth differentiation factor 15 | -0.866966 | 3.77857 | 0.0066218 | 2.17903 |
| ENSG00000243742 | RPLP0P2 | Ribosomal protein lateral stalk subunit P0 pseudogene 2 | -0.866016 | 1.86166 | 0.0034315 | 2.46452 |
| ENSG00000293352 | RPLP0P2 | Ribosomal protein lateral stalk subunit P0 pseudogene 2 | -0.863047 | 2.93843 | 0.0005402 | 3.26743 |
| ENSG00000179046 | TRIML2 | Tripartite motif family like 2 | -0.857009 | 3.37084 | 9.962E-05 | 4.00165 |
| ENSG00000172548 | NIPAL4 | NIPA like domain containing 4 | -0.848534 | 2.25942 | 0.0016606 | 2.77973 |
| ENSG00000276900 | ENSG00000276900 | AMN1 antisense RNA 1 | -0.841083 | 3.67891 | 0.0001292 | 3.88868 |
| ENSG00000157680 | DGKI | Diacylglycerol kinase iota | -0.811096 | 2.35762 | 0.0043133 | 2.36519 |
| ENSG00000028277 | POU2F2 | POU class 2 homeobox 2 | -0.81023 | 3.58151 | 4.767E-05 | 4.32171 |
| ENSG00000258623 | ENSG00000258623 | RAD51B antisense RNA 1 | -0.8054 | 1.96722 | 0.0072114 | 2.14198 |
| ENSG00000112149 | CD83 | CD83 molecule | -0.799781 | 3.60924 | 1.478E-05 | 4.83023 |
| ENSG00000196208 | GREB1 | Growth regulating estrogen receptor binding 1 | -0.79606 | 2.29291 | 0.0216492 | 1.66456 |
| ENSG00000100906 | NFKBIA | NFKB inhibitor alpha | -0.775723 | 6.63005 | 2.09E-09 | 8.67976 |
| ENSG00000290999 | ENSG00000290999 | Uncharacterized | -0.760598 | 0.824034 | 0.0438254 | 1.35827 |
| ENSG00000164932 | CTHRC1 | Collagen triple helix repeat containing 1 | -0.75507 | 2.13449 | 0.0028171 | 2.5502 |
| ENSG00000163347 | CLDN1 | Claudin 1 | -0.749523 | 3.17762 | 0.0002682 | 3.57151 |
| ENSG00000275302 | CCL4 | C-C motif chemokine ligand 4 | -0.749421 | 1.69899 | 0.0412623 | 1.38445 |
| ENSG00000171860 | C3AR1 | Complement C3a receptor 1 | -0.748805 | 1.9818 | 0.0306481 | 1.5136 |
| ENSG00000277632 | CCL3 | C-C motif chemokine ligand 3 | -0.747771 | 2.06752 | 0.0072114 | 2.14198 |
| ENSG00000256128 | LINC00944 | Uncharacterized LOC100996671 | -0.720787 | 3.51153 | 0.0001292 | 3.88868 |
| ENSG00000305207 | ENSG00000305207 | Uncharacterized | -0.7125 | 1.90149 | 0.0172052 | 1.76434 |
| ENSG00000174837 | ADGRE1 | Adhesion G protein-coupled receptor E1 | -0.708712 | 2.04408 | 0.0155258 | 1.80895 |
| ENSG00000100100 | PIK3IP1 | Phosphoinositide-3-kinase interacting protein 1 | -0.707939 | 1.68041 | 0.0254438 | 1.59442 |
| ENSG00000049249 | TNFRSF9 | TNF receptor superfamily member 9 | -0.700897 | 4.3013 | 2.042E-05 | 4.68994 |
| ENSG00000136158 | SPRY2 | Sprouty RTK signaling antagonist 2 | -0.693906 | 1.62435 | 0.0366206 | 1.43627 |
| ENSG00000163874 | ZC3H12A | Zinc finger CCCH-type containing 12A | -0.69349 | 3.07396 | 0.001884 | 2.72491 |
| ENSG00000100292 | HMOX1 | Heme oxygenase 1 | -0.685462 | 6.34441 | 1.91E-05 | 4.719 |
| ENSG00000189223 | PAX8-AS1 | PAX8 antisense RNA 1 | -0.683065 | 2.73959 | 0.0079855 | 2.0977 |
| ENSG00000145911 | N4BP3 | NEDD4 binding protein 3 | -0.670442 | 2.11046 | 0.0239158 | 1.62132 |
| ENSG00000213658 | LAT | Linker for activation of T cells | -0.669324 | 2.7096 | 0.0025446 | 2.59439 |
| ENSG00000130762 | ARHGEF16 | Rho guanine nucleotide exchange factor 16 | -0.663562 | 2.17371 | 0.0119649 | 1.92209 |
| ENSG00000136167 | LCP1 | Lymphocyte cytosolic protein 1 | -0.638573 | 3.09076 | 0.0058402 | 2.23357 |
| ENSG00000125845 | BMP2 | Bone morphogenetic protein 2 | -0.633435 | 1.88607 | 0.0484963 | 1.31429 |
| ENSG00000237181 | PRKAR1B-AS1 | PRKAR1B antisense RNA 1 | -0.632792 | 2.81658 | 0.0067024 | 2.17377 |
| ENSG00000214407 | RDUR | RIG-I dependent antiviral response regulator RNA | -0.621452 | 1.9747 | 0.0213345 | 1.67092 |
| ENSG00000122861 | PLAU | Plasminogen activator, urokinase | -0.615756 | 4.88108 | 0.0001292 | 3.88868 |
| ENSG00000162490 | DRAXIN | Dorsal inhibitory axon guidance protein | -0.613224 | 2.07218 | 0.0349326 | 1.45677 |
| ENSG00000117226 | GBP3 | Guanylate binding protein 3 | -0.607346 | 2.95029 | 0.0010017 | 2.99927 |
| ENSG00000263528 | IKBKE | Inhibitor of nuclear factor kappa B kinase subunit epsilon | -0.606334 | 2.64883 | 0.0262576 | 1.58075 |
| ENSG00000064225 | ST3GAL6 | ST3 beta-galactoside alpha-2,3-sialyltransferase 6 | -0.598238 | 3.1027 | 0.0029943 | 2.5237 |
| ENSG00000154589 | LY96 | Lymphocyte antigen 96 | -0.587452 | 3.07546 | 0.0487836 | 1.31173 |
| ENSG00000125347 | IRF1 | Interferon regulatory factor 1 | -0.585181 | 3.89985 | 0.0004106 | 3.38659 |
| ENSG00000294307 | ENSG00000294307 | Uncharacterized | 0.611992 | 2.15267 | 0.0294102 | 1.5315 |
| ENSG00000301609 | ENSG00000301609 | Uncharacterized | 0.64944 | 1.71586 | 0.0394473 | 1.40398 |
| ENSG00000224152 | BAZ2B-AS1 | BAZ2B antisense RNA 1 | 0.722707 | 2.23011 | 0.0065451 | 2.18408 |
| ENSG00000277223 | ENSG00000277223 | Uncharacterized | 0.972262 | 0.884779 | 0.0310935 | 1.50733 |
| ENSG00000305228 | ENSG00000305228 | Uncharacterized | 1.16258 | 0.613899 | 0.0246455 | 1.60826 |

## REFERENCES

1. Le Guern, A.-S., Shelomi, M., Bahlai, T., Guichard, L., Martins, C., Pizarro-Cerda, J., and Savin, C. (2026). Yersinia antarctica sp. nov., isolated from an Antarctic insect – expanding the genus into polar ecosystems. Int. J. Syst. Evol. Microbiol. 76, 007268. 10.1099/ijsem.0.007268.

2. Demeure, C.E., Dussurget, O., Mas Fiol, G., Le Guern, A.-S., Savin, C., and Pizarro-Cerdá, J. (2019). Yersinia pestis and plague: an updated view on evolution, virulence determinants, immune subversion, vaccination, and diagnostics. Genes Immun. 20, 357–370. 0.1038/s41435-019-0065-0.

3. EFSA, E.F.S.A., and ECDC, E.C. for D.P. and C. (2024). The European union one health 2023 zoonoses report. EFSA J. 22, e9106.

4. Reuter, S., Connor, T.R., Barquist, L., Walker, D., Feltwell, T., Harris, S.R., Fookes, M., Hall, M.E., Petty, N.K., Fuchs, T.M., et al. (2014). Parallel independent evolution of pathogenicity within the genus Yersinia. Proc. Natl. Acad. Sci. U. S. A. 111, 6768–6773. 10.1073/pnas.1317161111.

5. Cornelis, G.R. (2002). Yersinia type III secretion: send in the effectors. J. Cell Biol. 158, 401–408. 10.1083/jcb.200205077.

6. Chauhan, N., Wrobel, A., Skurnik, M., and Leo, J.C. (2016). Yersinia adhesins: An arsenal for infection. Proteomics - Clin. Appl. 10, 949–963. 10.1002/prca.201600012.

7. Schubert, S., Rakin, A., and Heesemann, J. (2004). The *Yersinia* high-pathogenicity island (HPI): evolutionary and functional aspects. Int. J. Med. Microbiol. 294, 83–94. 10.1016/j.ijmm.2004.06.026.

8. Viboud, G.I., and Bliska, J.B. (2005). *Yersinia* outer proteins: Role in Modulation of Host Cell Signaling Responses and Pathogenesis. Annu. Rev. Microbiol. 59, 69–89. 10.1146/annurev.micro.59.030804.121320.

9. Pujol, C., and Bliska, J.B. (2005). Turning Yersinia pathogenesis outside in: Subversion of macrophage function by intracellular yersiniae. Clin. Immunol. 114, 216–226.

10. Pujol, C., and Bliska, J.B. (2003). The Ability To Replicate in Macrophages Is Conserved between Yersinia pestis and Yersinia pseudotuberculosis. Infect. Immun. 71, 5892–5899. 10.1128/IAI.71.10.5892-5899.2003.

11. Isberg, R.R., Voorhis, D.L., and Falkow, S. (1987). Identification of invasin: A protein that allows enteric bacteria to penetrate cultured mammalian cells. Cell 50, 769–778. 10.1016/0092-8674(87)90335-7.

12. Isberg, R.R., and Leong, J.M. (1990). Multiple *β*1 chain integrins are receptors for invasin, a protein that promotes bacterial penetration into mammalian cells. Cell 60, 861–871. 10.1016/0092-8674(90)90099-Z.

13. Lemarignier, M., and Pizarro-Cerdá, J. (2020). Autophagy and Intracellular Membrane Trafficking Subversion by Pathogenic Yersinia Species. Biomolecules 10, 1637.

14. Straley, S.C., and Harmon, P.A. (1984). Yersinia pestis grows within phagolysosomes in mouse peritoneal macrophages. Infect. Immun. 45, 655–659. 10.1128/iai.45.3.655-659.1984.

15. Charnetzky, W.T., and Shuford, W.W. (1985). Survival and growth of Yersinia pestis within macrophages and an effect of the loss of the 47-megadalton plasmid on growth in macrophages. Infect. Immun. 47, 234–241. 10.1128/iai.47.1.234-241.1985.

16. Pujol, C., Klein, K.A., Romanov, G.A., Palmer, L.E., Cirota, C., Zhao, Z., and Bliska, J.B. (2009). Yersinia pestis can reside in autophagosomes and avoid xenophagy in murine macrophages by preventing vacuole acidification. Infect. Immun. 77, 2251–2261. 10.1128/IAI.00068-09.

17. Huang, J., Birmingham, C.L., Shahnazari, S., Shiu, J., Zheng, Y.T., Smith, A.C., Campellone, K.G., Heo, W.D., Gruenheid, S., Meyer, T., et al. (2011). Antibacterial autophagy occurs at PI(3)P-enriched domains of the endoplasmic reticulum and requires Rab1 GTPase. Autophagy 7, 17–26. 10.4161/auto.7.1.13840.

18. Connor, M.G., Pulsifer, A.R., Price, C.T., Kwaik, Y.A., and Lawrenz, M.B. (2015). Yersinia pestis Requires Host Rab1b for Survival in Macrophages. PLOS Pathog. 11, e1005241. 10.1371/journal.ppat.1005241.

19. Connor, M.G., Pulsifer, A.R., Chung, D., Rouchka, E.C., Ceresa, B.K., and Lawrenz, M.B. (2018). Yersinia pestis Targets the Host Endosome Recycling Pathway during the Biogenesis of the Yersinia-Containing Vacuole To Avoid Killing by Macrophages. mBio 9, e01800–17. 10.1128/mBio.01800-17.

20. Tsukano, H., Kura, F., Inoue, S., Sato, S., Izumiya, H., Yasuda, T., and Watanabe, H. (1999). Yersinia pseudotuberculosis blocks the phagosomal acidification of B10.A mouse macrophages through the inhibition of vacuolar H+-ATPase activity. Microb. Pathog. 27, 253–263. 10.1006/MPAT.1999.0303.

21. Moreau, K., Lacas-Gervais, S., Fujita, N., Sebbane, F., Yoshimori, T., Simonet, M., and Lafont, F. (2010). Autophagosomes can support Yersinia pseudotuberculosis replication in macrophagesc. Cell. Microbiol. 12, 1108–1123.

22. Sarantis, H., Balkin, D.M., De Camilli, P., Isberg, R.R., Brumell, J.H., and Grinstein, S. (2012). Yersinia Entry into Host Cells Requires Rab5-Dependent Dephosphorylation of PI(4,5)P2 and Membrane Scission. Cell Host Microbe 11, 117–128. 10.1016/j.chom.2012.01.010.

23. Ligeon, L.A., Moreau, K., Barois, N., Bongiovanni, A., Lacorre, D.A., Werkmeister, E., Proux-Gillardeaux, V., Galli, T., and Lafont, F. (2014). Role of VAMP3 and VAMP7 in the commitment of Yersinia pseudotuberculosis to LC3-associated pathways involving single- or double-membrane vacuoles. Autophagy 10, 1588– 1602.

24. Deuretzbacher, A., Czymmeck, N., Reimer, R., Trülzsch, K., Gaus, K., Hohenberg, H., Heesemann, J., Aepfelbacher, M., and Ruckdeschel, K. (2009). β 1 Integrin-dependent engulfment of Yersinia enterocolitica by macrophages Is coupled to the activation of autophagy and suppressed by type III protein secretion. J. Immunol. 183, 5847–5860. 10.4049/jimmunol.0804242.

25. Valencia Lopez, M.J., Schimmeck, H., Gropengießer, J., Middendorf, L., Quitmann, M., Schneider, C., Holstermann, B., Wacker, R., Heussler, V., Reimer, R., et al. (2019). Activation of the macroautophagy pathway by Yersinia enterocolitica promotes intracellular multiplication and egress of yersiniae from epithelial cells. Cell. Microbiol. 21, e13046.

26. Poirier, V., and Av-Gay, Y. (2015). Intracellular Growth of Bacterial Pathogens: The Role of Secreted Effector Proteins in the Control of Phagocytosed Microorganisms. Microbiol. Spectr. 3. 10.1128/microbiolspec.VMBF-0003-2014.

27. Pizarro-Cerdá, J., and Cossart, P. (2006). Bacterial Adhesion and Entry into Host Cells. Cell 124, 715–727. 10.1016/j.cell.2006.02.012.

28. Martinez, E., Siadous, F.A., and Bonazzi, M. (2018). Tiny architects: biogenesis of intracellular replicative niches by bacterial pathogens. FEMS Microbiol. Rev. 42, 425–447. 10.1093/femsre/fuy013.

29. Chain, P.S.G., Carniel, E., Larimer, F.W., Lamerdin, J., Stoutland, P.O., Regala, W.M., Georgescu, A.M., Vergez, L.M., Land, M.L., Motin, V.L., et al. (2004). Insights into the evolution of Yersinia pestis through whole-genome comparison with Yersinia pseudotuberculosis. PNAS 101, 13826–13831.

30. VanCleave, T.T., Pulsifer, A.R., Connor, M.G., Warawa, J.M., and Lawrenz, M.B. (2017). Impact of Gentamicin Concentration and Exposure Time on Intracellular Yersinia pestis. Front. Cell. Infect. Microbiol. 7, 505.

31. Marra, A., and Isberg, R.R. (1997). Invasin-dependent and invasin-independent pathways for translocation of Yersinia pseudotuberculosis across the Peyer’s patch intestinal epithelium. Infect. Immun. 65, 3412–3421. 10.1128/iai.65.8.3412-3421.1997.

32. Fahlgren, A., Avican, K., Westermark, L., Nordfelth, R., and Fällman, M. (2014). Colonization of Cecum Is Important for Development of Persistent Infection by Yersinia pseudotuberculosis. Infect. Immun. 82, 3471–3482. 10.1128/IAI.01793-14.

33. Ben-Efraim, S., Aronson, M., and Bichowsky-Slomnicki, L. (1961). NEW ANTIGENIC COMPONENT OF PASTEURELLA PESTIS FORMED UNDER SPECIFIED CONDITIONS OF pH AND TEMPERATURE. J. Bacteriol. 81, 704– 714. 10.1128/jb.81.5.704-714.1961.

34. Bichowsky-Slomnicki, L., and Ben-Efraim, S. (1963). Biological activities in extracts of Pasteurella pestis and their relation to the “pH 6 antigen.” J. Bacteriol. 86, 101–111.

35. Zhang, H.Z., and Donnenberg, M.S. (1996). DsbA is required for stability of the type IV pilin of enteropathogenic escherichia coli. Mol. Microbiol. 21, 787–797. 10.1046/j.1365-2958.1996.431403.x.

36. Ha, U.-H., Wang, Y., and Jin, S. (2003). DsbA of Pseudomonas aeruginosa Is Essential for Multiple Virulence Factors. Infect. Immun. 71, 1590–1595. 10.1128/IAI.71.3.1590-1595.2003.

37. Bateman, A., Martin, M.J., Orchard, S., Magrane, M., Agivetova, R., Ahmad, S., Alpi, E., Bowler-Barnett, E.H., Britto, R., Bursteinas, B., et al. (2021). UniProt: the universal protein knowledgebase in 2021. Nucleic Acids Res. 49, D480–D489. 10.1093/nar/gkaa1100.

38. Lindler, L.E., Klempner, M.S., and Straley, S.C. (1990). Yersinia pestis pH 6 antigen: genetic, biochemical, and virulence characterization of a protein involved in the pathogenesis of bubonic plague. Infect. Immun. 58, 2569–2577.

39. Cathelyn, J.S., Crosby, S.D., Lathem, W.W., Goldman, W.E., and Miller, V.L. (2006). RovA, a global regulator of Yersinia pestis, specifically required for bubonic plague. Proc. Natl. Acad. Sci. 103, 13514–13519.

40. Weening, E.H., Cathelyn, J.S., Kaufman, G., Lawrenz, M.B., Price, P., Goldman, W.E., and Miller, V.L. (2011). The dependence of the Yersinia pestis capsule on pathogenesis is influenced by the mouse background. Infect. Immun. 79, 644–652. 10.1128/IAI.00981-10.

41. Harmon, D.E., Davis, A.J., Castillo, C., and Mecsas, J. (2010). Identification and characterization of small-molecule inhibitors of Yop translocation in Yersinia pseudotuberculosis. Antimicrob. Agents Chemother. 54, 3241–3254. 10.1128/AAC.00364-10.

42. Hayward, R.D., Cain, R.J., McGhie, E.J., Phillips, N., Garner, M.J., and Koronakis, V. (2005). Cholesterol binding by the bacterial type III translocon is essential for virulence effector delivery into mammalian cells. Mol. Microbiol. 56, 590–603. 10.1111/j.1365-2958.2005.04568.x.

43. Sezgin, E., Levental, I., Mayor, S., and Eggeling, C. (2017). The mystery of membrane organization: composition, regulation and roles of lipid rafts. Nat. Rev. Mol. Cell Biol. 18, 361–374. 10.1038/nrm.2017.16.

44. Pike, L.J. (2006). Rafts defined: a report on the Keystone Symposium on Lipid Rafts and Cell Function. J. Lipid Res. 47, 1597–1598. 10.1194/jlr.E600002-JLR200.

45. Davis, K.J., Sheahan, K.-L., Murphy, C.S., Whiteley, J.J., Aldridge, B.B., and Isberg, R.R. (2026). Host CD59 potentiates the type III secretion system in Yersinia pseudotuberculosis. Sci. Rep. 10.1038/s41598-026-65480-x.

46. Simonet, M., Riot, B., Fortineau, N., and Berche, P. (1996). Invasin production by Yersinia pestis is abolished by insertion of an IS200-like element within the inv gene. Infect. Immun. 64, 375–379. 10.1128/iai.64.1.375-379.1996.

47. Isberg, R.R., and Falkow, S. (1985). A single genetic locus encoded by Yersinia pseudotuberculosis permits invasion of cultured animal cells by Escherichia coli K-12. Nature 317, 262–264. 10.1038/317262a0.

48. Miller, V.L., Finlay, B.B., and Falkow, S. (1988). Factors essential for the penetration of mammalian cells by Yersinia. Curr. Top. Microbiol. Immunol. 138, 15–39.

49. Cavanaugh, D.C., and Randall, R. (1959). The role of multiplication of Pasteurella pestis in mononuclear phagocytes in the pathogenesis of flea-borne plague. J. Immunol. 83, 348–363.

50. Grabenstein, J.P., Marceau, M., Pujol, C., Simonet, M., and Bliska, J.B. (2004). The response regulator PhoP of Yersinia pseudotuberculosis is important for replication in macrophages and for virulence. Infect. Immun. 72, 4973–4984. 10.1128/IAI.72.9.4973-4984.2004.

51. Pujol, C., Grabenstein, J.P., Perry, R.D., and Bliska, J.B. (2005). Replication of Yersinia pestis in interferon γ-activated macrophages requires ripA, a gene encoded in the pigmentation locus. Proc. Natl. Acad. Sci. 102, 12909–12914. 10.1073/pnas.0502849102.

52. Aronson, M., and Bichowsky-Slomnicki, L. (1960). Temperature and pH-dependent changes of electrophoretic mobility of Pasteurella pestis. J. Bacteriol. 79, 734–740. 10.1128/jb.79.5.734-740.1960.

53. Ben-Efraim, S., and Bichowsky-Slomnichi, L. (1964). THE pH 6 ANTIGEN IN STRAINS OF PASTEURELLA PSEUDOTUBERCULOSIS AND ITS RELATION TO BIOLOGICAL ACTIVITIES. J. Bacteriol. 87, 236–237. 10.1128/jb.87.1.236-237.1964.

54. Huang, X.Z., and Lindler, L.E. (2004). The pH 6 antigen is an antiphagocytic factor produced by Yersinia pestis independent of Yersinia outer proteins and capsule antigen. Infect. Immun. 72, 7212–7219.

55. Galván, E.M., Chen, H., and Schifferli, D.M. (2007). The Psa fimbriae of Yersinia pestis interact with phosphatidylcholine on alveolar epithelial cells and pulmonary surfactant. Infect. Immun. 75, 1272–1279. 10.1128/IAI.01153-06.

56. Lindler, L.E., and Tall, B.D. (1993). Yersinia pestis pH 6 antigen forms fimbriae and is induced by intracellular association with macrophages. Mol. Microbiol. 8, 311– 324.

57. Torres-Escobar, A., Juárez-Rodríguez, M.D., and Curtiss, R. (2010). Biogenesis of Yersinia pestis PsaA in recombinant attenuated Salmonella Typhimurium vaccine (RASV) strain. FEMS Microbiol. Lett. 302, 106–113. 10.1111/j.1574-6968.2009.01827.x.

58. Li, P., Wang, X., Smith, C., Shi, Y., Wade, J.T., and Sun, W. (2021). Dissecting psa locus regulation in yersinia pestis. J. Bacteriol. 203, e00237–21. 10.1128/JB.00237-21/FORMAT/EPUB.

59. Yang, Y., and Isberg, R.R. (1997). Transcriptional regulation of the Yersinia pseudotuberculosis pH 6 antigen adhesin by two envelope-associated components. Mol. Microbiol. 24, 499–510.

60. Bao, R., Nair, M.K.M., Tang, W.K., Esser, L., Sadhukhan, A., Holland, R.L., Xia, D., and Schifferli, D.M. (2013). Structural basis for the specific recognition of dual receptors by the homopolymeric pH 6 antigen (Psa) fimbriae of Yersinia pestis. Proc. Natl. Acad. Sci. U. S. A. 110, 1065–1070. 10.1073/pnas.1212431110.

61. Pakharukova, N., Roy, S., Tuittila, M., Rahman, M.M., Paavilainen, S., Ingars, A.K., Skaldin, M., Lamminmäki, U., Härd, T., Teneberg, S., et al. (2016). Structural basis for Myf and Psa fimbriae-mediated tropism of pathogenic strains of Yersinia for host tissues. Mol. Microbiol. 102, 593–610.

62. Yang, Y., Merriam, J.J., Mueller, J.P., and Isberg, R.R. (1996). The psa Locus Is Responsible for Thermoinducible Binding of Yersinia pseudotuberculosis to Cultured Cells. Infect. Immun. 64, 2483–2489.

63. Iriarte, M., Vanooteghem, J.C., Delor, I., Díaz, R., Knutton, S., and Cornelis, G.R. (1993). The Myf fibrillae of Yersinia enterocolitica. Mol. Microbiol. 9, 507–520. 10.1111/j.1365-2958.1993.tb01712.x.

64. Iriarte, M., and Cornelis, G.R. (1995). MyfF, an element of the network regulating the synthesis of fibrillae in Yersinia enterocolitica. J. Bacteriol. 177, 738–744. 10.1128/jb.177.3.738-744.1995.

65. Díaz, R., Urra, E., Toyos, J., and Moriyon, I. (1985). Characterization of a Yersinia enterocolitica antigen common to enterocolitis-associated serotypes. J. Clin. Microbiol. 22, 1035–1039. 10.1128/jcm.22.6.1035-1039.1985.

66. Nuccio, S.-P., and Bäumler, A.J. (2007). Evolution of the Chaperone/Usher Assembly Pathway: Fimbrial Classification Goes Greek. Microbiol. Mol. Biol. Rev. 71, 551–575.

67. Klemm, P., and Christiansen, G. (1990). The fimD gene required for cell surface localization of Escherichia coli type 1 fimbriae. Mol. Gen. Genet. MGG 220, 334–338. 10.1007/BF00260505.

68. Nishiyama, M., Horst, R., Eidam, O., Herrmann, T., Ignatov, O., Vetsch, M., Bettendorff, P., Jelesarov, I., Grütter, M.G., Wüthrich, K., et al. (2005). Structural basis of chaperone–subunit complex recognition by the type 1 pilus assembly platform FimD. EMBO J. 24, 2075–2086. 10.1038/sj.emboj.7600693.

69. Sun, T.T., Liang, F.X., and Wu, X.R. (1999). Uroplakins as markers of urothelial differentiation. Adv. Exp. Med. Biol. 462, 7–18; discussion 103-114. 10.1007/978-1-4615-4737-2_1.

70. Connell, I., Agace, W., Klemm, P., Schembri, M., Mărild, S., and Svanborg, C. (1996). Type 1 fimbrial expression enhances Escherichia coli virulence for the urinary tract. Proc. Natl. Acad. Sci. 93, 9827–9832. 10.1073/pnas.93.18.9827.

71. Mulvey, M.A., Lopez-Boado, Y.S., Wilson, C.L., Roth, R., Parks, W.C., Heuser, J., and Hultgren, S.J. (1998). Induction and Evasion of Host Defenses by Type 1-Piliated Uropathogenic Escherichia coli. Science 282, 1494–1497. 10.1126/science.282.5393.1494.

72. Martinez, J.J., Mulvey, M.A., Schilling, J.D., Pinkner, J.S., and Hultgren, S.J. (2000). Type 1 pilus-mediated bacterial invasion of bladder epithelial cells. EMBO J. 19, 2803–2812. 10.1093/emboj/19.12.2803.

73. Anderson, G.G., Palermo, J.J., Schilling, J.D., Roth, R., Heuser, J., and Hultgren, S.J. (2003). Intracellular bacterial biofilm-like pods in urinary tract infections. Science 301, 105–107. 10.1126/science.1084550.

74. Berry, R.E., Klumpp, D.J., and Schaeffer, A.J. (2009). Urothelial Cultures Support Intracellular Bacterial Community Formation by Uropathogenic Escherichia coli. Infect. Immun. 77, 2762–2772. 10.1128/IAI.00323-09.

75. Wright, K.J., Seed, P.C., and Hultgren, S.J. (2007). Development of intracellular bacterial communities of uropathogenic *Escherichia coli* depends on type 1 pili. Cell. Microbiol. 9, 2230–2241.

76. Du, Y., Rosqvist, R., and Forsberg, Å. (2002). Role of Fraction 1 Antigen of Yersinia pestis in Inhibition of Phagocytosis. Infect. Immun. 70, 1453–1460. 10.1128/IAI.70.3.1453-1460.2002.

77. Sebbane, F., Jarrett, C., Gardner, D., Long, D., and Hinnebusch, B.J. (2009). The Yersinia pestis caf1M1A1 Fimbrial Capsule Operon Promotes Transmission by Flea Bite in a Mouse Model of Bubonic Plague. Infect. Immun. 77, 1222–1229. 10.1128/IAI.00950-08.

78. Hatkoff, M., Runco, L.M., Pujol, C., Jayatilaka, I., Furie, M.B., Bliska, J.B., and Thanassi, D.G. (2012). Roles of Chaperone/Usher Pathways of Yersinia pestis in a Murine Model of Plague and Adhesion to Host Cells. Infect. Immun. 80, 3490– 3500. 10.1128/IAI.00434-12.

79. Cornelis, G.R. (2006). The type III secretion injectisome. Nat. Rev. Microbiol. 4, 811–825. 10.1038/nrmicro1526.

80. Galán, J.E., and Wolf-Watz, H. (2006). Protein delivery into eukaryotic cells by type III secretion machines. Nature 444, 567–573. 10.1038/nature05272.

81. Hoe, N.P., and Goguen, J.D. (1993). Temperature sensing in Yersinia pestis: translation of the LcrF activator protein is thermally regulated. J. Bacteriol. 175, 7901–7909. 10.1128/jb.175.24.7901-7909.1993.

82. Schwiesow, L., Lam, H., Dersch, P., and Auerbuch, V. (2016). Yersinia type III secretion system master regulator LcrF. J. Bacteriol. 198, 604–614. 10.1128/JB.00686-15.

83. Rosqvist, R., Magnusson, K.E., and Wolf-Watz, H. (1994). Target cell contact triggers expression and polarized transfer of Yersinia YopE cytotoxin into mammalian cells. EMBO J. 13, 964–972. 10.1002/j.1460-2075.1994.tb06341.x.

84. Diepold, A., Kudryashev, M., Delalez, N.J., Berry, R.M., and Armitage, J.P. (2015). Composition, Formation, and Regulation of the Cytosolic C-ring, a Dynamic Component of the Type III Secretion Injectisome. PLOS Biol. 13, e1002039. 10.1371/journal.pbio.1002039.

85. Sheahan, K.-L., and Isberg, R.R. (2015). Identification of Mammalian Proteins That Collaborate with Type III Secretion System Function: Involvement of a Chemokine Receptor in Supporting Translocon Activity. mBio 6, e02023–14. 10.1128/mBio.02023-14.

86. Savin, C., Martin, L., Bouchier, C., Filali, S., Chenau, J., Zhou, Z., Becher, F., Fukushima, H., Thomson, N.R., Scholz, H.C., et al. (2014). The *Yersinia pseudotuberculosis* complex: Characterization and delineation of a new species, *Yersinia wautersii*. Int. J. Med. Microbiol. 304, 452–463. 10.1016/j.ijmm.2014.02.002.

87. Sprague, L.D., Scholz, H.C., Amann, S., Busse, H.-J., and Neubauer, H. (2008). Yersinia similis sp. nov. Int. J. Syst. Evol. Microbiol. 58, 952–958.

88. Pauling, C.D., Beerntsen, B.T., Song, Q., and Anderson, D.M. (2024). Transovarial transmission of Yersinia pestis in its flea vector Xenopsylla cheopis. Nat. Commun. 15, 7266. 10.1038/s41467-024-51668-0.

89. Makoveichuk, E., Cherepanov, P., Lundberg, S., Forsberg, A., and Olivecrona, G. (2003). pH6 antigen of Yersinia pestis interacts with plasma lipoproteins and cell membranes. J. Lipid Res. 44, 320–330. 10.1194/jlr.M200182-JLR200.

90. Armbruster, C.E., Forsyth-DeOrnellas, V., Johnson, A.O., Smith, S.N., Zhao, L., Wu, W., and Mobley, H.L.T. (2017). Genome-wide transposon mutagenesis of Proteus mirabilis: essential genes, fitness factors for catheter-associated urinary tract infection, and the impact of polymicrobial infection on fitness requirements. PLoS Pathog. 13, e1006434. 10.1371/journal.ppat.1006434.

91. Karlyshev, A.V., Pallen, M.J., and Wren, B.W. (2000). Single-primer PCR procedure for rapid identification of transposon insertion sites. BioTechniques 28, 1078–1082. 10.2144/00286BM05.

92. Shimoyama, Y. (2025). pyCirclize: Circular visualization in Python.

93. Cock, P.J.A., Antao, T., Chang, J.T., Chapman, B.A., Cox, C.J., Dalke, A., Friedberg, I., Hamelryck, T., Kauff, F., Wilczynski, B., et al. (2009). Biopython: freely available Python tools for computational molecular biology and bioinformatics. Bioinformatics 25, 1422. 10.1093/bioinformatics/btp163.

94. Donnenberg, M.S., and Kaper, J.B. (1991). Construction of an eae deletion mutant of enteropathogenic Escherichia coli by using a positive-selection suicide vector. Infect. Immun. 59, 4310–4317. 10.1128/iai.59.12.4310-4317.1991.

95. Choi, K.H., Gaynor, J.B., White, K.G., Lopez, C., Bosio, C.M., Karkhoff-Schweizer, R.A.R., and Schweizer, H.P. (2005). A Tn7-based broad-range bacterial cloning and expression system. Nat. Methods 2, 443–448.

96. Su, S., Bangar, H., Saldanha, R., Pemberton, A., Aronow, B., Dean, G.E., Lamkin, T.J., and Hassett, D.J. (2014). Construction and characterization of stable, constitutively expressed, chromosomal green and red fluorescent transcriptional fusions in the select agents, Bacillus anthracis, Yersinia pestis, Burkholderia mallei, and Burkholderia pseudomallei. MicrobiologyOpen 3, 610–629.

97. Derbise, A., Dussurget, O., Carniel, E., and Pizarro-Cerdá, J. (2019). Real-Time Monitoring of Yersinia pestis Promoter Activity by Bioluminescence Imaging. Methods Mol. Biol. Clifton NJ 2010, 85–97. 10.1007/978-1-4939-9541-7_7.

98. Bhaduri, S., and Smith, J.L. (2011). Virulence Plasmid (pYV)-Associated Expression of Phenotypic Virulent Determinants in Pathogenic Yersinia Species: A Convenient Method for Monitoring the Presence of pYV under Culture Conditions and Its Application for Isolation/Detection of Yersinia pestis in Food. J. Pathog. 2011, 727313. 10.4061/2011/727313.

99. Schindelin, J., Arganda-Carreras, I., Frise, E., Kaynig, V., Longair, M., Pietzsch, T., Preibisch, S., Rueden, C., Saalfeld, S., Schmid, B., et al. (2012). Fiji: an open-source platform for biological-image analysis. Nat. Methods 9, 676–682. 10.1038/nmeth.2019.

100. Deerinck, T.J., Bushong, E., Thor, A., and Ellisman, M. (2010). NCMIR methods for 3D EM: A new protocol for preparation of biological specimens for serial block face scanning electron microscopy. Nat Cent. Microsc Imag Res, 6–8.

101. Walton, J. (1979). Lead aspartate, an en bloc contrast stain particularly useful for ultrastructural enzymology. J. Histochem. Cytochem. Off. J. Histochem. Soc. 27, 1337–1342. 10.1177/27.10.512319.

102. Hagen, W.J.H., Wan, W., and Briggs, J.A.G. (2017). Implementation of a cryo-electron tomography tilt-scheme optimized for high resolution subtomogram averaging. J. Struct. Biol. 197, 191–198. 10.1016/j.jsb.2016.06.007.

103. Peck, A., Yu, Y., Paraan, M., Kimanius, D., Ermel, U.H., Hutchings, J., Schwartz, J., Serwas, D., Siems, H., Hill, N.S., et al. (2026). AreTomoLive: automated reconstruction of comprehensively corrected and denoised cryo-electron tomograms in real time and at high throughput. Nat. Methods 23, 1121– 1125. 10.1038/s41592-026-03093-y.

104. Liu, Y.-T., Fan, H., Jih, J., Tran, L., Zhang, X., and Zhou, Z.H. (2026). IsoNet2 Determines Cellular Structures at Submolecular Resolution Without Averaging. Microsc. Microanal. 32, ozag053.442. 10.1093/mam/ozag053.442.

105. Lamm, L., Zufferey, S., Zhang, H., Righetto, R.D., Waltz, F., Wietrzynski, W., Yamauchi, K.A., Burt, A., Liu, Y., Martinez-Sanchez, A., et al. (2026). MemBrain v2: an end-to-end tool for the analysis of membranes in cryo-electron tomography. Nat. Methods, 1–10. 10.1038/s41592-026-03178-8.

106. Meng, E.C., Goddard, T.D., Pettersen, E.F., Couch, G.S., Pearson, Z.J., Morris, J.H., and Ferrin, T.E. (2023). UCSF ChimeraX: Tools for structure building and analysis. Protein Sci. Publ. Protein Soc. 32, e4792. 10.1002/pro.4792.

107. Saunders, N., Monel, B., Cayet, N., Archetti, L., Moreno, H., Jeanne, A., Marguier, A., Buchrieser, J., Wai, T., Schwartz, O., et al. (2024). Dynamic label-free analysis of SARS-CoV-2 infection reveals virus-induced subcellular remodeling. Nat. Commun. 15, 4996. 10.1038/s41467-024-49260-7.

108. Ronneberger, O., Fischer, P., and Brox, T. (2015). U-Net: Convolutional Networks for Biomedical Image Segmentation. In Medical Image Computing and Computer-Assisted Intervention – MICCAI 2015, N. Navab, J. Hornegger, W. M. Wells, and A. F. Frangi, eds. (Cham: Springer International Publishing), pp. 234–241. 10.1007/978-3-319-24574-4_28.

109. Stringer, C., Wang, T., Michaelos, M., and Pachitariu, M. (2021). Cellpose: a generalist algorithm for cellular segmentation. Nat. Methods 18, 100–106. 10.1038/s41592-020-01018-x.

110. Pachitariu, M., Rariden, M., and Stringer, C. (2025). Cellpose-SAM: superhuman generalization for cellular segmentation. 2025.04.28.651001. 10.1101/2025.04.28.651001.

111. Ershov, D., Phan, M.-S., Pylvänäinen, J.W., Rigaud, S.U., Le Blanc, L., Charles-Orszag, A., Conway, J.R.W., Laine, R.F., Roy, N.H., Bonazzi, D., et al. (2022). TrackMate 7: integrating state-of-the-art segmentation algorithms into tracking pipelines. Nat. Methods 19, 829–832. 10.1038/s41592-022-01507-1.

112. Tinevez, J.-Y., Perry, N., Schindelin, J., Hoopes, G.M., Reynolds, G.D., Laplantine, E., Bednarek, S.Y., Shorte, S.L., and Eliceiri, K.W. (2017). TrackMate: An open and extensible platform for single-particle tracking. Methods 115, 80–90. 10.1016/j.ymeth.2016.09.016.

113. Schmidt, U., Weigert, M., Broaddus, C., and Myers, G. (2018). Cell Detection with Star-convex Polygons. In, pp. 265–273. 10.1007/978-3-030-00934-2_30.

114. Bankhead, P., Loughrey, M.B., Fernández, J.A., Dombrowski, Y., McArt, D.G., Dunne, P.D., McQuaid, S., Gray, R.T., Murray, L.J., Coleman, H.G., et al. (2017). QuPath: Open source software for digital pathology image analysis. Sci. Rep. 7, 16878. 10.1038/s41598-017-17204-5.

115. Ravi, N., Gabeur, V., Hu, Y.-T., Hu, R., Ryali, C., Ma, T., Khedr, H., Rädle, R., Rolland, C., Gustafson, L., et al. (2024). SAM 2: Segment Anything in Images and Videos. 10.48550/arXiv.2408.00714.

116. Zhang, X.D. (2008). Novel analytic criteria and effective plate designs for quality control in genome-scale RNAi screens. J. Biomol. Screen. 13, 363–377. 10.1177/1087057108317062.

117. Rivas, L., Strydom, H., Miller, H., Winter, D., Cornelius, A., Wang, J., Graham, R., Kakkanat, A., Micalizzi, G., and Wright, J. (Jackie) (2026). Yersinia fenwicki sp. nov., isolated from human clinical cases in Aotearoa | New Zealand and Australia. Int. J. Syst. Evol. Microbiol. 76, 007034. 10.1099/ijsem.0.007034.

118. Kalyaanamoorthy, S., Minh, B.Q., Wong, T.K.F., von Haeseler, A., and Jermiin, L.S. (2017). ModelFinder: fast model selection for accurate phylogenetic estimates. Nat. Methods 14, 587–589. 10.1038/nmeth.4285.

119. Minh, B.Q., Schmidt, H.A., Chernomor, O., Schrempf, D., Woodhams, M.D., von Haeseler, A., and Lanfear, R. (2020). IQ-TREE 2: New Models and Efficient Methods for Phylogenetic Inference in the Genomic Era. Mol. Biol. Evol. 37, 1530– 1534. 10.1093/molbev/msaa015.

120. Shannon, P., Markiel, A., Ozier, O., Baliga, N.S., Wang, J.T., Ramage, D., Amin, N., Schwikowski, B., and Ideker, T. (2003). Cytoscape: A Software Environment for Integrated Models of Biomolecular Interaction Networks. Genome Res. 13, 2498–2504. 10.1101/gr.1239303.

121. Derbise, A., Echenique-Rivera, H., Garcia-Lopez, M., Beau, R., Mattei, M., Varet, H., Dersch, P., and Pizarro-Cerdá, J. (2020). Bread Feeding Is a Robust and More Physiological Enteropathogen Administration Method Compared to Oral Gavage. Infect. Immun. 88.

122. Parkhill, J., Wren, B.W., Thomson, N.R., Titball, R.W., Holden, M.T., Prentice, M.B., Sebaihia, M., James, K.D., Churcher, C., Mungall, K.L., et al. (2001). Genome sequence of Yersinia pestis, the causative agent of plague. Nature 413, 523–527. 10.1038/35097083.

123. Carter, P.B., Varga, C.F., and Keet, E.E. (1973). New strain of Yersinia enterocolitica pathogenic for rodents. Appl. Microbiol. 26, 1016–1018. 10.1128/am.26.6.1016-1018.1973.

124. Ferrières, L., Hémery, G., Nham, T., Guérout, A.M., Mazel, D., Beloin, C., and Ghigo, J.M. (2010). Silent mischief: bacteriophage Mu insertions contaminate products of Escherichia coli random mutagenesis performed using suicidal transposon delivery plasmids mobilized by broad-host-range RP4 conjugative machinery. J. Bacteriol. 192, 6418. 10.1128/JB.00621-10.

125. Metcalf, W., Jiang, W., and Wanner, B.L. (1994). Use of the rep technique for allele replacement to construct new Escherichia coli hosts for maintenance of R6Ky origin plasmids at different copy numbers. Gene 138, 1–7.

126. Simon, R., Priefer, U., and Puhler, A. (1993). A broad host range mobilization system for in vivo genetic engineering: Transposon mutagenes in Gram negative bacteria. Biotechnology 1, 784–791.

127. Stévenin, V., Coipan, C.E., Duijster, J.W., van Elsland, D.M., Voogd, L., Bigey, L., van Hoek, A.H.A.M., Wijnands, L.M., Janssen, L., Akkermans, J.J.L.L., et al. (2024). Multi-omics analyses of cancer-linked clinical salmonellae reveal bacterial-induced host metabolic shift and mTOR-dependent cell transformation. Cell Rep. 43, 114931. 10.1016/j.celrep.2024.114931.

128. Tsukano, H., Itoh, K., Suzuki, S., and Watanabe, H. (1996). Detection and Identification of Yersinia pestis by Polymerase Chain Reaction (PCR) Using Multiplex Primers. Microbiol. Immunol. 40, 773–775.

